# Ribosomal DNA arrays define genetic and epigenetic states of their copies in mice

**DOI:** 10.64898/2026.12.14.773820

**Authors:** Yucheng Xie, Hiroto Shiraki, Koshiro Shimamura, Yutaro Hori, Takehiko Kobayashi

## Abstract

Mouse ribosomal DNA (rDNA) comprises hundreds of copies in arrays on several chromosomes, some silenced by methylation. Whether methylation depends on sequence variation or chromosomal position has been unresolved, because rDNA arrays consist of homogeneous repeats. Using long reads, we profiled the sequence and CpG methylation of individual copies on single molecules. C57BL/6J rDNA resolved into five arrays, each with its own sequence variants, enhancer length and ends. Methylation followed the array, and position within it, rather than sequence: adjacent copies of different sequence were similarly methylated. This array-specific pattern was present in gametes. With age, methylation rose array by array in the small intestine, reducing active copies, and differences in output between SNP types were largely explained by methylation and enhancer length. Which copies are silenced is thus decided mainly by where they lie, and how much an active copy produces by its enhancer.

## Introduction

Ribosomal RNA genes (rDNA) are organized in tandem arrays, which in mammals lie on several chromosomes; each rDNA unit consists of a coding region for the 18S, 5.8S and 28S rRNAs and a noncoding intergenic spacer (IGS) (Figure 1a). rDNA copy number (CN) differs between individuals^1–3^, yet not all copies are transcribed^4–6^. In mammals, CpG methylation of the promoter silences the 47S transcription^7^, and individuals with more copies carry more methylated copies, suggesting that silencing buffers differences in CN^3,6,8,9^.

**Figure 1.**
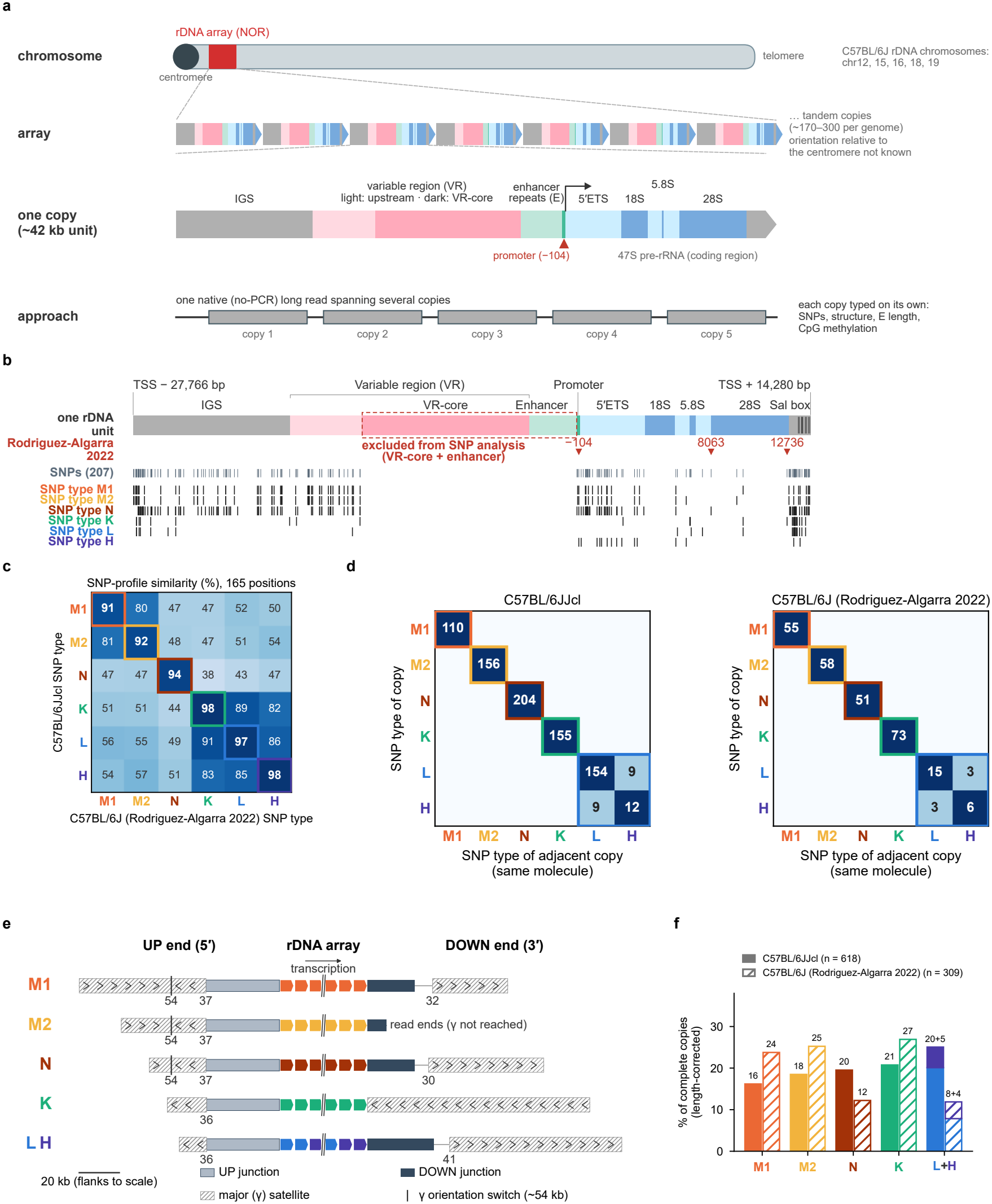
The rDNA of C57BL/6J resolves into six SNP types on five arrays. **a**, rDNA arrays (nucleolus organizer regions, NORs), the rDNA unit (IGS, intergenic spacer) and the typing of single copies on native long reads. **b**, SNP typing: the allele of each SNP type at the 207 informative positions (black tick, allele differs from the reference unit). Red triangles, the three positions typed by Rodriguez-Algarra et al.^3^. **c**, SNP-profile similarity between the SNP types called independently in C57BL/6JJcl (bone marrow) and in C57BL/6J (Rodriguez-Algarra 2022; MEFs), calculated as 100 × (1 − mean absolute difference in type allele frequency) at the SNP positions shared by the two datasets; boxes, best match for each type. **d**, SNP types of adjacent copies on the same molecule; numbers, copy pairs. **e**, Array ends: the non-rDNA sequence at the upstream (UP) and downstream (DOWN) end of each array; UP and DOWN refer only to the direction of rDNA transcription. Chevrons, orientation of the γ satellite on the rDNA sense strand (<, T-rich; >, A-rich); numbers, distance from the junction (kb). **f**, Share of complete copies of each SNP type, corrected for read length (Supplementary Methods S14). L and H are stacked because they form one array; M copies not resolved into M1 or M2 by their SNPs are omitted (C57BL/6JJcl, 10 of 628, 1.6%); assigning all of them to either type would raise its share by at most 1.1 percentage points.

What determines which copies are methylated remains unclear. In a *cis*-acting genetic model, the sequence of a copy determines its methylation, as proposed for the −104 adenine (A) variation in the promoter in mouse^3,10^. In a chromosomal model, the rDNA on which a copy lies determines it. Whole rDNA arrays are silenced in nucleolar dominance in hybrids^11–13^ and selectively within *Arabidopsis*^14^. Because adjacent copies are likely to share both a haplotype^3^ and their methylation^6^, the two models can be told apart only by comparing copies of different sequence that lie side by side on the same DNA molecules. rDNA methylation also rises after implantation^15^ and with aging^16^, differently between haplotypes^3^, arrays^17^ and tissues^18^, but none of these changes has been resolved for individual copies, because rDNA arrays are missing or only partially resolved in genome assemblies^19–21^.

Here, we profiled the sequence and CpG methylation of individual rDNA copies on single long DNA molecules from inbred mice. A mouse strain C57BL/6J rDNA was resolved into five arrays, and the methylation of a copy followed its array and its position within the array rather than its sequence. This pattern was present in gametes and early embryos, was weakest around implantation and was then rebuilt, which required the methylase DNMT3B. With aging, methylation of rDNA increased array by array in the small intestine but not in bone marrow or neurons. Among unmethylated copies, transcription rose with enhancer length, so that methylation and enhancer length together accounted for most of the difference in transcription level between SNP types.

## Results

### rDNA of C57BL/6J is resolved into six SNP types across five arrays

A mouse strain C57BL/6J (B6J) are known to carry rDNA arrays on five chromosomes, as shown by in situ hybridization^22^. To resolve the arrangement of copies in these arrays, we sequenced genomic DNA from the bone marrow of a single 8-week-old male C57BL/6JJcl mouse using PCR-free Oxford Nanopore Technologies (ONT) long-read sequencing (hereafter, the C57BL/6JJcl data).

We first performed single-nucleotide polymorphism (SNP)-based typing of individual rDNA copies. Because the variable region (VR) core of the IGS (positions −13,552 to −3,180) and the enhancer repeats (−3,180 to −234) are composed of repetitive elements whose copy number is highly variable, we excluded them from SNP typing (Figure 1a). Clustering of SNPs in the C57BL/6JJcl data identified six SNP types: M1, M2, N, K, L, and H (Figure 1b; Supplementary Figure S1). At position −104 of the promoter, which has been reported to be linked to epigenetic regulation^3,10^, types L and K carry A, whereas the other types carry cytosine (C). We also performed SNP typing on publicly available sequencing data from C57BL/6J mouse embryonic fibroblasts (MEFs)^3^ (hereafter, C57BL/6J (Rodriguez-Algarra 2022)) and obtained a similar classification (Figure 1c).

Next, to gain insight into how these different SNP types are arranged on chromosomes, we analyzed the co-occurrence of SNP types, that is, which types are found as neighboring copies on the same DNA molecule. In both the C57BL/6JJcl and C57BL/6J (Rodriguez-Algarra 2022) data, M1, M2, N, and K co-occurred only with copies of the same type, whereas H and L copies co-occurred with each other (Figure 1d; Supplementary Figure S2), suggesting that M1, M2, N and K each form a separate array and that H and L share one.

Independently, to better understand the chromosomal arrangement of rDNA, we analyzed the array ends, where rDNA joins non-rDNA sequence, in the C57BL/6JJcl data and found that they naturally fell into ten distinct structural types (Supplementary Figure S3). The rDNA copies appearing in the reads containing an array end correspond neatly to the five arrays inferred from the SNP types, M1, M2, N, K, and L/H, with exactly two end types found for each array (one at each end) (Figure 1e). The convergence of these two lines of evidence strongly suggests that SNP subtyping resolved the rDNA into five arrays corresponding to the five rDNA-bearing chromosomes.

We called the non-rDNA flank upstream of an array its UP end and the downstream flank its DOWN end, relative to the direction of rRNA transcription. Every end ran into major (γ) satellite, in most cases after a junction sequence shared by ends of the same direction (Figure 1e), so the arrays lie within pericentromeric satellite. Our reads were too short to reach the satellite at the M2 DOWN end, but published reads from C57BL/6J × CAST/EiJ F1 cells²⁸ spanned it and reached the satellite there as well. Major satellite has a uniform orientation relative to the centromere, as shown by CO-FISH^23^, although its orientation switches at some sites^24,25^. Next to the arrays, the satellite did not keep a single orientation but switched at some distance from the junction. Right next to the junction, its orientation was the same at every UP end but not at every DOWN end (Figure 1e). The same kind of pattern was found in both parental genomes of C57BL/6J × CAST/EiJ F1 cells^21^ (Supplementary Figure S4). Because it is unclear which part of this pattern carries the centromere-wide orientation, which way the arrays are transcribed relative to the centromere remains unresolved (see Discussion).

The arrays contained similar numbers of copies in the C57BL/6JJcl data, as estimated from the frequency of each SNP type, and in different proportions in the C57BL/6J (Rodriguez-Algarra 2022) data (N, 19.5% versus 12.2%; L+H, 25.0% versus 11.8%; Figure 1f). Because rDNA copy number varies between individuals even within an inbred strain (see below), this difference may reflect individual variation rather than a difference between colonies.

### Structural variations of mouse rDNA

The VR of the IGS (positions −18,017 to −3,180; VR-core −13,552 to −3,180) is highly complex, with copy number variation in multiple repeat elements. To resolve the VR structures, we split the reads into 300-bp bins and mapped them to reference sequences of the individual the repeat elements, which allowed us to analyze the elements in each rDNA copy in detail. The VR structures fell into 13 SNP type–structure combinations in the C57BL/6JJcl data, and largely the same combinations in the C57BL/6J (Rodriguez-Algarra 2022) data (Figure 2a). These VR types were strongly associated with the SNP types (M1-H), and each SNP type showed a distinct pattern of repeat expansion, suggesting that rDNA evolves within each array (Figure 2a; Supplementary Figure S5; all VR structures in Supplementary Figure S6). The same coupling was found in BALB/c and 129S1/SvImJ, whose arrays each carried their own VR structures (Supplementary Figure S7).

**Figure 2.**
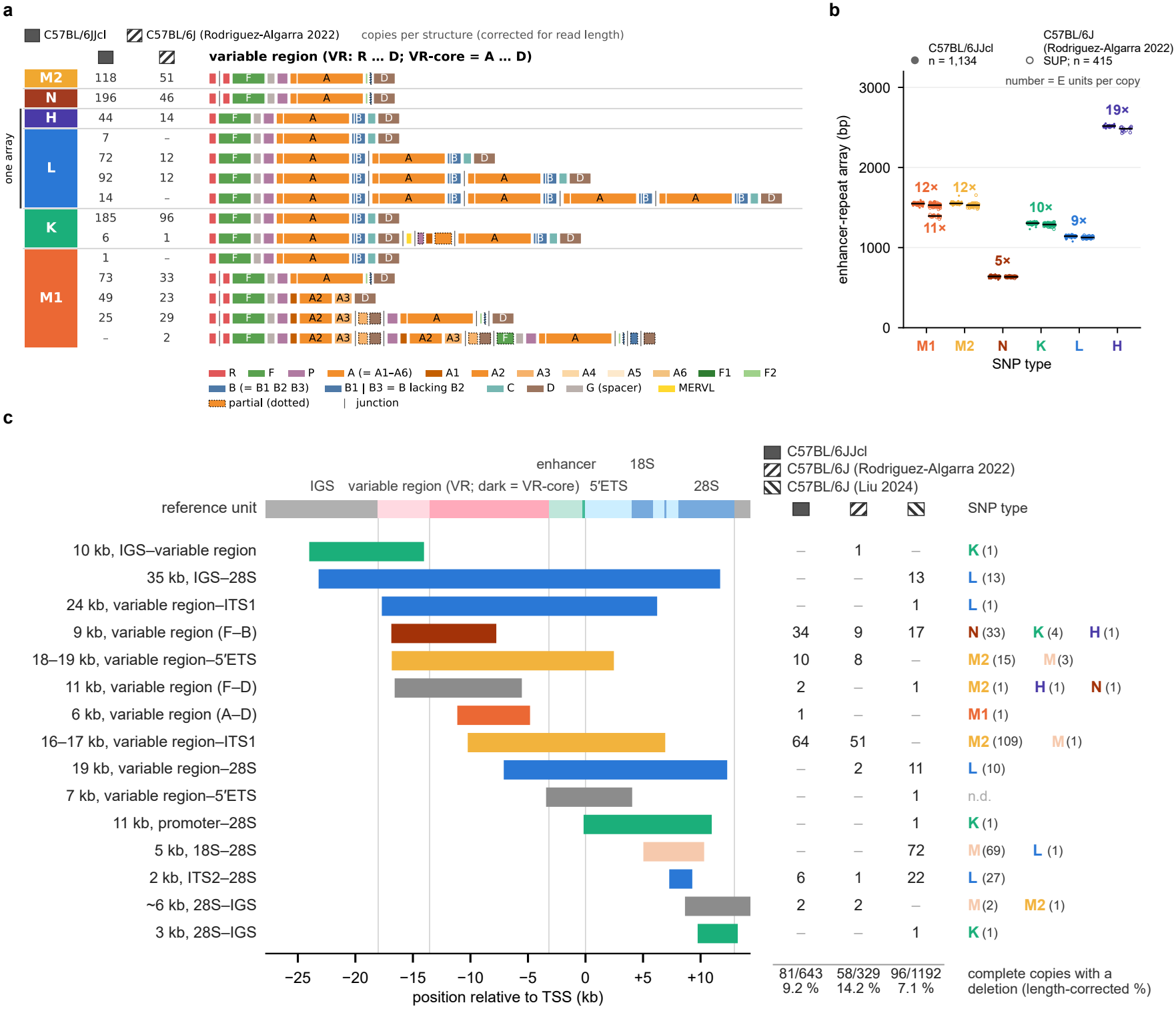
IGS structure, enhancer-repeat length and deletions follow the SNP types. **a**, Structure of the IGS variable region (VR, R … D; VR-core, A … D) for each SNP type. Elements: R, F (F1–F3), G, P, A (A1–A6), B (B1, B2, B3; B1 | B3, B lacking B2), B-ins (F2 plus the start of B1), C and D; dotted outline, partial element; gray box, sequence absent from the reference unit (length given). All structures are shown except those whose only unexplained part is an unassigned (gray) stretch and that were seen in ≤ 2 copies in each dataset; copy numbers are corrected for read length and rounded (Supplementary Methods S14), so a structure seen once can show 0 or 1. Copies whose cataloged deletion overlaps the VR are not shown. **b**, Enhancer-repeat array length per intact copy, by SNP type. Bars, medians; numbers, enhancer-repeat (E) units; the separate median line marks the 11-unit M1 copies of C57BL/6J (Rodriguez-Algarra 2022). **c**, Deletion classes (≥ 1.8 kb) in the three C57BL/6 datasets. Each bar marks the part of the unit removed by one deletion class and is colored by the SNP type that carries it (gray, more than one type, none ≥ 80 %; light orange, M copies not resolved into M1 or M2). Classes are named ‘length, start region–end region’, with the variable-region elements removed given in parentheses. A deletion copy is assigned its own SNP-type call or, if it has none, the type of the other copies on the same molecule when these are all of one type. Right, copies carrying the deletion in each dataset (–, not observed) and the SNP types carrying it (typed copies in parentheses; n.d., no typed copy). Bottom, percentages corrected for read length (Supplementary Methods S14).

The enhancer repeat in the VR is another region known to exhibit copy number variation. We measured its length in each rDNA copy and found a specific correspondence between enhancer repeat length and SNP type (M1-H) in the C57BL/6 datasets (Figure 2b). In the C57BL/6JJcl data, N, L, K, M1, M2, and H carried 5, 9, 10, 12, 12 and 19 repeat units, respectively. The correspondence is not one-to-one. M1 and M2 were indistinguishable by this measure (12 units in every C57BL/6JJcl copy, whereas 18% of C57BL/6J (Rodriguez-Algarra 2022) M1 copies carried 11 units; Figure 2b), consistent with their similarity in SNP profile, but other types could be clearly distinguished by the enhancer repeat length alone, making enhancer repeat length a useful marker for assigning a copy to its array. This enhancer repeat length profile agreed with previous studies that mapped enhancer-length variants genetically, which assigns each array to a chromosome (Supplementary Figure S8)^26,27^.

We also profiled rDNA copies that contain large deletions (Figure 2c). In the C57BL/6JJcl data, about 9% of complete rDNA copies carried deletions larger than 1.8 kb (corrected for read length; see Supplementary Methods S14), and 89% of these deletion-containing copies had an incomplete coding region, rendering them “broken” (8.2% of all complete copies). In contrast, ∼ 0.2% of human rDNA copies carry such structural changes, detected with a similar split-read approach and a lower threshold (> 500 bp)^6^. The same deletion classes were found in the C57BL/6J (Rodriguez-Algarra 2022) data, at a higher frequency (14.2% of complete copies; 7.1% in the C57BL/6J (Liu 2024) data). We also found that mouse rDNA arrays contain large non-rDNA insertions (∼23.5 kb) composed mainly of repeat elements similar to those at the DOWN rDNA/non-rDNA junction (DOWN-junction element, Supplementary Figure S9). Such insertions have not been reported in human rDNA arrays.

### Comparison of rDNA sequence variation across mouse strains

To test whether our findings in B6J hold more generally, we analyzed publicly available whole-genome sequencing data from other mouse strains. Most common inbred strains are thought to derive from a pool of fancy mice of *Mus musculus domesticus* origin^28^, whereas strains such as MSM/Ms and CAST/EiJ were established independently from wild-caught mice (Figure 3a). We first examined enhancer-repeat number together with the −104 position SNP. Many *domesticus*-derived strains resembled B6J, with −104 A copies strongly enriched among copies with nine or ten enhancer repeats (Figure 3a). In C57BL/6NJcl, each SNP type carried the same enhancer length as in C57BL/6JJcl except N, whose copies mostly carried 10 rather than 5 repeats (13 of 15 copies; Figure 3b). The wild-derived strains showed very different patterns (Figure 3a), and MSM/Ms lacked −104 A copies altogether. Among the public datasets, only BALB/c and 129S1/SvImJ testis reads were long enough to compare neighboring copies. BALB/c copies formed at least four co-occurrence groups (Figure 3c), although BALB/c carries five rDNA-bearing chromosomes^29^, so one group may consist of two arrays. In 129S1/SvImJ, SNP types 2, 3 and 4 formed one array, with a single type-3 copy at the junction between a type-4 block and a type-2 block (Supplementary Figure S10). VR structures were likewise inherited with their arrays: the L type structure was also found in BALB/c, BALB/cJ and A/J, with 99.5–99.8% identity to C57BL/6J, as close as two copies within one strain (Supplementary Figure S6).

**Figure 3.**
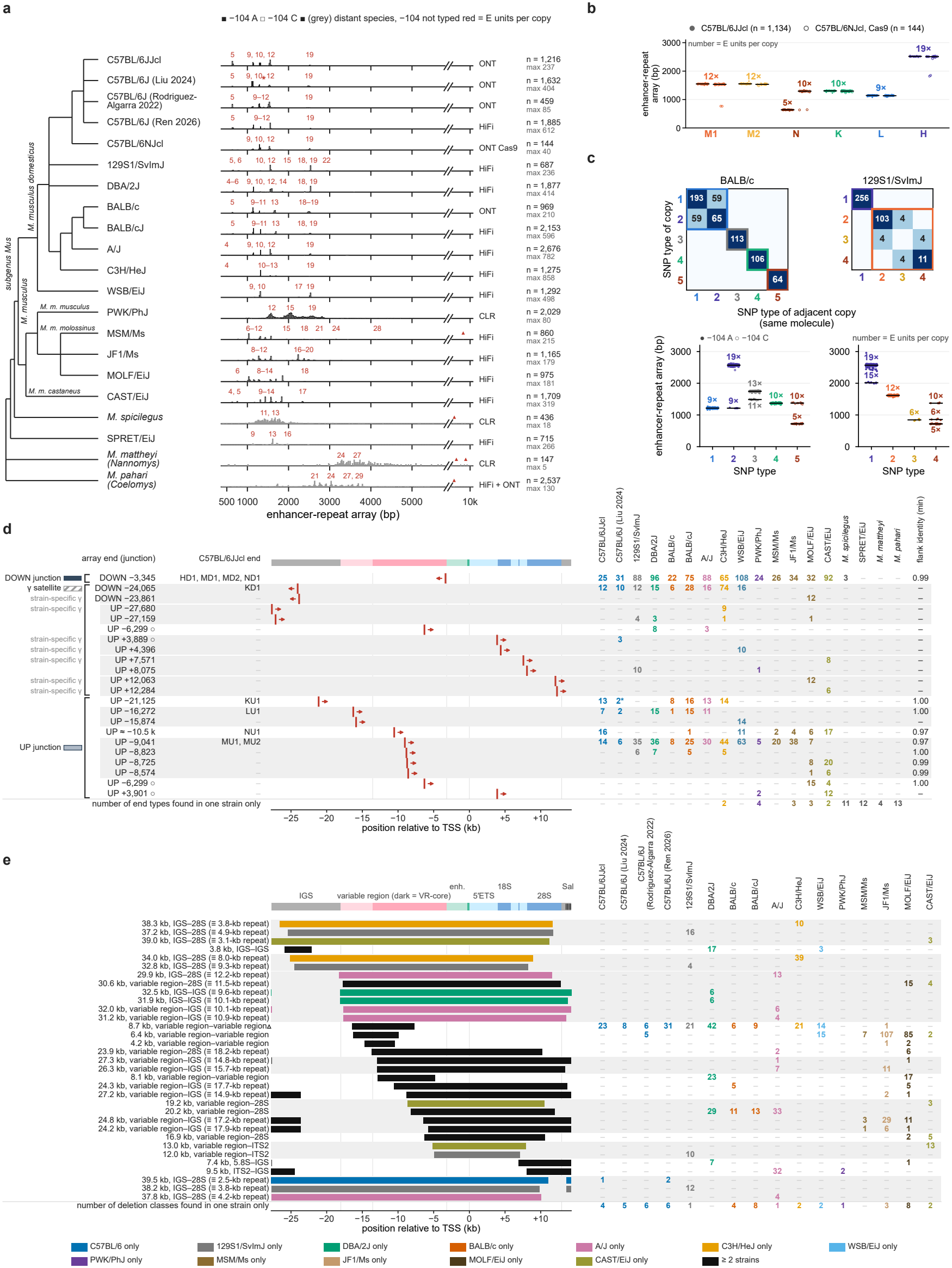
rDNA arrays across laboratory and wild-derived mouse strains. **a**, Left, relationships among the strains (topology only; laboratory strains after Petkov et al.^65^, subspecies after Yang et al.^28^ and other *Mus* species after Suzuki et al.^30^ and Chevret et al.^31^). C57BL/6NJcl, native Cas9-enriched copies (young small intestine; −104 base from the SNP type). Right: n, copies (ONT) or reads (HiFi, CLR); max, copies in the tallest 20-bp bin; ▴, arrays beyond the axis break. For PWK/PhJ and the other *Mus* species (gray; −104 not typed), red numbers, array length ÷ unit length (124–136 bp). *, a C57BL/6J (Liu 2024) copy with 10 units at the 11-unit position. **b**, Enhancer-array length per copy by SNP type in C57BL/6JJcl (copies of Fig. 2b) and C57BL/6NJcl (as in a). Bars, medians. **c**, SNP types of BALB/c and 129S1/SvImJ (testis, ONT), called with each strain’s own SNPs. Top, SNP types of adjacent copies on the same molecule; frames, types that form one array (Supplementary Fig. S10). Bottom, enhancer length by type (symbols as in a). **d**, Array-end types shared between strains. Red bar, junction; arrow, side of the array; numbers, reads; gray bands, end families (same flank, junctions within 550 bp); ○, one junction joined to different flanks; *, 60 bp from the C57BL/6JJcl position. Flank identity, lowest between strains over 1 kb next to the junction (–, γ satellite or seen in one strain only). **e**, Deletion classes (≥ 1.8 kb) shared by ≥ 2 strains or nearly identical between strains (gray bands; both ends within 1.5 kb). Bars that cross the end of the unit wrap around; numbers, reads per dataset; △, class found on array-end copies; ≡, read pattern that also fits a tandem repeat of that size. Classes found in one strain only are shown in Supplementary Fig. S14.

We also examined four other *Mus* species: *M. spretus* (SPRET/EiJ) and *M. spicilegus*, which separated from *M. musculus* about 1.7 and 1.2 million years ago^30^, and *M. mattheyi* and *M. pahari*, whose subgenera (*Nannomys* and *Coelomys*) separated from the subgenus *Mus* 6.8–7.8 million years ago^31^. Their enhancer arrays, built from each species’ own 124–136-bp unit, also fell into a few predominant lengths per species (Figure 3a), and their IGS variable regions consisted of sub-units of the same sequence family as the *M. musculus* elements, arranged differently in each species (Supplementary Figures S6 and S11).

Next, we examined where the arrays end within the terminal rDNA copies. Within *M. musculus*, almost all array ends fell into a few types shared between strains (Figure 3d; Supplementary Figure S12). At the DOWN end, two types predominated; one of them was found in every *M. musculus* strain, including the wild-derived MSM/Ms and CAST/EiJ, with the rDNA joined to the same junction sequence at the same position in the unit (Figure 3d), suggesting a common origin within *M. musculus*. At the shared N-type UP end, the rDNA itself was also alike, with the same tandem of short variable-region units, a repeat pattern that is rare inside the arrays of *domesticus*-derived strains (Supplementary Figure S13). Of the four other *Mus* species, only *M. spicilegus* shares an *M. musculus* end type, and the others have ends of their own (Supplementary Figure S12).

We next compared large deletions within rDNA arrays between strains. More than half of the deletion classes were found in only one strain (41 of 74; Figure 3e; Supplementary Figure S14), consistent with their frequent gain and loss through recombination between copies. Deletion breakpoints were enriched about fivefold at the Sal-box cluster just downstream of the transcription termination site (TTS) (20 of 148 breakpoints, 13.5% versus 2.5% expected; P = 1 × 10⁻⁹), suggesting that some deletions arise from replication arrest-dependent double-strand breaks at the replication fork barrier located there.

### Neighbors predict a copy’s methylation better than its SNP type

Having resolved the arrangement of rDNA arrays in B6J mice, we next turned to CpG methylation. We first analyzed the C57BL/6JJcl and C57BL/6J (Rodriguez-Algarra 2022) ONT using native CpG methylation calling. In the C57BL/6JJcl data, 78% of copies had ≤25% CpG methylation, and the rest spread over intermediate to high levels without a distinct peak (Figure 4a). Copies that lost their promoter to a deletion, and so cannot be transcribed, were about twice as methylated as the intact copies on the same molecule (16.4 ± 1.1% versus 7.9 ± 0.9%, mean ± SEM; Supplementary Figure S15).

**Figure 4.**
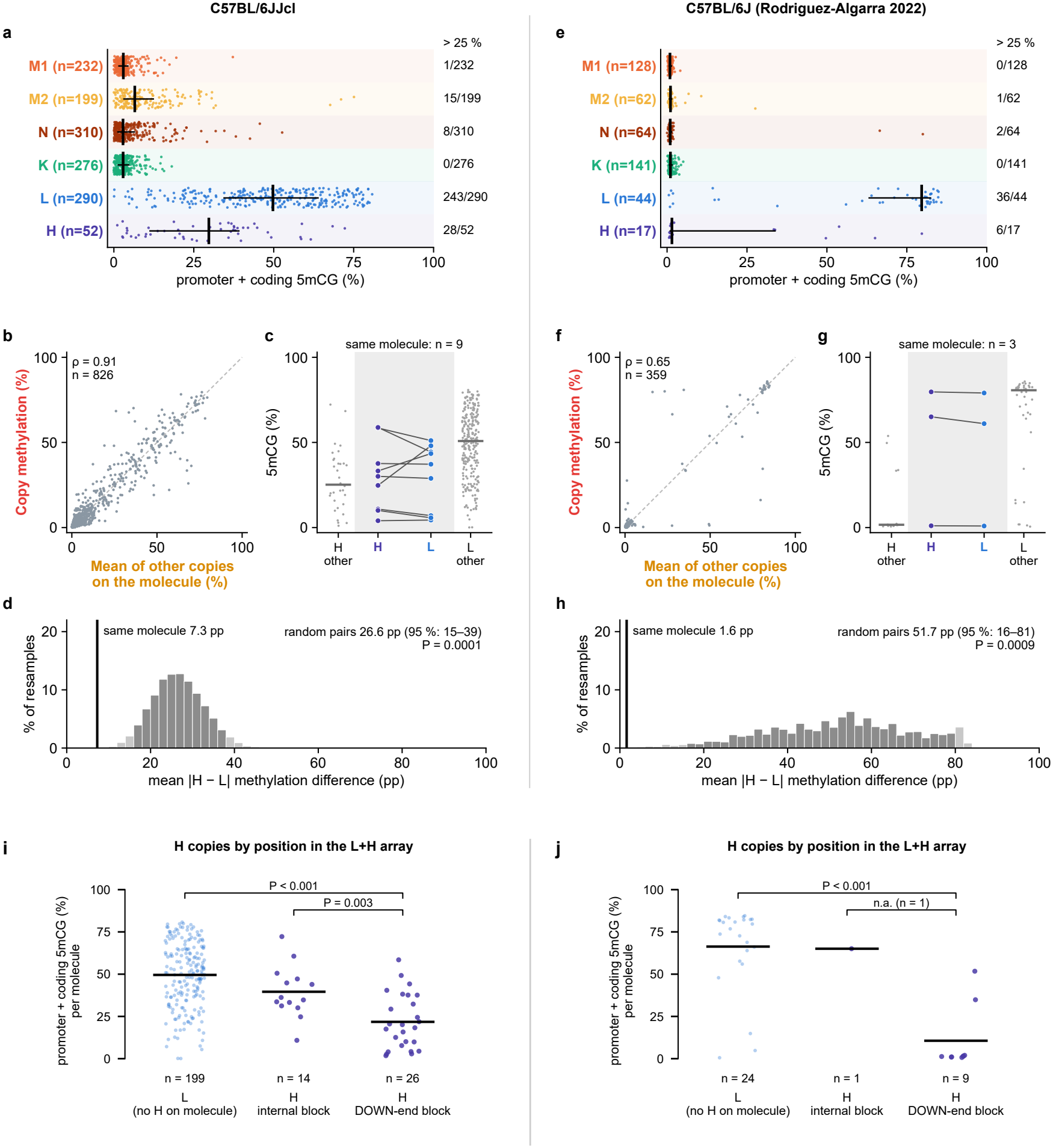
Neighboring copies share their methylation, regardless of SNP type. C57BL/6JJcl, bone marrow; C57BL/6J (Rodriguez-Algarra 2022), MEFs. **a**, **e**, CpG methylation of each copy over the promoter and coding region (TSS −500 to the 3′ end of 28S), by SNP type. Dots, copies (intact, typed, ≥ 759 CpG calls); vertical bar, median; horizontal bar, interquartile range. **b**, **f**, Methylation of each copy against the leave-one-out mean of the other copies on the same molecule. ρ, Spearman correlation; n, copies. ρ is over all copies; within arrays (each copy as the deviation from its SNP-type mean), ρ = 0.82 (C57BL/6JJcl) and 0.78 (C57BL/6J (Rodriguez-Algarra 2022)). **c**, **g**, H and L copies on the same molecule (joined by lines) compared with H and L copies on other molecules (‘other’). **d**, **h**, Mean |H − L| methylation difference between H and L copies on the same molecule (for each molecule, the mean of its H copies vs the mean of its L copies; vertical line), compared with the distribution of the same statistic for random H–L pairs from different molecules (same number of pairs; 20,000 resamples; light gray, outside the central 95 %). P, fraction of resamples with a difference ≤ the observed one. **i**, **j**, Methylation by position of the H copies in the L+H array. Each read is represented by the mean of its L copies (L molecules) or of its H copies (H groups); bars, means; P, Mann–Whitney test between groups (n.a., not applicable, n = 1).

Grouping rDNA copies by SNP type showed that methylation differed between arrays (Figure 4a, e). Moreover, the methylation levels of neighboring copies were strongly correlated (Figure 4b, f; Supplementary Figure S16), and the mean of the other copies on the same molecule predicted a copy’s methylation better than its SNP type did (leave-one-molecule-out R^2^ 0.92 versus 0.65; C57BL/6J (Rodriguez-Algarra 2022), 0.84 versus 0.59). To test whether a copy’s methylation depends on its sequence or on its position, we compared H and L copies, which lie in the same array but differ in sequence. L copies were clearly more methylated than H copies on average (Figure 4a, e), but adjacent H and L copies had much more similar methylation levels than randomly chosen H and L copies (Figure 4c, d, g, h). H copies occur both at the DOWN end of the array and interspersed among L copies in its interior, and the interior H copies were clearly more methylated than those at the DOWN end (P = 0.003, 14 versus 26 molecules; Figure 4i, j; Supplementary Figures S17–S19). The difference in average methylation between the two types thus reflects where their copies lie in the array, not their own sequence variants.

To ask when the array-specific pattern arises, we analyzed public bisulfite sequencing data from gametes and early embryos. L type copies were more methylated than other copies in sperm, and also in oocytes and blastocysts, whose genomes are otherwise far less methylated^32^ (Supplementary Figures S20 and S21). L type methylation was lowest around implantation (21% of L reads at E4.5, versus 63–75% in oocytes) and rose again afterwards (41–48% at E7.5–E10.5). After implantation, L type methylation required DNMT3B: in E8.5 *Dnmt3b*-knockout embryos, L type copies were present but almost completely unmethylated (0.4% and 2.8% of 1,540 and 2,400 L reads more than 25% methylated, versus 14–52% in wild-type embryos; L type copies made up 11–16% of reads, as in wild-type embryos (15–24%); Supplementary Figure S21; data from Auclair et al.^33^). In placentas of reciprocal C57BL/6 × CAST/EiJ crosses^34^, L type copies were methylated whichever parent transmitted them (Supplementary Figure S22).

### rDNA in small intestine gains methylation with aging

We then returned to one of our original questions: how do rDNA copies gain DNA methylation with age? We compared mean CpG methylation of rDNA in the small intestine, bone marrow, and neurons of 8-week-old and 2-year-old mice of the three strains, C57BL/6JJcl (B6J), C57BL/6NJcl (B6N; small intestine only), and BALB/cAJcl using enzymatic methyl (EM) conversion followed by PCR amplification of rDNA and ONT sequencing. Of the three tissues examined, only the small intestine accumulated methylation with age (Figure 5b). In the small intestine of a young C57BL/6JJcl mouse, 51% of copies had ≤10% CpG methylation, forming a sharp peak, and the remaining methylated copies spread broadly across intermediate-to-high levels, with no distinct high-methylation peak. In an old C57BL/6JJcl mouse, in contrast, the distribution of mean per-copy methylation changed markedly into a bimodal pattern of hypomethylated and hypermethylated copies (40% ≤10% and 44% >75% methylated; Figure 5a; every mouse in Supplementary Figure S23). The increase was spread along the whole promoter-to-18S amplicon rather than confined to particular CpG sites (Supplementary Figure S24). To understand how this age-related methylation is established, we separated the copies by SNP type and plotted per-copy mean methylation (Figure 5c). In B6J, the L+H types array, which was already partly methylated in young mice, became mostly fully methylated. N, M2 and K types also gained methylation (by 39, 42 and 33 percentage points), whereas M1 remained largely unmethylated. Per-type methylation differs between the native data (Figure 4a) and the 7-kb amplicon (Figure 5c) because the windows (−500 to the end of 28S versus −260 to +6,531) and the mice differ; in the one mouse sequenced both natively and with an amplicon, the two agree per enhancer class (within 4.3 percentage points and in the same order; Supplementary Figure S25). In bone marrow, where mean methylation did not change with age, the array-resolved distributions of per-copy methylation also showed no clear change (Figure 5c). These patterns were consistent between biological replicates, and similar array-specific methylation gains were observed in BALB/cAJcl (Figure 5c) and C57BL/6NJcl (Figure 6c) mice, with patterns characteristic of each strain (Supplementary Figure S26). Together, these results suggest that age-related rDNA methylation is acquired in an array-dependent manner, rather than uniformly across copies.

**Figure 5.**
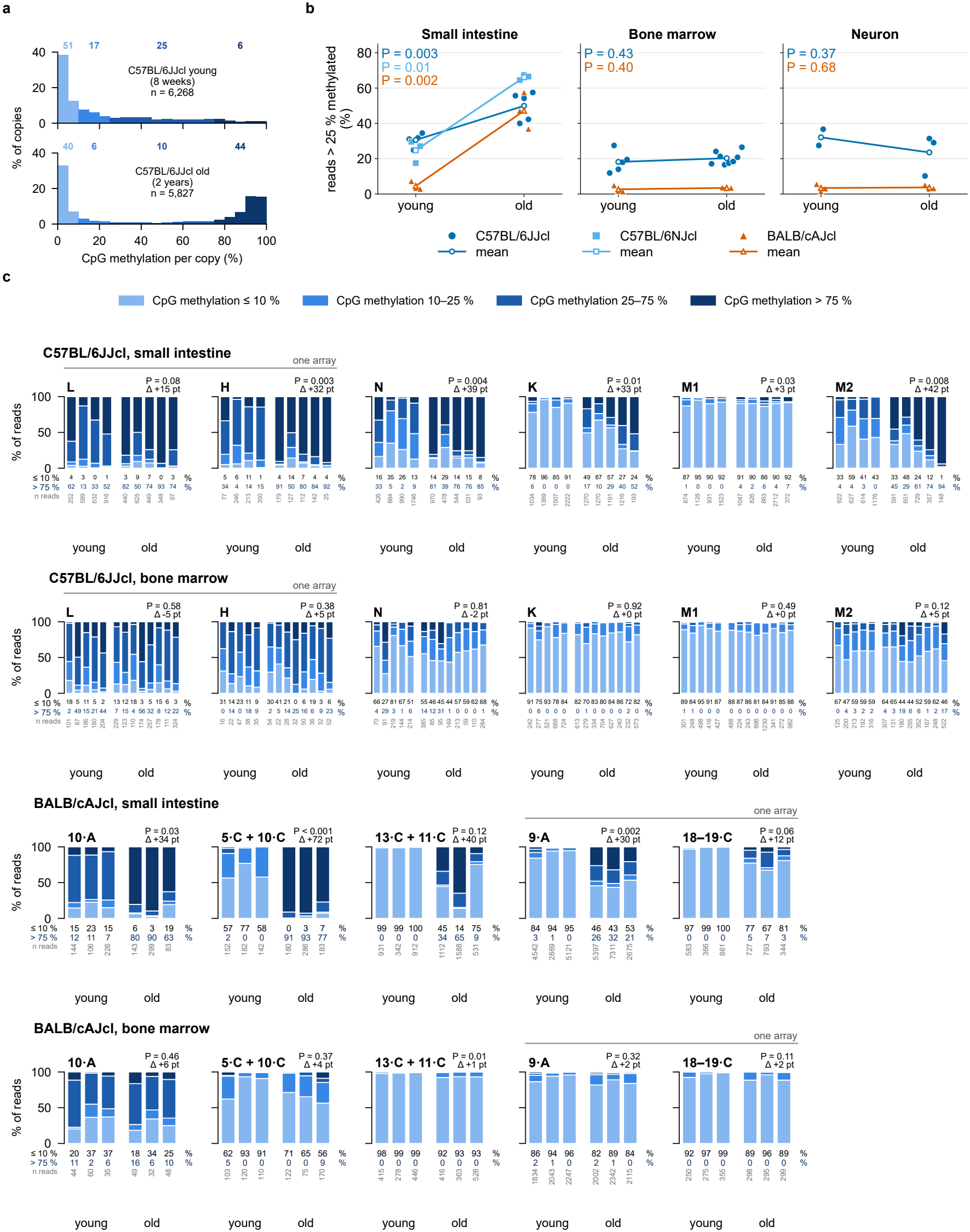
rDNA methylation rises with age in the small intestine, array by array. **a**, CpG methylation per rDNA copy in the small intestine of one young and one old C57BL/6JJcl mouse (7-kb EM-seq amplicon as in c; one read = one copy; 5 % bins). Colors, the four methylation classes of c; numbers, % of copies in each class. **b**, Percentage of reads > 25 % methylated per mouse; open symbols and lines, means. P, Welch’s t-test, young vs old for each strain, on the logit-transformed per-mouse percentage (mouse as the unit of analysis). Small intestine and bone marrow were analyzed with the 7-kb amplicon and neurons with the 2-kb amplicon (5′ETS; the two amplicons are compared in Supplementary Fig. S35). **c**, Methylation of each array with age (7-kb EM-seq amplicon covering TSS −260 to +6,531: promoter, 5′ETS and 18S; one read = one copy). C57BL/6JJcl reads were assigned to SNP types with markers that can be read on the Crick strand (Methods); BALB/cAJcl reads were assigned to enhancer-repeat classes (E units · −104 base) with array-specific SNP markers (5·C and 10·C, and 13·C and 11·C, cannot be separated by SNPs and are shown together; they are shown separately in Supplementary Fig. S26). Each bar, one mouse. ‘One array’, classes on the same array (Figs 1d and 3c). Mice with < 5 reads of a class are not shown. P, Welch’s t-test on the per-mouse mean read methylation, young vs old; Δ, difference between group means (old − young, percentage points).

**Figure 6.**
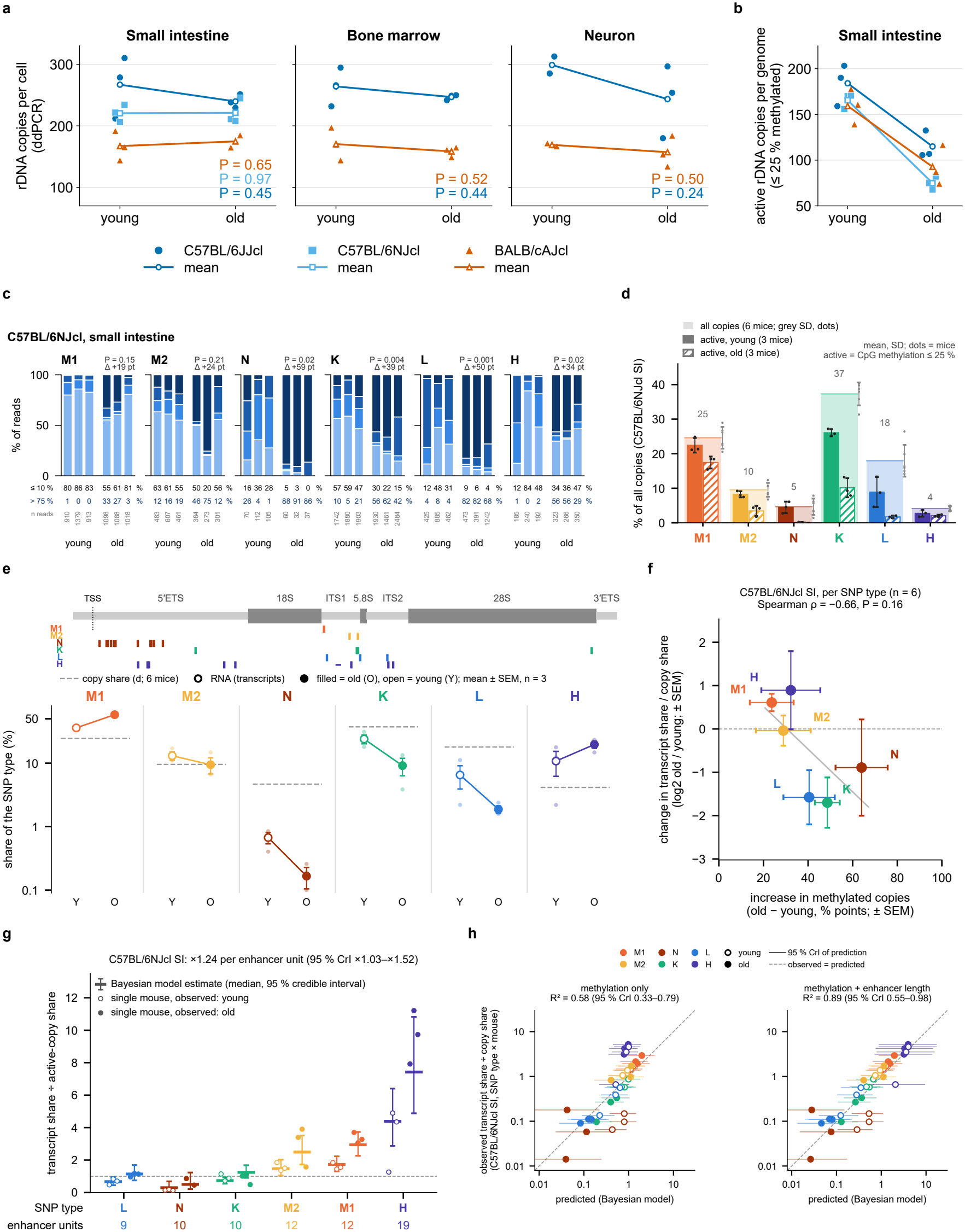
rRNA composition can be inferred from rDNA methylation and enhancer length along aging. **a**, rDNA copies per cell (28S vs *Tfrc*) in the DNA samples of Fig. 5b. Open symbols and lines, means; P, Welch’s t-test, young vs old. **b**, Active copies per genome in the small intestine, calculated as copies per cell (a) × the fraction of 7-kb amplicon reads with CpG methylation ≤ 25 % (Fig. 5b); symbols as in a. **c**, Methylation of each SNP type with age in C57BL/6NJcl small intestine (7-kb EM-seq amplicon; two libraries per mouse pooled; encoding and statistics as in Fig. 5c). N is under-represented in one library (60–112 N reads per mouse after pooling). **d**, Share of each SNP type among copies in C57BL/6NJcl small intestine (non-converted long amplicon; six mice). Numbers, mean %. Active copies, copy share × fraction of 7-kb reads ≤ 25 % methylated. **e**, Transcript share of each SNP type. Top, the 47S unit with the type-specific positions read in total RNA-seq. Below, share of each type among transcripts (per mouse, type-allele reads pooled over its positions, Methods; faint dots, individual mice; values < 0.1 % are plotted at 0.1 %). **f**, For each SNP type, the gain in methylated copies with age (reads > 25 % methylated) against the change in transcript share relative to copy share; mean ± SEM. **g**, Transcription per active copy (transcript share ÷ active-copy share from d) by SNP type, estimated with the Bayesian model (Supplementary Methods S13). **h**, Observed transcript share per copy share for each SNP type in each mouse against the model prediction (posterior median, 95 % credible interval, CrI). R², Bayesian R² with 95 % CrI.

### Age-related methylation is accompanied by a shift in rRNA composition

Finally, we examined how rDNA methylation relates to rRNA transcription. Because the number of active copies depends on both CN and methylation, we first quantified rDNA CN by droplet digital PCR (ddPCR). CN differed modestly among individuals of the same inbred background, consistent with the variation in rDNA cluster size seen by FISH between inbred C57BL/6 mice^35^. This interindividual variation was larger than the technical variation, indicating that it is biological, but it was small relative to the differences in CN between strains, which have also been reported between C57BL/6 and BALB/c mice^36^ (Supplementary Figure S27). Mean CN did not change with age (Figure 6a). Assuming that rDNA copies with more than 25% methylation are silenced, we calculated active rDNA CN (Figure 6b). In the small intestine of young mice, the three strains differed in total CN by about 100 copies (167–267) but their numbers of active copies did not differ detectably (159–184; P = 0.28). In old mice, the number of active copies decreased to about 75–115. To examine how rDNA methylation relates to the balance of transcription among SNP types, we analyzed young and old B6N mice, which differ from B6J in copy number per array and in the dynamics of age-related rDNA methylation (Figures 6c and 6d). We performed RNA-seq on the small intestine without rRNA depletion and determined the composition of transcribed rRNA variants using SNPs (Supplementary Figure S28). The markers lie in different parts of the precursor rRNA, so differences in processing between regions could affect these shares. With age, the relative share of rRNA transcribed from each SNP type shifted, which changed the sequence composition of the rRNA pool (Figure 6e and Supplementary Figure S28). Among these markers, the K type marker at +12,822 lies within mature 28S rRNA. The K allele fell from 18–31% of 28S transcripts in young mice to 4–13% in old mice (Supplementary Figure S28), indicating that the shift extends to mature, ribosome-incorporated rRNA. SNP types that gained more methylation tended to lose more of their share of transcription (Spearman ρ = −0.66, P = 0.16; n = 6 SNP types; Figure 6f).

If methylation alone decided transcription, each SNP type’s share of transcripts would equal its share of active copies (copy share × fraction of 7-kb reads ≤25% methylated, per mouse). We called the ratio of the two “the output per active copy” and estimated it with a hierarchical Bayesian model of the underlying RNA-seq, amplicon and EM-seq read counts (see Supplementary Methods S13). It differed between SNP types about 15-fold, from 0.30 (N) to 4.4 (H) in young mice (relative scale; posterior medians; Figure 6g). Because the SNP types also differ in enhancer-repeat number (Figure 2b), and these repeats enhance rDNA transcription in *cis* in reporter assays^37–40^, whereas evidence from native rDNA copies is correlational and inconsistent^41–43^, we asked whether enhancer length could explain the difference. Output per active copy rose with enhancer length, from L (9 repeats) to H (19 repeats) types, by ×1.24 per repeat (95% credible interval, CrI, ×1.03–×1.52; young ×1.19, old ×1.29; Spearman ρ = 0.88, P = 0.03 in young mice; Figure 6g). N type, with 10 repeats, had lower output than this trend predicts.

To estimate how much of the difference between SNP types is explained by methylation and by enhancer length, we refitted the model to the output per copy (transcript share ÷ copy share), with the effect of the active fraction estimated rather than fixed. Within mice, methylation alone explained 58% (33–79%) of the variation between SNP types, and methylation and enhancer length together explained 89% (55–98%) (Bayesian R^2^; Figure 6h).

## Discussion

Long reads allowed us to separate the sequence of a copy from its position, and the data favor position. Methylation differs between arrays but does not follow the −104 variant^3,10^, that is, L and K types both carry A, yet only L type is methylated, and H type carries C but is methylated like the L type copies next to it on the same molecule (Figure 4c, d). A copy’s neighbors predict its methylation better than its SNP type does (Figure 4b, f), and the two arrays of nearly identical sequence, M1 and M2, diverge with age (Figure 5c), as expected if position rather than sequence decides. M1 and M2 separate the two parts of the model: their methylation diverges with age, yet their enhancers are identical and their output per active copy is the same (Supplementary Figure S29). We further extend the chromosomal model to position within the array: in the L+H array of B6J, H copies at the DOWN end of the array were less methylated than those in its interior (Figure 4i, j). Copies at the same position still differed between molecules (Figure 4i); because each molecule comes from one cell, this spread may reflect differences between cells.

In young mice of three strains, the numbers of active copies did not differ detectably despite different total copy numbers, and old mice had fewer in the small intestine. Arrays may compensate for one another: in BALB/c mice whose chromosome 18, which carries the active rDNA array, was replaced by an rDNA-free chromosome 18 from the wild-derived MOA strain, the normally silent array on chromosome 12 became active^29^. Transcript output per copy, however, differed many-fold between SNP types (Figure 6d, e) and was explained largely by methylation, which decides how many copies of a type are active, and by the enhancer, whose length scales how much an active copy produces (Figure 6f–h). The repeat sequence may contribute as well: K and N types carry the same number of repeats but differ at 41 positions, and their output per active copy differed several-fold (Supplementary Figure S29). N type has both the most divergent enhancer of the six types and the lowest output; with six arrays these cannot be separated, so the contribution of the sequence cannot be quantified here.

Why methylation increased with age in the small intestine but not in bone marrow is unclear. One possibility is that it accumulates with cell division^44^ and that bone-marrow cells descend from lineages with fewer divisions: the marrow may be renewed more slowly^45^, and its dormant stem cells divide only rarely^46^, although short-term stem cells keep proliferating^47^. Young and old mice came from different facilities of the supplier (CLEA Japan; see Supplementary Methods S1), so facility and age are confounded in our design, that is, the result we rely on is the array-specific pattern of the gain rather than its magnitude.

Arrays appear to evolve separately. In two C57BL/6J colonies, no molecule carried copies of two different SNP types except H and L types, which share one array, and each variable-region variant was confined to one array. Deletion breakpoints are enriched at the replication fork barrier site (Figure 3e)^48,49^, suggesting that unequal sister-chromatid exchange within an array changes its size but not its identity^50^. Array size can differ between lines and individuals. In the haploid ES cells used for the telomere-to-telomere assembly^19^, L type made up most copies, and N type lay at the end of the L+H type array instead of forming its own array (Supplementary Figures S30–S33). These cells derive from a C57BL/6J line that separated early from the Jackson Laboratory colony^51,52^ and were then kept in culture, where rDNA recombination is frequent^35^, so their rDNA need not represent that of typical C57BL/6J mice.

Every array end lies within the major satellite, whose orientation, including its switches^24,25^, follows a fixed pattern at each array end, so the satellite next to an array cannot tell which way the array is transcribed relative to the centromere. The UP- and DOWN-junction sequences are, to our knowledge, the first rDNA array-end sequences described outside primates. Unlike the human distal junction, which anchors its array at the nucleolus^53–56^, neither mouse junction carries a full-length LINE1; whether the DOWN-junction element holds its array at the nucleolus, keeping the nearest copies active, is still unknown.

Which rDNA array is methylated is not fixed across strains, or even within a strain: in C57BL/6JJcl the L+H type array on chromosome 12 is already partly methylated in young mice, whereas the closely related C57BL/6NJcl has its own array-specific pattern in young and old mice (Figures 5c and 6c); likewise, the chromosome 12 rDNA array of BALB/c was already methylated in adult liver in one colony^29^, whereas in BALB/cAJcl small intestine it gains methylation mostly with age (Figure 5c). Within one nucleus, the choice is made array by array: in placentas of reciprocal C57BL/6 × CAST/EiJ F1 hybrids, the C57BL/6 L type array is methylated whichever parent transmits it, while the other arrays are not (Supplementary Figure S22).

The higher methylation of L type copies in gametes is rebuilt after implantation by DNMT3B, which methylates every array rather than selecting L type, so the array-specific pattern, not the methylation itself, passes between generations. Apart from the *Dnmt3b* knockout, the associations of methylation with arrays are observational.

In conclusion, transcription of mouse rDNA depends jointly on epigenetic and genetic properties: whether a copy is silenced is decided largely by where it lies, not by what it is, and how much an active copy contributes depends on its enhancer (Figure 7).

**Figure 7.**
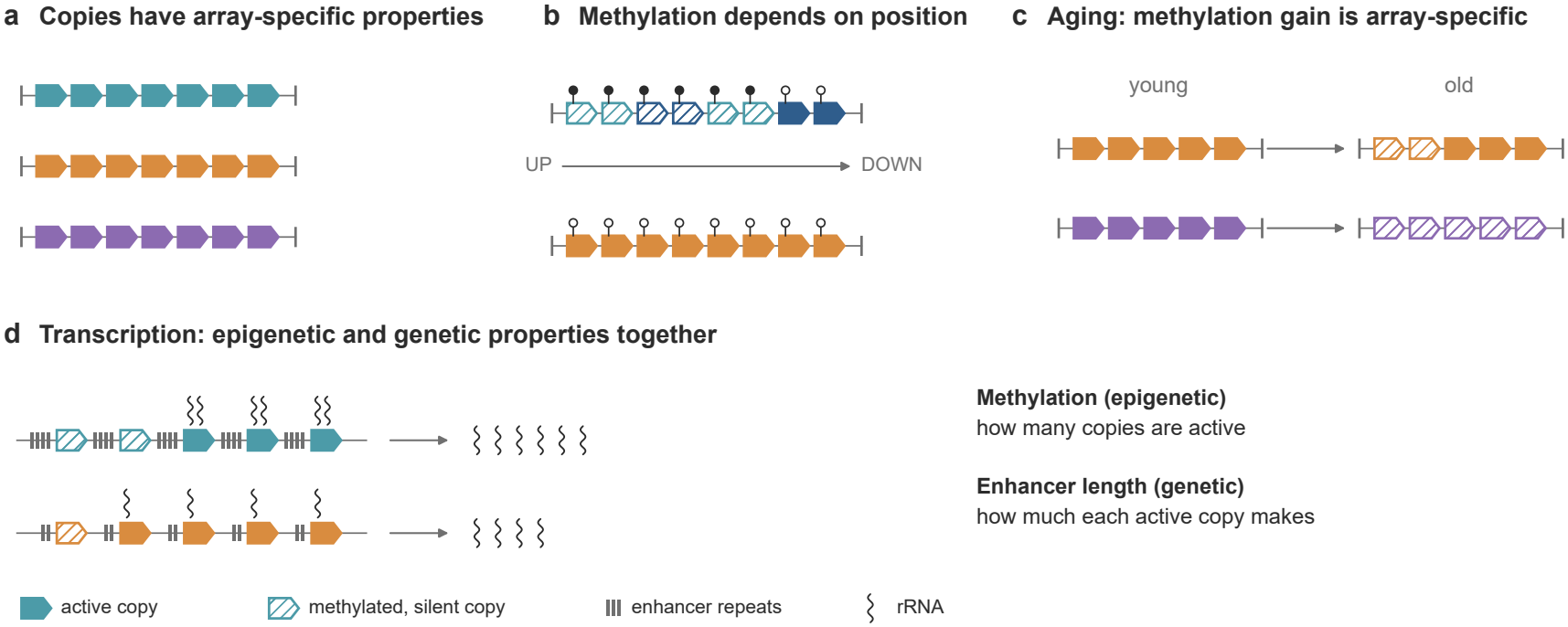
Model: the position of a copy determines its methylation, and methylation and the enhancer together shape transcription. **a**, rDNA copies form a few arrays, each with its own sequence (SNP type), IGS structure and ends. **b**, The methylation of a copy follows its position rather than its sequence. Neighboring copies share their methylation regardless of sequence; in the L+H array, copies near the DOWN end (not the terminal copy, which is usually incomplete) are less methylated than those in the interior, even when they carry the same sequence variant; and the methylation level differs between arrays. **c**, With aging (small intestine), copies gain methylation to different extents depending on their position: an array can become methylated in part or as a whole, while other arrays remain unmethylated (not drawn). The number of active copies falls, and the composition of the rRNA shifts. **d**, Methylation, an epigenetic state, determines how many copies of an array are active; enhancer length, a genetic property of the array, scales how much each active copy transcribes. In the example, the array with the longer enhancer produces more rRNA from fewer active copies. Together, the two account for most of the difference in output between SNP types; the remaining difference points to a further factor, such as the position of the copies within the nucleolus. Colors indicate arrays, not SNP types (dark blue in b, a second sequence variant within the same array). Schematic; copy numbers are not to scale. Which end of an array faces the centromere is not known.

## Methods

### Animals and samples

All mice were male and were purchased from CLEA Japan. C57BL/6JJcl (B6J) and BALB/cAJcl mice were used at ∼8 weeks (young) or 23–24 months (old). C57BL/6NJcl (B6N) mice, derived from CLEA Japan stock and bred and aged in our animal facility, were used at ∼8 weeks (three young) or ∼24 months (three old). Mice were anesthetized with isoflurane and killed by cervical dislocation. Small-intestine mucosa and bone marrow were collected from each mouse, and NeuN-positive neuronal nuclei were isolated from the cerebral cortex by Percoll density-gradient centrifugation and sorted by FACS. Sperm was collected from two C57BL/6JJcl males at ∼14 weeks by swim-up, treated to remove somatic cells and lysed following Yin et al.^57^ with modifications. Genomic DNA was extracted with phenol–chloroform as described^6^. For native long-read sequencing (hereafter, the C57BL/6JJcl data), high-molecular-weight DNA was extracted from bone-marrow cells of one young male B6J mouse (52–57 days) with the Monarch HMW DNA Extraction Kit for Tissue (New England Biolabs) and prepared with the Ultra-Long DNA Sequencing Kit (SQK-ULK114, Oxford Nanopore Technologies (ONT)). Animal sources, dissection, sperm and nuclei preparation and DNA extraction are detailed in Supplementary Methods S1. All animal experiments were approved by the Animal Experiment Ethics Committee of the Institute for Quantitative Biosciences, The University of Tokyo (approval number A2023IQB003).

### Long-read data

#### Sequencing

The C57BL/6JJcl library was sequenced on PromethION R10.4.1 flow cells and basecalled with dorado 1.3.2 (SUP v5.2.0 with the 5mCG_5hmCG v2 modified-base model). For Cas9-targeted native sequencing of C57BL/6NJcl, small-intestine DNA of one young mouse was cut with Cas9 ribonucleoprotein and two crRNAs cutting upstream of the enhancer region (−3,570 and −3,784); cut ends were ligated to sequencing adapters (SQK-LSK114), sequenced on a MinION R10.4.1 flow cell and basecalled with dorado 1.3.0 (SUP v5.2.0, no modified-base model) (crRNAs, library preparation and basecalling models, Supplementary Methods S2).

#### Public data

To test whether the arrays found in the C57BL/6JJcl data are reproduced in independent C57BL/6 colonies, we used the two other C57BL/6 long-read datasets that span several rDNA units per read: C57BL/6J (Rodriguez-Algarra 2022), embryonic fibroblasts (MEF) from a C57BL/6J embryo (PRJNA733656; re-basecalled from the original R9.4.1 signal with 5mCG calling)^3^, and C57BL/6J (Liu 2024), haploid ES cells derived from C57BL/6 (mhaESC, Liu et al.^19^; SRR28591917; no base qualities, used for structure and SNP typing only; a C57BL/6J line that separated from the Jackson Laboratory colony before the *Nnt* deletion arose (Supplementary Figure S31)). Enhancer arrays of other strains were measured in PacBio HiFi reads, whose per-read accuracy resolves single E units (PRJNA1250604, Ren et al.^58^; MSM/Ms, DRR321187); variable-region structures and array ends of further strains and of four other *Mus* species were taken from public HiFi, CLR and ONT reads (Supplementary Methods S2). BALB/c co-occurrence and array markers were taken from testis ONT reads (PRJNA1418905). For L-copy methylation during development, we used bisulfite data of C57BL/6 sperm (RRBS, Holland et al.^10^; GSE72610), MII oocytes (low-input WGBS, Wang et al.^32^) and blastocysts, epiblasts, embryos, limbs and adult liver, including *Dnmt3b*−/− embryos (RRBS, Auclair et al.^33^). For the parent of origin, we used nanopore data of E14.5 placenta from reciprocal crosses between C57BL/6 and CAST/EiJ and from the two parental strains (PRJEB27157)^34^ (Supplementary Methods S11). Run identifiers are listed in Supplementary Table S1.

#### Reference and read selection

All reads were analyzed against one 42,047-bp mouse rDNA unit (Consensus 2 of Kim et al.^59^) rotated so that position 1 lies in the intergenic spacer (IGS). All positions in this paper are given relative to the transcription start site (TSS = 0; upstream negative, downstream positive), so that the unit spans −27,766 to +14,280, the 47S transcribed region 0 to +12,938 and −104 corresponds to BK000964.3 45,203. rDNA reads were reads of at least 20 kb that aligned to the rDNA unit at least twice and to which at least one of four rDNA probe segments aligned; the same selection was applied to all three C57BL/6 datasets (Supplementary Methods S3).

### Copy segmentation and structure

#### Segmentation and audit

Each read was cut into copies at the unit boundary by pairing the alignments of two anchor segments of the unit, in 28S and at the 28S 3′ end–3′ETS. Every read was then inspected as a dotplot (300-bp read fragments aligned to the unit, as in Hori et al.^6^), and the automatic boundaries were accepted or corrected by hand. In the audit each copy was labeled complete, truncated at a read end, partial or boundary copy (rDNA followed by non-rDNA sequence), and its A-element number and any deletion were recorded. Reads of poor quality, recognized in the audit by scattered fragment alignments, were excluded from SNP calling and typing but kept for structure calls. The audited C57BL/6JJcl set comprised 1,251 reads and 2,947 copies (anchors, automatic flags and transfer of the audit between basecalls, Supplementary Methods S4).

#### Structure subtypes and deletions

Structure subtypes describe the VR-core (−13,552 to −3,180) by the order of its elements, named after Kim et al.^59^ (A, B, B-ins, C, D), read from element probes aligned to each complete copy and confirmed against subtype reference sequences. Deletions were scored only on complete copies, because a copy truncated by the read end cannot be told from an internal deletion by length; they were found in the audit and by a scan for large reference gaps, confirmed by dotplot and grouped by their reference start and end (Supplementary Methods S5).

#### Enhancer arrays

The enhancer-repeat array was measured on each copy as the sequence between two 250-bp anchors that flank the E-repeat array of the reference directly (−3,444 to −3,194 and −213 to +37; the reference array is 2,981 bp, 22 units including a partial last unit), so that insertions or deletions in the neighboring spacer do not affect it. E units were counted by iterative alignment of the 160-bp E consensus^59^ in HiFi and re-basecalled ONT reads. The −104 base was read by local alignment of its reference context. Enhancer types were defined per strain by E-unit number only and numbered short to long; where the −104 base was needed it is written as type·base (e.g. III·A). The enhancer array lies inside the region excluded from SNP typing, so enhancer length and SNP type are non-overlapping read-outs (quality gate, length control and sequence comparison, Supplementary Methods S6).

#### Array ends

A boundary copy is an rDNA copy whose read continues into ≥5 kb of non-rDNA sequence. Its direction (UP, flank upstream of the IGS start; DOWN, downstream) came from its position on the read, and its junction was located on the unit in 1-kb windows. Ends were grouped by direction, junction position and flank class, and each group was checked by dotplot; an end type required ≥2 reads, or a single read with long continuous rDNA and flank, because a chimeric read cannot otherwise be excluded. Flanks that mapped uniquely to the middle of a chromosome arm in the assemblies of Francis et al.^21^ were treated as chimeras. Flanks were annotated for the DOWN-junction element and for major (γ) satellite orientation, called on the rDNA sense strand with strand-specific major-satellite motifs^23^. Ultra-long nanopore reads of C57BL/6J × CAST/EiJ F1 cells (ENA PRJEB47108)^21^ were used to follow array ends into the adjacent satellite (thresholds, satellite calls and F1 alignment, Supplementary Methods S7).

### SNP typing

#### Allele matrix and types

Each dataset was typed separately with its own SNPs, and no positions, blocks or type definitions were transferred between datasets. Each copy was aligned to the unit and scored as reference, alternative or missing at every single-base substitution with an alternative-allele frequency of 10–90% among all copies, outside the VR-core and enhancer repeats (−13,552 to −234); positions were chosen by allele frequency rather than by a genotype caller, because a diploid model cannot represent allele frequencies in a pool of ∼250 copies. On a panel of clean copies, positions were clustered by the correlation of their alleles across copies (|r| = 0.70), clusters resting on ≥5 independent loci were kept as blocks, block patterns seen on ≥10 fully scored copies became the types, and every copy was assigned to the single type consistent with its scored blocks (otherwise left unassigned). The recombinant type H, the split of M into M1 and M2 and manual review are described in Supplementary Methods S8.

#### Labels and co-occurrence

Types were named in C57BL/6JJcl; a type in another dataset received the C57BL/6JJcl name whose mean allele profile it matched best (similarity ≥0.85), and the match never fed back into any call. Co-occurrence was scored as adjacent copy pairs on one read with both copies typed.

### DNA methylation

#### Native reads

For each copy, methylation was the fraction of CpG calls from 500 bp upstream of the TSS to the end of 28S (promoter + coding region; −500 to +12,938) with a 5mC probability ≥0.8, the threshold used by Hori et al.^6^; 5hmC calls were not used. A copy with >25% methylated CpGs is called methylated (the same threshold as for active copies, used throughout). Molecule-level analyses used intact, non-sparse copies with ≥759 CpG calls in this window (5th percentile of complete typed copies). Cas9 copies were classified by enhancer-window length and the −104 base and scored in the same way. Methylation was compared only within a sample, because tissue, platform and basecalling model differ between datasets. Mean methylation over the coding region agreed closely with that over the promoter and enhancer region (Supplementary Figure S34). Promoter-less copies (16–17-kb and 18–19-kb deletion copies, all in the M2 array) were compared with the intact M2 copies of the same molecule over the part of the coding region that the deletion copy retains, with one pair per molecule (Wilcoxon signed-rank test; Supplementary Figure S15) (Supplementary Methods S9).

#### Public bisulfite data

Reads were trimmed with Trim Galore and aligned with Bismark to the rDNA unit. L copies were identified in short reads by the two L-specific alleles +6,872 A and +7,570 A, which are not affected by bisulfite conversion; reads covering either position were classed as L or other (Supplementary Methods S10).

#### EM-seq amplicons

Genomic DNA was mixed with CpG-methylated pUC19 and unmethylated lambda control DNA, converted with the NEBNext Enzymatic Methyl-seq kit and amplified with KOD -Multi & Epi- (Toyobo) using strand-specific primers that carry an ONT barcode at their 5′ end (Supplementary Table S2): a 2-kb Watson amplicon (+61 to +2,392; TSS–5′ETS), a 7-kb Crick amplicon (−289 to +6,562; promoter–18S) and a Crick enhancer-array amplicon (−3,825 to +35). Products were sequenced on MinION R10.4.1 flow cells and aligned with Bismark; reads from the expected strand and length window with ≥90% conversion of non-CpG cytosines were kept. Conversion (lambda) and protection (pUC19) were checked for every sample, and age contrasts were made within one tissue and run. The 2-kb and 7-kb amplicons detected the same methylation differences (Supplementary Figure S35). Enhancer-array reads were assigned to enhancer classes by enhancer-window length and the −104 base and compared on the 10 promoter CpGs common to all classes; class proportions were not compared, because amplification favors shorter products (Supplementary Methods S12).

#### SNP types of EM-seq amplicon reads

Amplicon reads were assigned to SNP types by agreement with the allele profiles of the SNP types at the markers inside the amplicon that are readable on its library strand (Supplementary Table S3). Reads of the amplicon spanning the enhancer array were assigned to SNP types through their enhancer class (E-unit number and −104 base), using the correspondence between enhancer classes and SNP types in native reads (Figure 2b; thresholds and profiles, Supplementary Methods S8 and S12).

### Droplet digital PCR (ddPCR)

rDNA copy number was measured by droplet digital PCR (ddPCR) on a QX200 system (Bio-Rad) with the 28S assay of Xu et al.^60^ (sequences as in Potapova et al.^61^; Supplementary Table S2) and the TaqMan Copy Number Reference Assay, Mouse, Tfrc (Thermo Fisher 4458366) as the reference. Genomic DNA was first digested with HaeIII and DraI (Takara) in M buffer at 37 °C (1–3 h, by input), and the two assays were run in separate wells (ddPCR Supermix for Probes, no dUTP, Bio-Rad 1863024; 20 µl), with the template for the 28S assay diluted 40-fold relative to that for Tfrc (∼0.4 ng vs ∼16 ng). The cycling conditions were 95 °C for 10 min; 60 cycles of 96 °C 30 s and 57 °C (28S) or 60 °C (Tfrc) 56 s, ramp 2 °C/s; 98 °C 10 min; 4 °C. Copies per diploid genome were calculated as 2 × 40 × [28S]/[Tfrc]; fifteen samples were measured two or three times in separate runs to estimate technical variation.

### RNA sequencing

Total RNA was extracted from the small intestine of each of the six B6N mice with TRIzol Reagent (Thermo Fisher) after homogenization with beads under cooling, followed by chloroform extraction, and made into libraries in house without rRNA depletion or poly(A) selection, so that rRNA and pre-rRNA reads were retained (xGen RNA Library Prep, IDT 10009866; xGen UDI primers, IDT 10005344), and sequenced by Novogene on an Illumina NovaSeq X Plus (150-bp paired-end). Reads were aligned to a genome with the rDNA locus masked plus one rDNA unit; 71–80% of reads mapped to rDNA. To measure the copy share of each SNP type in the same mice, a 13,348-bp non-converted PCR amplicon (−247 to +13,101, promoter to 3′ETS; primers in Supplementary Table S2) from the same small-intestine DNA was sequenced on ONT.

### Data analysis and statistics

All analyses used in-house Python scripts (Python 3.12; numpy 2.5.0, pandas 2.3.3, scipy 1.18.0, pysam 0.24.0, parasail 1.3.4, matplotlib 3.11.0, umap-learn 0.5.12) together with dorado 0.9.0, 0.9.1, 1.1.1, 1.3.0 and 1.3.2, minimap2 2.30–2.31, samtools and bcftools 1.23.1, medaka 2.2.2, Bismark 0.25.1 with Bowtie2 2.5.5, Trim Galore 2.2.0 and bwa 0.7.19.

Copy-level comparisons within one animal treat the molecule as the unit. Concordance within a molecule was the Spearman correlation between each copy and the mean of the other copies on the same read (leave-one-out). For molecules carrying both H and L copies, the mean |H − L| difference was compared with 20,000 resamples of H and L copies drawn from different molecules; P is the fraction of resamples with a difference no larger than the observed one. Methylation by SNP type is shown as median and interquartile range without between-type tests. For age comparisons, the mouse was the unit (3–5 young and 3–8 old mice per strain and tissue; numbers in the figure legends), and groups were compared with Welch’s t-test on the logit of the per-mouse percentage of methylated reads (Figure 5b), on the per-mouse mean read methylation (Figures 5c and 6c; mice with <5 reads of a type excluded) and on raw copy numbers (ddPCR); for 3 versus 3 mice the two-sided Mann–Whitney U test, whose smallest attainable P is then 0.10, is given for reference. Models with reads as observations (quasi-binomial GLM, mixed models) were not used because their mouse-level variance collapsed to zero. Mouse-level associations use Spearman’s ρ. Positional comparisons within the L+H array (Figure 4i, j) and array-end comparisons (Supplementary Figure S19) used two-sided Mann–Whitney U tests with molecules as observations; in the public bisulfite data (Supplementary Figure S21), read counts of L and other copies were compared with Fisher’s exact test per sample, and in the sperm RRBS data the per-mouse percentages were compared with the paired Wilcoxon signed-rank test (15 mice); distance–difference trends (Supplementary Figure S16) used the intraclass correlation and the Theil–Sen slope with molecule-level bootstrap 95% CIs. Predictors of per-copy methylation were compared by leave-one-molecule-out cross-validation (R²), with molecule-level bootstrap 95% CIs; the variance was partitioned into between-array, between-molecule and within-molecule sums of squares. Transcription per active copy was estimated with a hierarchical Bayesian model^62^ fitted with PyMC^63^, and the variation between SNP types was partitioned by Bayesian R²^64^ (Supplementary Methods S13).

## Use of AI tools

A large language model (Claude, Anthropic; earlier Claude models, mainly Claude Sonnet, from May 2026 and Claude Opus 5.5 from its release in September 2026 until submission, used through the command-line tool Claude Code) was used for two purposes. (i) Data analysis: under the authors’ direction it wrote and ran analysis scripts (read selection, copy segmentation, SNP typing, methylation summaries, statistics and plotting). Every step was recorded together with its script and output, and the authors checked the results against the data, including visual review of the dotplots used to define copy structures and array ends. (ii) Text: it translated the authors’ drafts into English and edited the language. The study design, experiments, interpretation and conclusions are the authors’ own; the authors reviewed all code output and text and take full responsibility for the content. No generative AI was used to create or alter images; all figures were drawn from the data by code.

## Author contributions

Y.X. and Y.H. designed the study. Y.X. performed the experiments; H.S. and K.S. assisted with part of them. Y.X. analyzed the data and prepared the figures. Y.X. and Y.H. interpreted the results. T.K. and Y.H. acquired funding. T.K. supervised the project. Y.X. and Y.H. wrote the original draft. Y.X., Y.H. and T.K. reviewed and edited the manuscript. All authors approved the final manuscript.

## Data availability

Sequencing data generated in this study are available in the NCBI Sequence Read Archive under BioProject PRJNA1575465, except the ultra-long nanopore reads of C57BL/6JJcl, which are available in the DDBJ under BioProject PRJDB40257; both are released on publication. Public datasets are listed in Supplementary Table S1.

## Code availability

The analysis scripts are available at https://github.com/MNHKL5000/mouse-rdna-arrays and the large intermediate files at https://doi.org/10.5281/zenodo.25041611, both released on publication.

