## Supplementary material for "Ribosomal DNA arrays define genetic and epigenetic states of their copies in mice": Xie_Supplementary_Figures_20261214.pdf

Xie et al., rDNA arrays of inbred mice. Positions are given relative to the transcription start site (TSS; position 27,767 of the reference unit of Rodriguez-Algarra et al.[3]). C57BL/6JJcl, C57BL/6NJcl and BALB/cAJcl are our own mice; other datasets are named after their source (author and year). Young, 8 weeks; old, 2 years.

Supplementary figures are numbered in the order of their first citation in the manuscript.

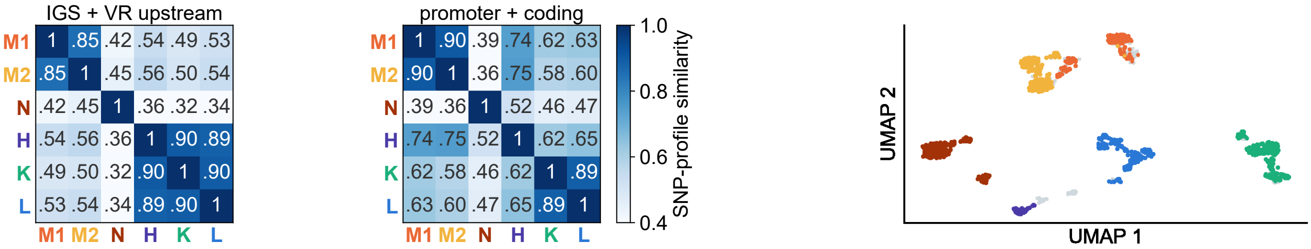


**Supplementary Fig. S1 | Similarity of SNP types in C57BL/6JJcl.** SNP-profile similarity between types, computed on the IGS backbone (left) and on the promoter + coding region (middle), and UMAP of the raw allele matrix of all copies, colored by SNP type (right).

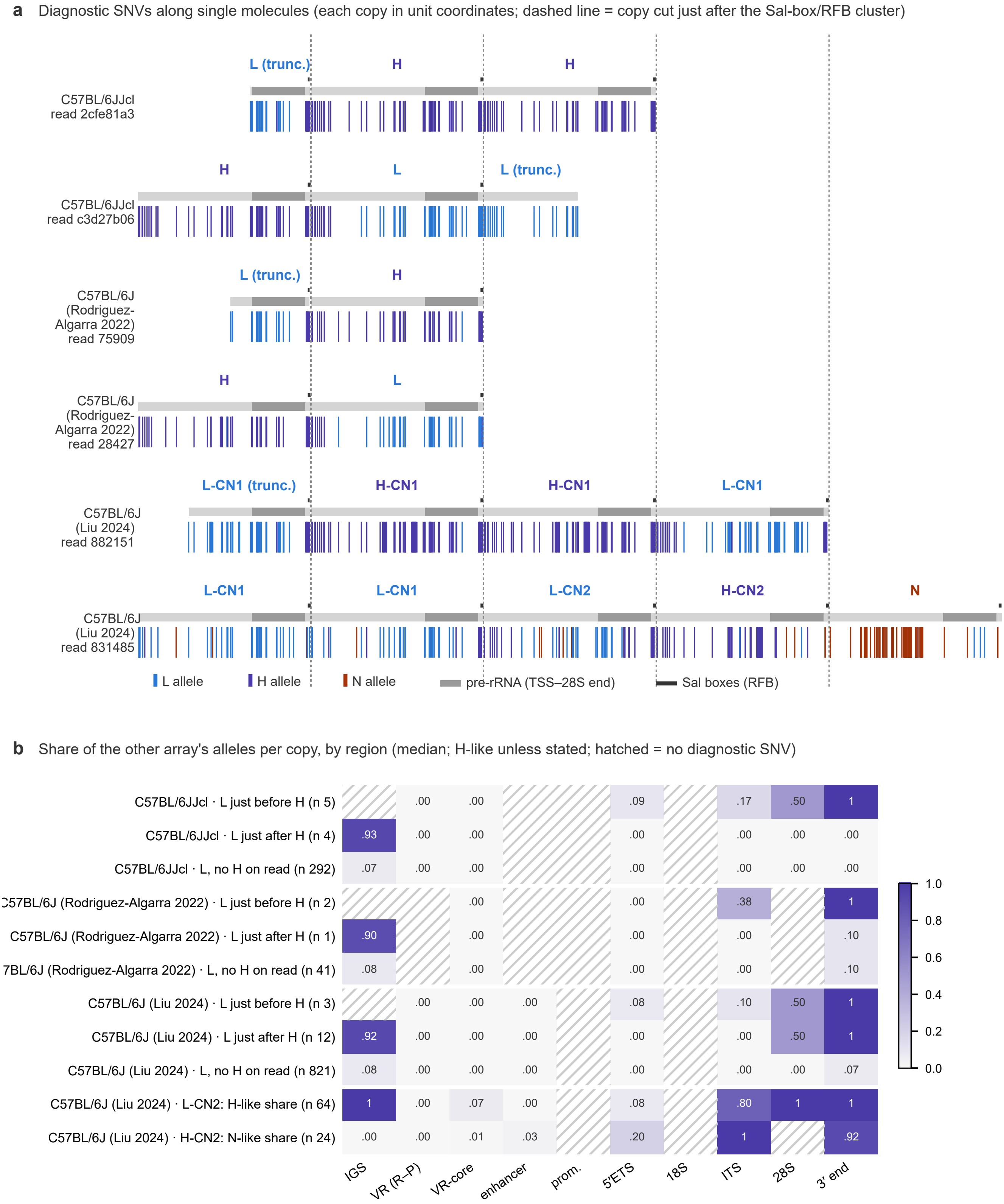


**Supplementary Fig. S2 | Sequence switches between arrays on single molecules.** **a**, Diagnostic SNVs along single molecules of C57BL/6JJcl, C57BL/6J (Rodriguez-Algarra 2022) and C57BL/6J (Liu 2024). Each copy is drawn in unit coordinates, with the copy boundary (dashed line) placed just downstream of the Sal-box cluster (replication fork barrier, RFB; black bar). Gray bars, copy span (dark gray, pre-rRNA region from the TSS to the end of 28S); ticks, SNVs at which the L, H (and N) allele frequencies differ by $\geq 0.6$, colored by the array whose allele the copy carries; copy types are given above each copy (trunc., truncated copy). **b**, Median share of the other array’s alleles per copy in each unit region (IGS, VR upstream part R–P, VR-core, enhancer, promoter, 5′ETS, 18S, ITS, 28S, 3′ end), for L copies immediately upstream of H, immediately downstream of H or on reads without H, and for the C57BL/6J (Liu 2024) junction copy classes L-CN2 (H-like share) and H-CN2 (N-like share). n, copies; hatched, no diagnostic SNV in that region.

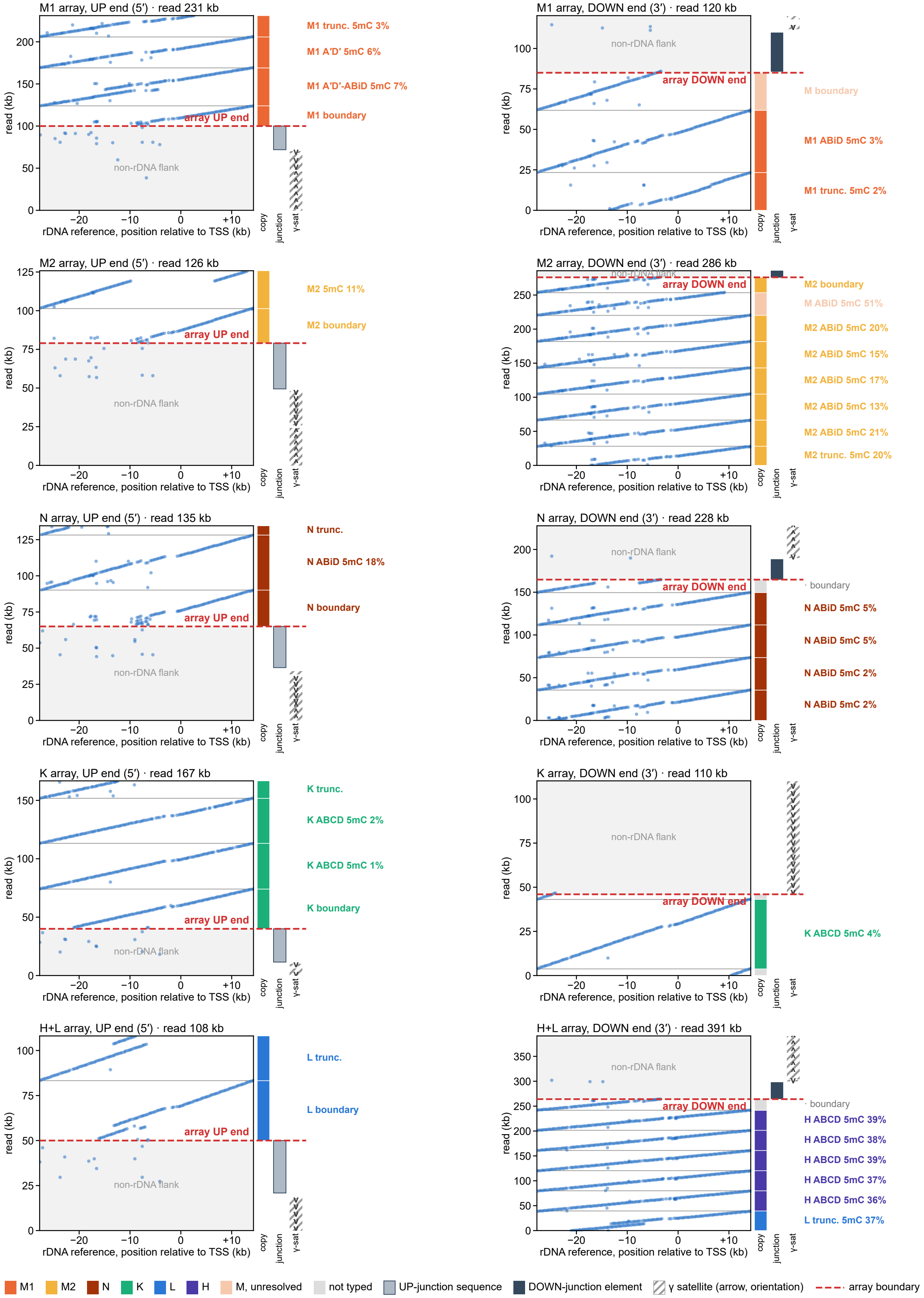


**Supplementary Fig. S3 | One representative molecule per array end.** Annotated dot plots (300-bp read fragments aligned to the rDNA unit) of C57BL/6JJcl reads that run from rDNA into flanking sequence, one for each accepted array end. Tracks mark the SNP type of each copy, the UP-junction sequence (identified by alignment to a 30-kb reference, so at most 30 kb is marked), the DOWN-junction element and the γ satellite (hatched; chevrons, orientation); dashed line, array end. Colors as in Fig. 1e.

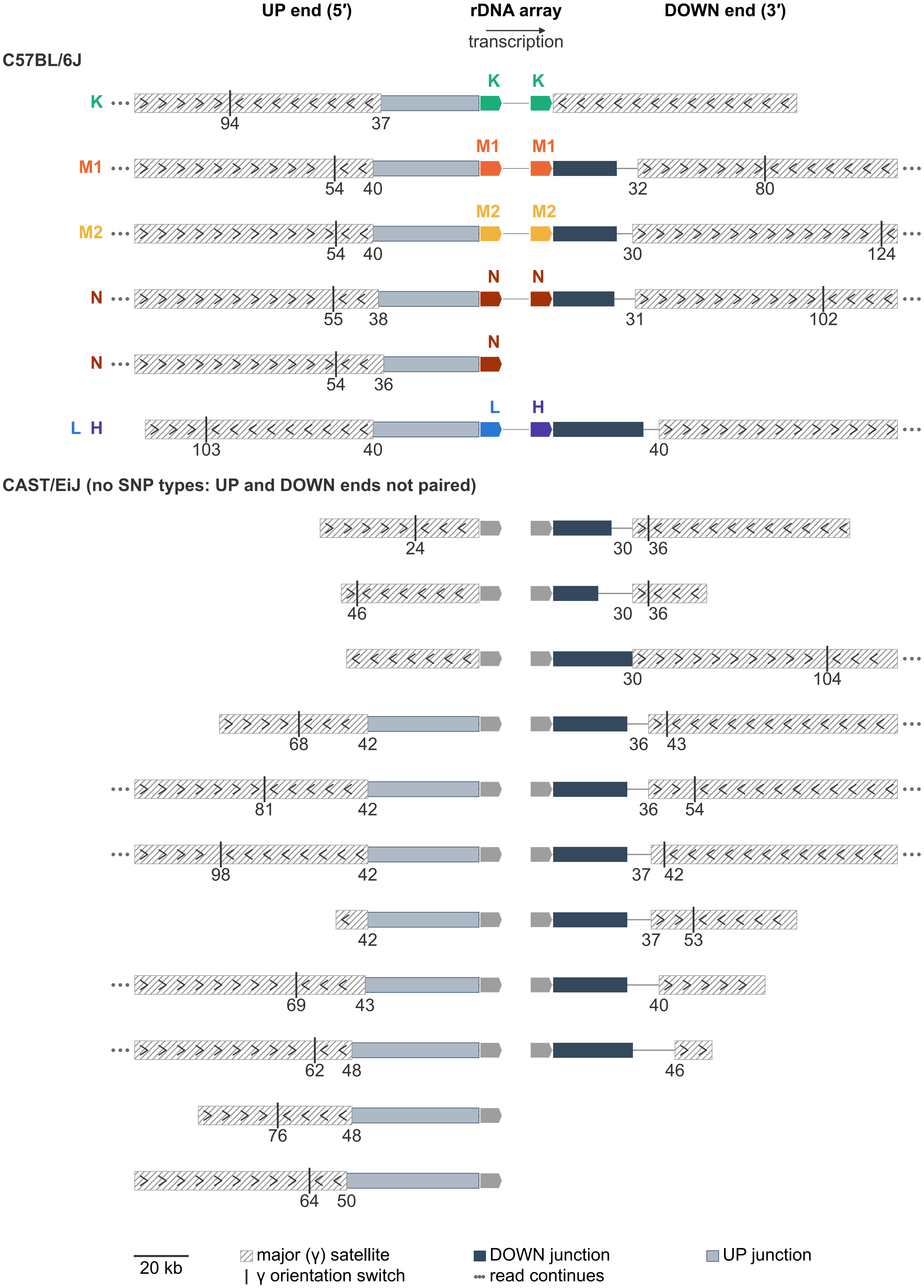


**Supplementary Fig. S4 | Array ends in C57BL/6J × CAST/EiJ F1 ES cells.** Public ONT reads (Francis et al.[21]), drawn as in Fig. 1e. C57BL/6J ends are named by the SNP type of the copies next to them; CAST/EiJ copies have no SNP types, so the CAST/EiJ UP and DOWN ends are not paired. Ends seen in one read only are not shown. Numbers, distance from the junction (kb).

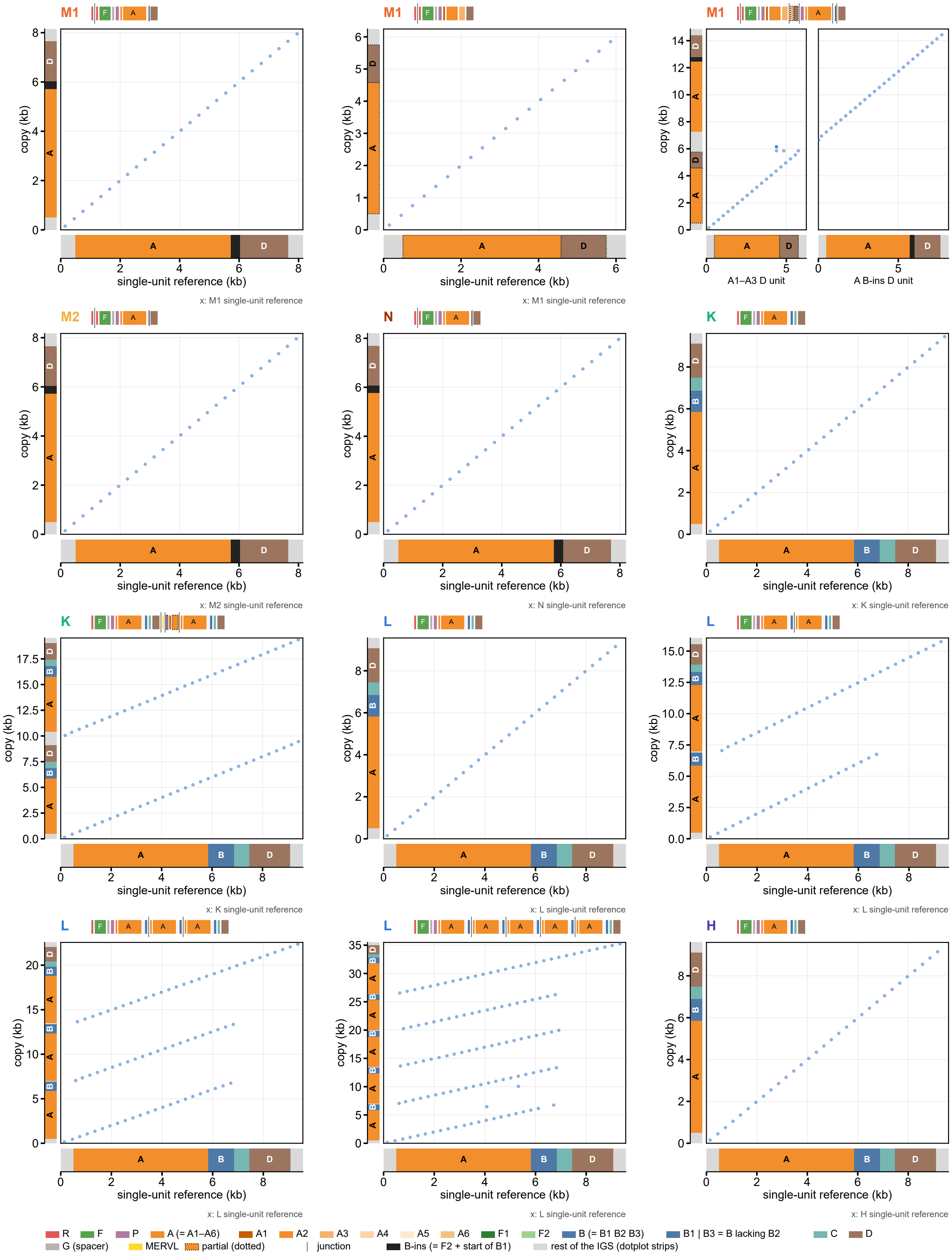



**Supplementary Fig. S5 | VR-core (A to D) of the IGS structures of each SNP type.** Dot plots of one representative copy for each SNP type × structure subtype against the consensus of that group (x, reference; y, copy), with the VR-core elements annotated below the x axis and beside the y axis (dotted outline, partial element, as in Fig. 2a). Only the VR-core is plotted. Above each panel, the SNP type and the whole variable region of the copy (R to D), drawn as in Fig. 2a (element key at the bottom; gray, rest of the IGS in the strips). Copy numbers are given in Fig. 2a.

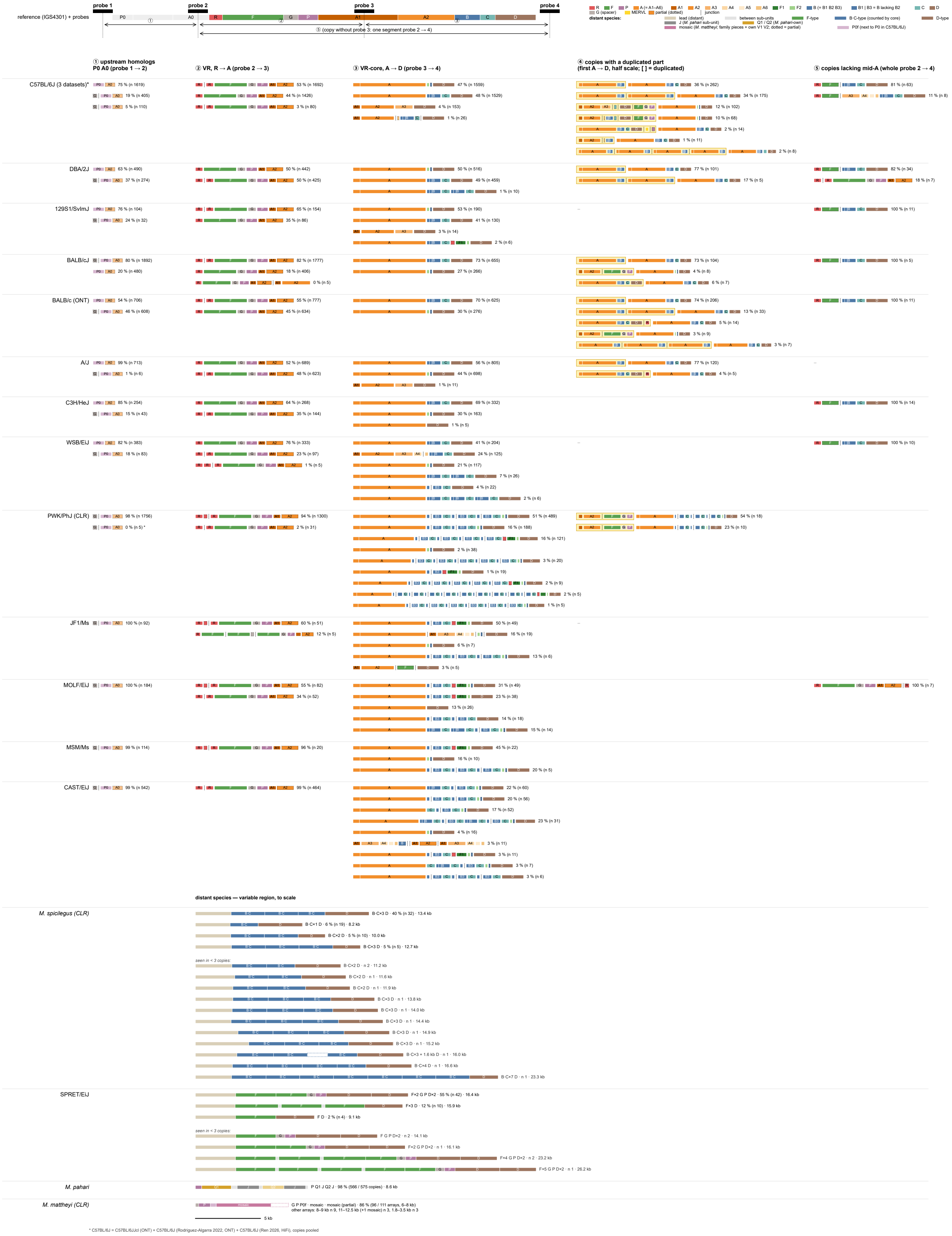



**Supplementary Fig. S6 | Variable-region structures in all strains and in four other *Mus* species.** Top, the reference unit (IGS4301) with the four probes that divide each copy into segments (kb from the TSS: 1, −22.77 to −21.97; 2, −18.87 to −18.07; 3, inside A, −12.07 to −11.27; 4, after D, −4.47 to −3.67). Columns: ①, P0 and A0 (probe 1 → 2); ②, R to A (2 → 3); ③, VR-core, A to D (3 → 4); ④, copies in which probe 3 recurs before probe 4 within one IGS, drawn from the first A to D at half scale (duplicated part in brackets); ⑤, copies lacking the middle of A (2 → 4; copies in which probe 3 was missed by read errors excluded). Elements as in Fig. 2a. Each structure is the consensus of its segments; *, structure seen on one read. Structures in ≥ 5 segments are shown, with their share within strain and column (read-length corrected; Supplementary Methods S14) and n, segments; –, none. C57BL/6J pools C57BL/6JJcl, C57BL/6J (Rodriguez-Algarra 2022) and C57BL/6J (Ren 2026). Bottom, four other *Mus* species, drawn to scale and typed with probes from each species’ own unit (no probe-3 sequence); sub-units are named after their closest C57BL/6J counterpart (Supplementary Fig. S11). *M. spicilegus* (CLR) and SPRET/EiJ (HiFi): structures in ≥ 3 copies (share, n, length), then rarer ones, each from one read; *M. spicilegus* B·C-type sub-units were counted by their conserved core (dotted, partial). *M. pahari* (HiFi + ONT): 566 of 575 complete copies carry the same structure (J, *M. pahari* sub-unit; Q1 and Q2, *M. pahari*-specific sequence). *M. mattheyi* (CLR): a ~4.2-kb mosaic unit (short pieces of the family and own sequence) follows G, P and P0f (next to P0 in C57BL/6J); 96 of 111 arrays are 6–8 kb long.

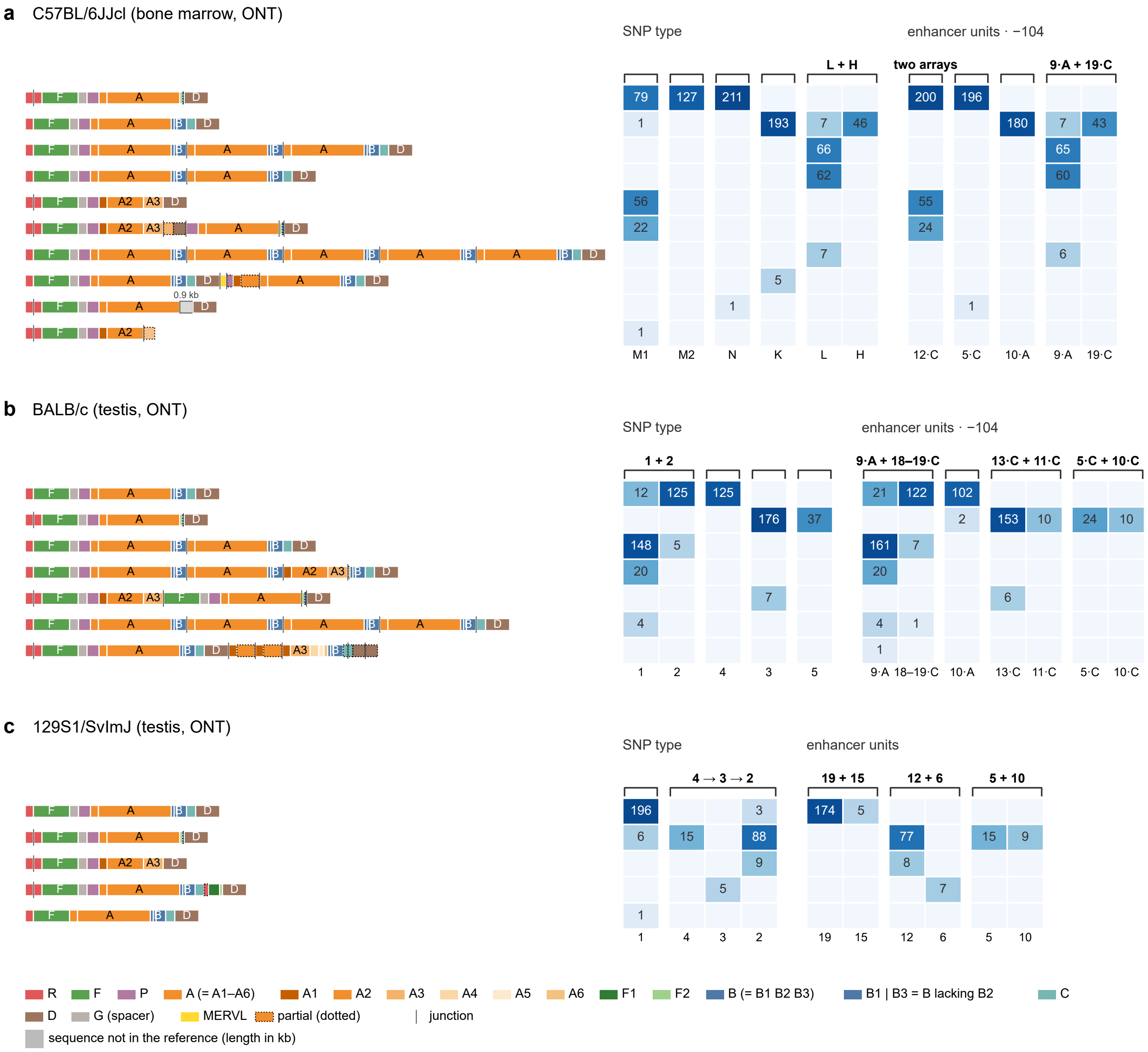


**Supplementary Fig. S7 | The variable-region structure follows the array, whether arrays are defined by SNPs or by enhancer class.** C57BL/6JJcl (**a**, bone marrow), BALB/c (**b**, testis) and 129S1/SvImJ (**c**, testis), ONT. rDNA copies are counted by whole variable-region (VR) structure (rows) and, for the same copies, by SNP type (left; called with each strain’s own SNPs, so the SNP types of other strains are numbered) and by enhancer class (right; number of enhancer-repeat units, with the −104 base where it varies; classes one unit apart, the length resolution of ONT, are counted together; classes seen once are not shown). Copies without an enhancer measurement are counted on the left only. Brackets join the classes that form one array, based on their co-occurrence on molecules (SNP types, Fig. 1d and Supplementary Fig. S10; enhancer classes, Fig. 3c). In a, 12·C is carried by two arrays, M1 and M2; in c, SNP types 4, 3 and 2 form one array, with type 3 as the junction copy between types 4 and 2 (Supplementary Fig. S10). Structures are drawn to scale from R to D with the elements of Fig. 2a (key at the bottom; Methods): vertical bar, junction between tandem units; dotted outline, partial element; gray box, sequence not in the reference unit, with its length. All structures are shown, including those seen once.

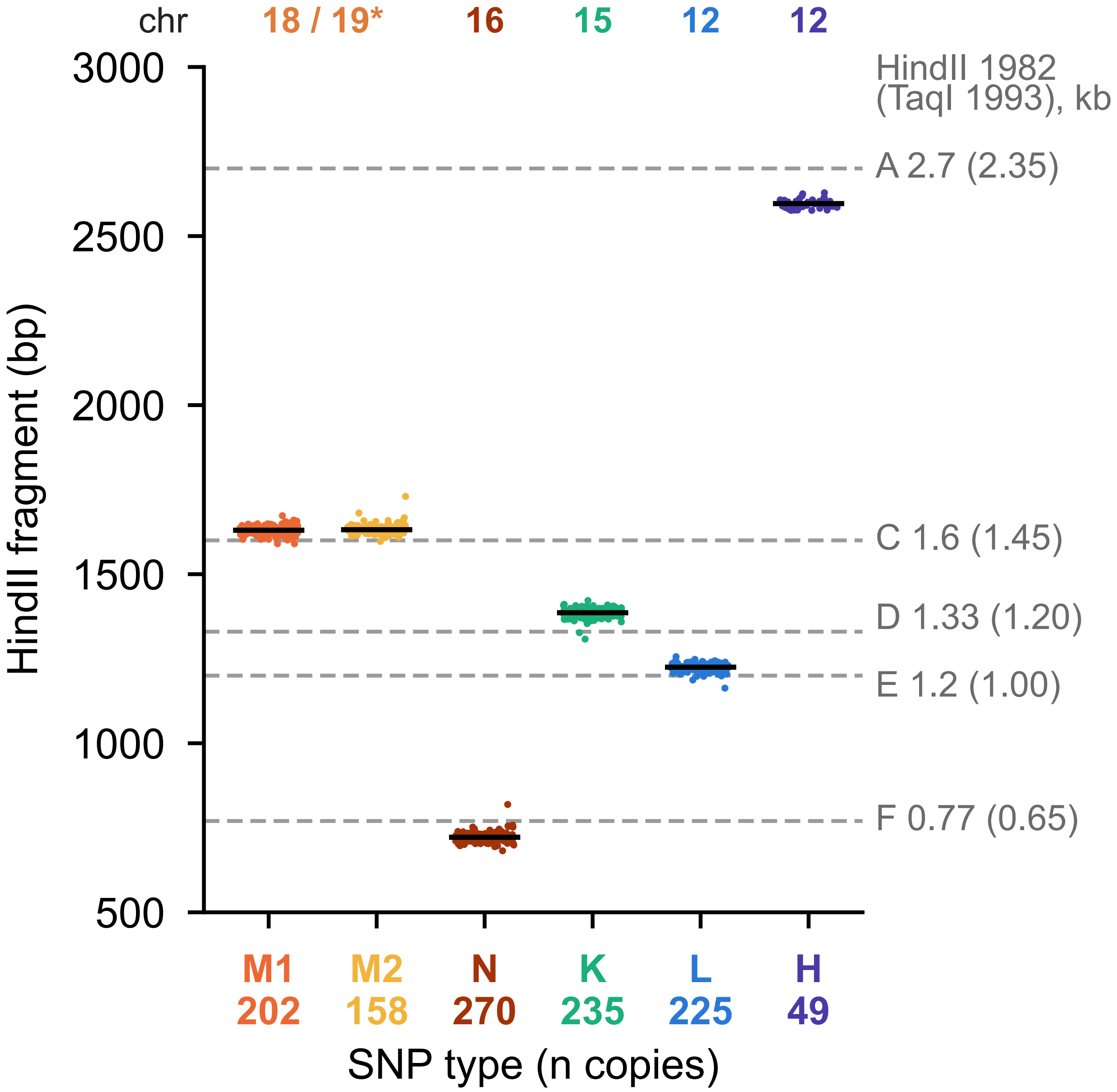


**Supplementary Fig. S8 | Enhancer-region HindII fragments per SNP type.** In silico HindII fragment spanning the enhancer array for each intact C57BL/6JJcl copy, by SNP type (n copies below); bars, medians. Dashed lines, Southern blot band sizes reported for C57BL/6J by Arnheim et al.[26] (HindII; A, 2.7; C, 1.6; D, 1.33; E, 1.2; F, 0.77 kb); in parentheses, the C57BL/6J TaqI bands of Johnson et al.[27] (2.35, 1.45, 1.20, 1.00 and 0.65 kb; in the reference unit, TaqI and HindII cut at the same two sites flanking the enhancer array). Top, the chromosome assigned to each class by genetic mapping in those studies: H and L, chromosome 12 (Arnheim et al.[26]; Johnson et al.[27]); K, chromosome 15, and N, chromosome 16 (Johnson et al.[27]); M (not mapped; *), chromosomes 18 and 19 by elimination, with M1 and M2 not distinguished. The chromosomes 11 and 18 in the title of Johnson et al.[27] refer to CAST/Ei arrays; in C57BL/6J, only chromosomes 12, 15 and 16 were mapped.

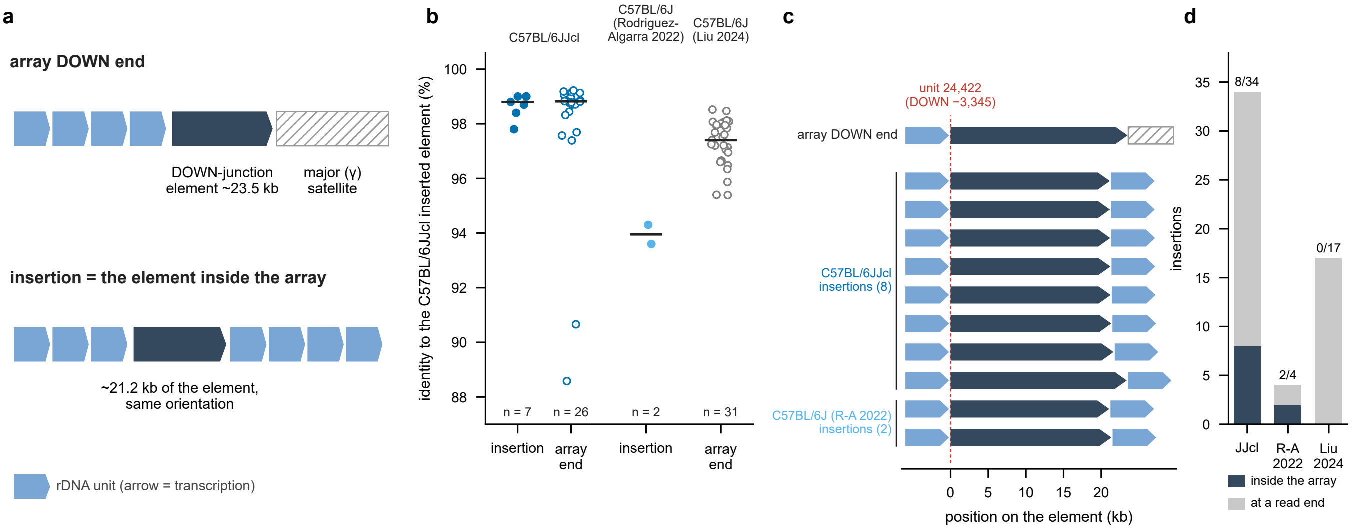



**Supplementary Fig. S9 | Large non-rDNA insertions inside rDNA arrays are interstitial copies of the DOWN-junction element.** **a**, At most array DOWN ends, the last rDNA unit is followed by the ~23.5-kb DOWN-junction element and then by major (γ) satellite (Fig. 1e). A large non-rDNA insertion (hereafter, insertion) is a copy of the same element between rDNA units inside an array. **b**, Identity to the C57BL/6JJcl inserted element (copies with ≥ 5 kb of the element aligned) for insertions inside arrays (filled) and for the element at array DOWN ends (open); line, median. **c**, Each insertion inside an array, drawn along its read in the direction of rDNA transcription, with an array DOWN end for comparison; in all 51 copies the element is joined at the same unit position (DOWN −3,345). **d**, Number of insertions per dataset inside the array (rDNA on both sides) or at a read end, with the SNP type of the neighboring copies.

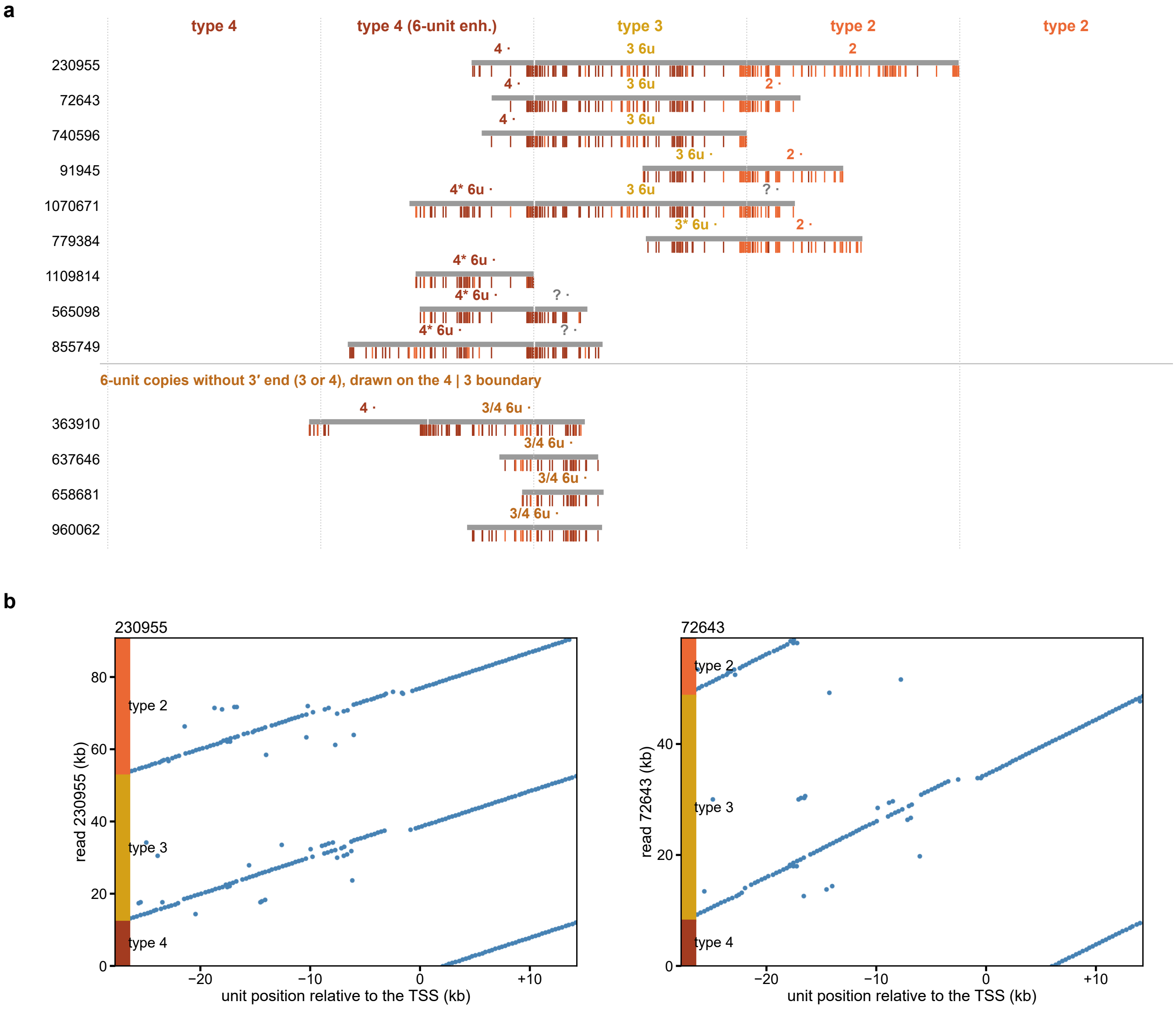



**Supplementary Fig. S10 | Molecules spanning the type-4 → type-2 junction in 129S1/SvImJ. a**, Molecules of 129S1/SvImJ (testis, ONT) in rDNA-forward orientation, with each copy drawn in unit coordinates; ticks, the allele of the copy at the 116 positions at which types 2 and 4 differ (brown, type 4; orange, type 2). The order on every molecule is 5/10-unit type 4 → 6-unit type 4 → type 3 → type 2. The 6-unit copies share their alleles over 7–34 kb, where they differ from the 5/10-unit type-4 copies (~100 positions, concentrated in B–C, 18.7–21.7 kb); downstream of 28S (40.7–42 kb) they carry type-4 alleles (6-unit type 4) or type-2 alleles (type 3). Copies whose 3′ end is not covered (3/4) are drawn on the 4 | 3 boundary. Labels: ·, partial copy; 6u, 6-unit enhancer; ?, not typed; gray, copy with alignment identity < 0.6. **b**, Dot plots (300-bp fragments) of reads 230955 and 72643.

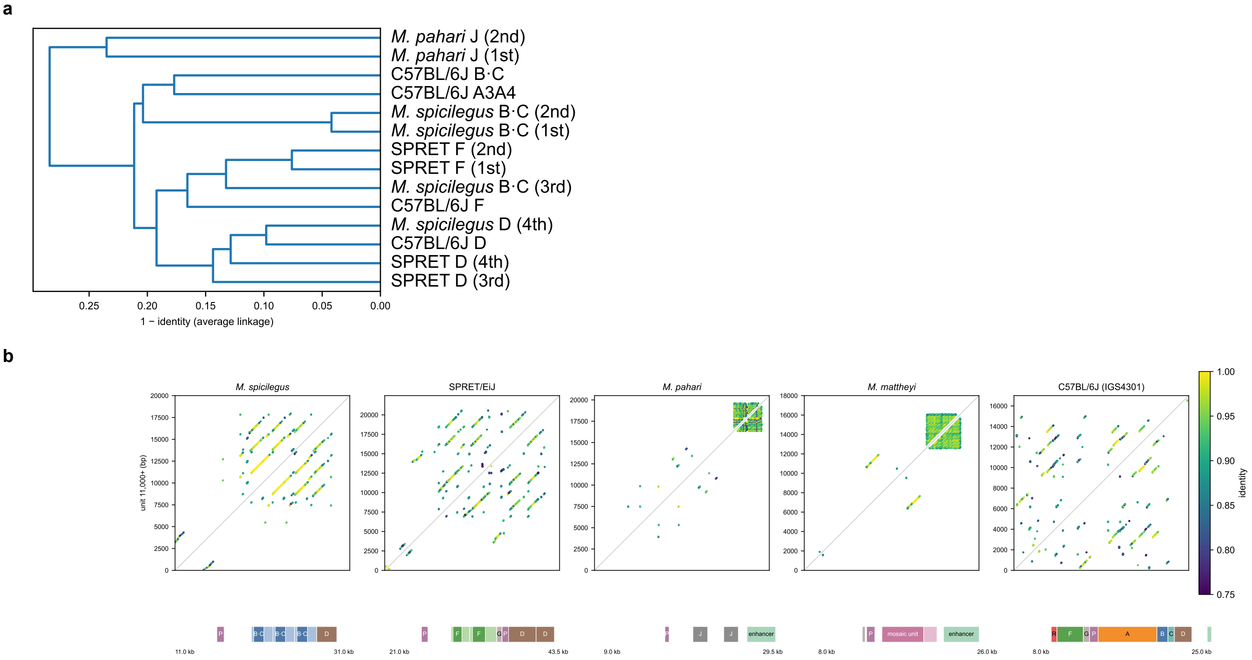


**Supplementary Fig. S11 | The variable regions of four other *Mus* species are built from the same family of sub-units. a**, Tree of the tandem sub-units of *M. pahari*, *M. spicilegus*, SPRET/EiJ and C57BL/6J (distance, 1 − pairwise identity; average linkage); 1st, 2nd, …, position of the sub-unit in the variable region. The 3rd *M. spicilegus* sub-unit is about equally close to C57BL/6J B·C (identity 0.84) and F (0.83; C57BL/6J F vs B·C, 0.77) and is named B·C because of its position after P. *M. mattheyi* carries no full-length sub-units (mosaic unit, b) and is not included in the tree. **b**, Self-alignment of the IGS of each species (200-bp fragments; off-diagonal hits with identity $\geq 0.75$; axes, position on the species’ own unit) and of C57BL/6J (IGS4301) for comparison. In C57BL/6J, F, the 3′ part of A (A3), B·C and D are copies of a single ~2.35-kb sub-unit (B·C·D5′ vs F, 76–80 % identity; vs A3, 82–95 %), written A (B C)×n D (Supplementary Fig. S6, column ③). Bars below, elements defined from each species’ own sequence: F and B·C, tandem sub-units named after their closest C57BL/6J counterpart and their position (dark, core conserved among copies; light, variable part); D, the D-type sub-unit next to the enhancer; P and G, single elements; J, *M. pahari* sub-unit; mosaic unit, the *M. mattheyi* tandem unit (short pieces of the family and of the species’ own sequence); enhancer, the species’ own enhancer repeats.

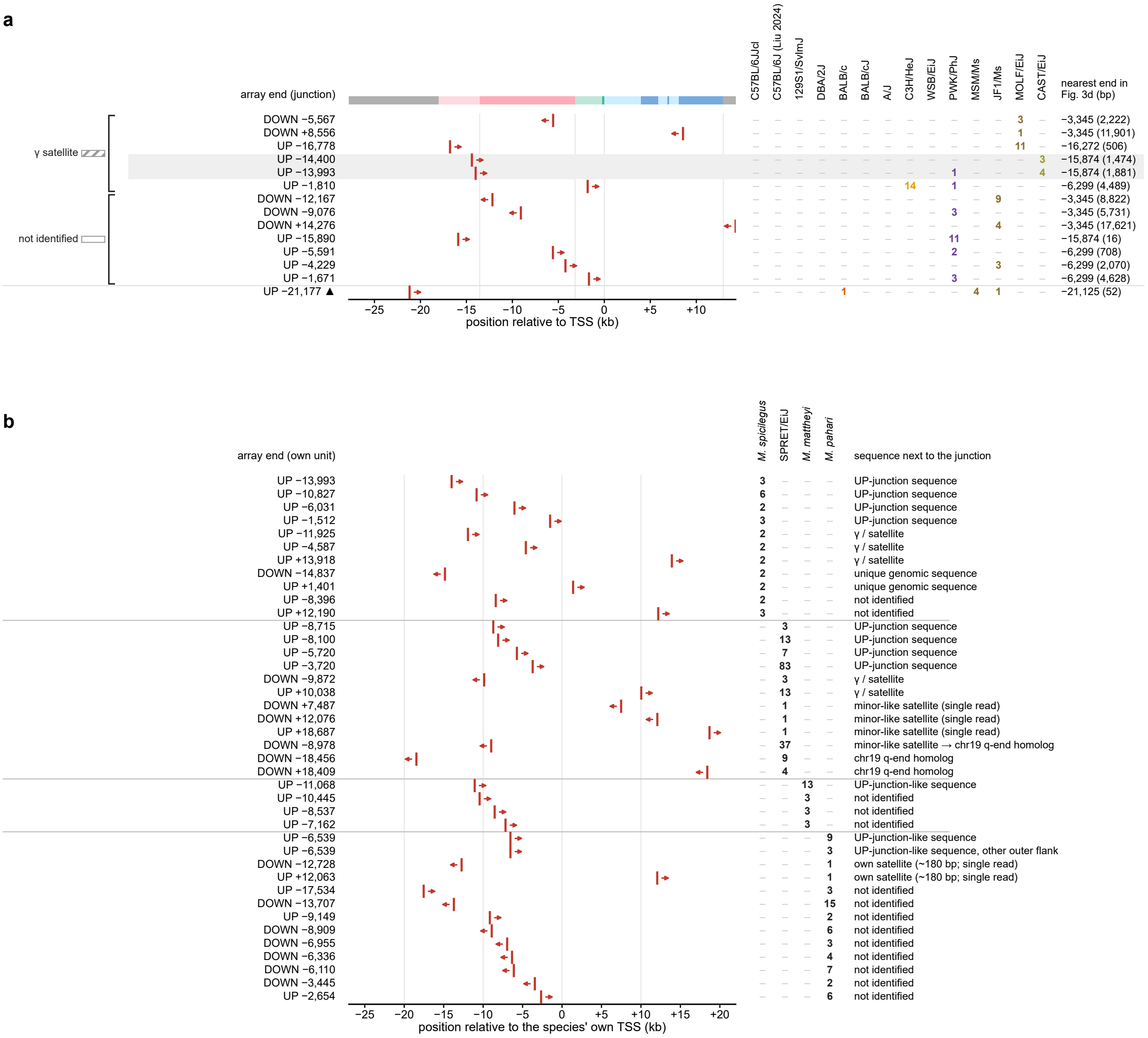

**a**

| | array end (junction) | C57BL/6JJcl | C57BL/6J (Liu 2024) | 129S1/SvImJ | DBA/2J | BALB/c | BALB/cJ | A/J | C3H/HeJ | WSB/EiJ | PWK/PhJ | MSM/Ms | JF1/Ms | MOLF/EiJ | CAST/EiJ | nearest end in Fig. 3d (bp) |
|---|---|---|---|---|---|---|---|---|---|---|---|---|---|---|---|---|
| γ satellite | DOWN −5,567 | – | – | – | – | – | – | – | – | – | – | – | – | **3** | – | −3,345 (2,222) |
| | DOWN +8,556 | – | – | – | – | – | – | – | – | – | – | – | – | **1** | – | −3,345 (11,901) |
| | UP −16,778 | – | – | – | – | – | – | – | – | – | – | – | – | **11** | – | −16,272 (506) |
| | UP −14,400 | – | – | – | – | – | – | – | – | – | – | – | – | – | **3** | −15,874 (1,474) |
| | UP −13,993 | – | – | – | – | – | – | – | – | – | **1** | – | – | – | **4** | −15,874 (1,881) |
| | UP −1,810 | – | – | – | – | – | – | – | **14** | – | **1** | – | – | – | – | −6,299 (4,489) |
| not identified | DOWN −12,167 | – | – | – | – | – | – | – | – | – | – | – | **9** | – | – | −3,345 (8,822) |
| | DOWN −9,076 | – | – | – | – | – | – | – | – | – | **3** | – | – | – | – | −3,345 (5,731) |
| | DOWN +14,276 | – | – | – | – | – | – | – | – | – | – | – | **4** | – | – | −3,345 (17,621) |
| | UP −15,890 | – | – | – | – | – | – | – | – | – | **11** | – | – | – | – | −15,874 (16) |
| | UP −5,591 | – | – | – | – | – | – | – | – | – | **2** | – | – | – | – | −6,299 (708) |
| | UP −4,229 | – | – | – | – | – | – | – | – | – | – | – | **3** | – | – | −6,299 (2,070) |
| | UP −1,671 | – | – | – | – | – | – | – | – | – | **3** | – | – | – | – | −6,299 (4,628) |
| | UP −21,177 ▲ | – | – | – | – | **1** | – | – | – | – | – | **4** | **1** | – | – | −21,125 (52) |



**b**

| array end (own unit) | *M. spicilegus* | SPRET/EiJ | *M. mattheyi* | *M. pahari* | sequence next to the junction |
|---|---|---|---|---|---|
| UP −13,993 | **3** | – | – | – | UP-junction sequence |
| UP −10,827 | **6** | – | – | – | UP-junction sequence |
| UP −6,031 | **2** | – | – | – | UP-junction sequence |
| UP −1,512 | **3** | – | – | – | UP-junction sequence |
| UP −11,925 | **2** | – | – | – | γ / satellite |
| UP −4,587 | **2** | – | – | – | γ / satellite |
| UP +13,918 | **2** | – | – | – | γ / satellite |
| DOWN −14,837 | **2** | – | – | – | unique genomic sequence |
| UP +1,401 | **2** | – | – | – | unique genomic sequence |
| UP −8,396 | **2** | – | – | – | not identified |
| UP +12,190 | **3** | – | – | – | not identified |
| UP −8,715 | – | **3** | – | – | UP-junction sequence |
| UP −8,100 | – | **13** | – | – | UP-junction sequence |
| UP −5,720 | – | **7** | – | – | UP-junction sequence |
| UP −3,720 | – | **83** | – | – | UP-junction sequence |
| DOWN −9,872 | – | **3** | – | – | γ / satellite |
| UP +10,038 | – | **13** | – | – | γ / satellite |
| DOWN +7,487 | – | **1** | – | – | minor-like satellite (single read) |
| DOWN +12,076 | – | **1** | – | – | minor-like satellite (single read) |
| UP +18,687 | – | **1** | – | – | minor-like satellite (single read) |
| DOWN −8,978 | – | **37** | – | – | minor-like satellite → chr19 q-end homolog |
| DOWN −18,456 | – | **9** | – | – | chr19 q-end homolog |
| DOWN +18,409 | – | **4** | – | – | chr19 q-end homolog |
| UP −11,068 | – | – | **13** | – | UP-junction-like sequence |
| UP −10,445 | – | – | **3** | – | not identified |
| UP −8,537 | – | – | **3** | – | not identified |
| UP −7,162 | – | – | **3** | – | not identified |
| UP −6,539 | – | – | – | **9** | UP-junction-like sequence |
| UP −6,539 | – | – | – | **3** | UP-junction-like sequence, other outer flank |
| DOWN −12,728 | – | – | – | **1** | own satellite (~180 bp; single read) |
| UP +12,063 | – | – | – | **1** | own satellite (~180 bp; single read) |
| UP −17,534 | – | – | – | **3** | not identified |
| DOWN −13,707 | – | – | – | **15** | not identified |
| UP −9,149 | – | – | – | **2** | not identified |
| DOWN −8,909 | – | – | – | **6** | not identified |
| DOWN −6,955 | – | – | – | **3** | not identified |
| DOWN −6,336 | – | – | – | **4** | not identified |
| DOWN −6,110 | – | – | – | **7** | not identified |
| DOWN −3,445 | – | – | – | **2** | not identified |
| UP −2,654 | – | – | – | **6** | not identified |



**Supplementary Fig. S12 | Array-end types found in one strain or species only. a**, *M. musculus* strains, drawn as in Fig. 3d: the junction on the mouse unit (red bar; arrow, direction of the array), the sequence next to it (γ satellite, UP-junction sequence or not identified, i.e. no known flank; mostly PWK/PhJ CLR reads), the number of reads per strain and the nearest end in Fig. 3d (distance, bp). Gray band, end family. ▲, UP −21,177: reads in three strains that differ from one another (not counted as shared), 52 bp from UP −21,125 (UP junction). **b**, *M. spicilegus* (CLR), SPRET/EiJ (HiFi), *M. mattheyi* (CLR) and *M. pahari* (ONT); positions are on each species’ own unit, relative to its own TSS. An end type requires ≥ 2 reads, as for the strains in a. A single-read end is counted when its flank is the UP- or DOWN-junction sequence and the read carries ≥ 5 kb of continuous rDNA, or when the flank is a satellite and the read carries ≥ 10 kb of rDNA and ≥ 5 kb of flank (checked on dot plots). Chimeric reads (sequence next to the junction derived from a single site in the middle of a chromosome arm and seen once) are excluded. ‘chr19 q-end homolog’, sequence homologous to the last ~150 kb of mouse chromosome 19 (C57BL/6J and CAST/EiJ T2T assemblies); SPRET/EiJ DOWN −8,978 reaches it after ~5 kb of satellite. UP-junction-like sequence, sequence shared with the mouse UP-junction sequence at ~70 % identity; *M. pahari* UP −6,539 occurs with two different outer flanks. Minor-like satellite, sequence that matches the mouse centromeric (minor) satellite model better than γ (Dfam SYNREP_MM vs GSAT_MM); own satellite (~180 bp), an *M. pahari* satellite with no match to the mouse satellite models.

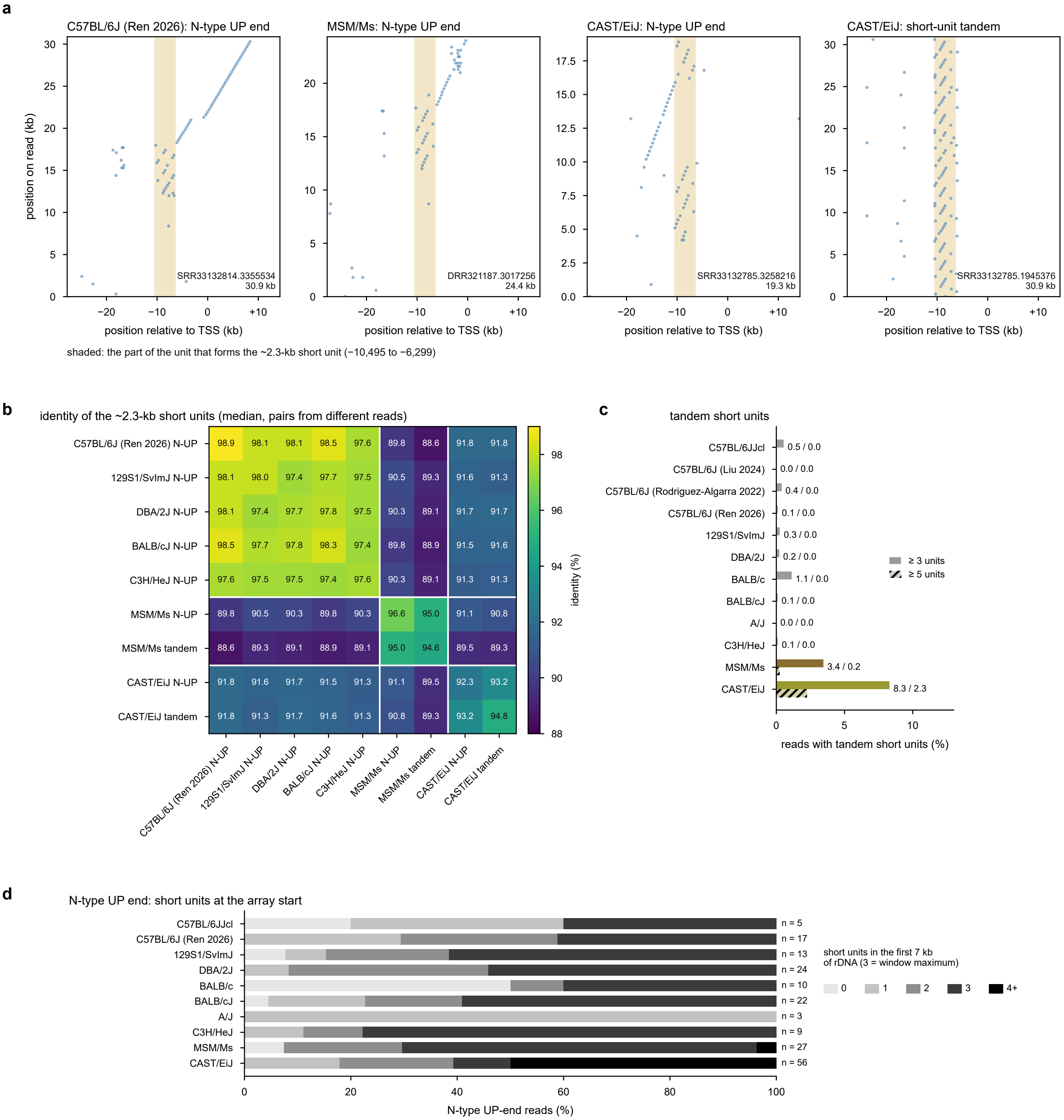


**Supplementary Fig. S13 | Short variable-region units in laboratory and wild-derived strains. a**, Dot plots of four reads against the unit (shaded, the part of the unit that forms the ~2.3-kb short unit, −10,495 to −6,299): N-type UP ends with three short units in C57BL/6J (Ren 2026), MSM/Ms and CAST/EiJ, and a CAST/EiJ read with a tandem of short units. **b**, Sequence identity of the short units between groups (median over pairs of units from different reads; diagonal, pairs within a group). N-UP, N-type UP end; tandem, read with ≥ 5 short units in tandem, not at an N-type UP end. **c**, Reads with ≥ 3 or ≥ 5 short units in tandem in each dataset (≥ 5 only in CAST/EiJ, 2.3 %, and MSM/Ms, 0.2 %); in the *domesticus*-derived strains, almost all such reads are N-type UP ends. **d**, Short units in the first 7 kb of N-type UP ends; n, reads.

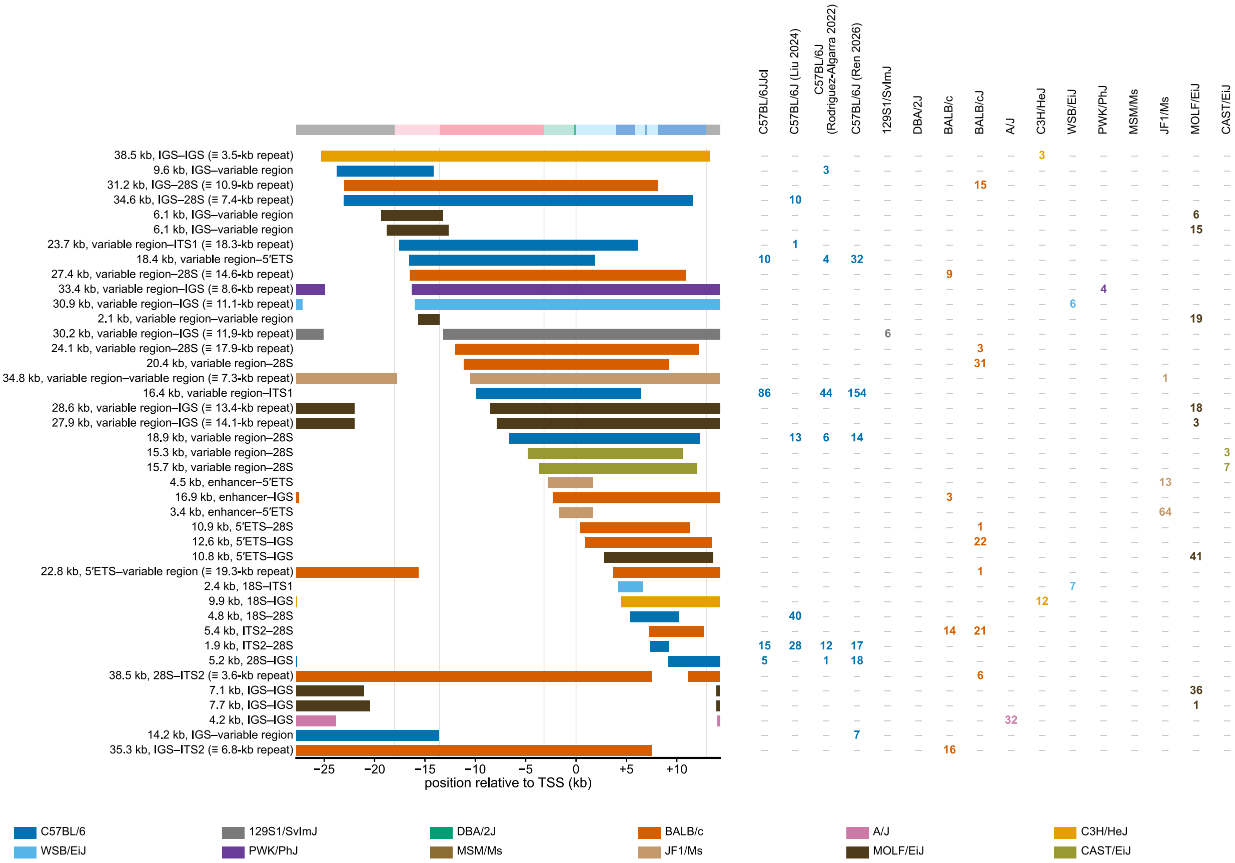


**Supplementary Fig. S14 | Deletion classes found in one strain only.** Drawn as in Fig. 3e (bars, deleted part of the unit, colored by strain; numbers, reads per dataset; ≡, read pattern that also fits a tandem repeat of that size). The four C57BL/6 datasets are counted as one strain, as are BALB/c and BALB/cJ. Classes in WSB/EiJ, PWK/PhJ, JF1/Ms and MOLF/EiJ were confirmed on dot plots of each read; classes lacking the middle of A (Supplementary Fig. S6, column ⑤) were counted without this check.

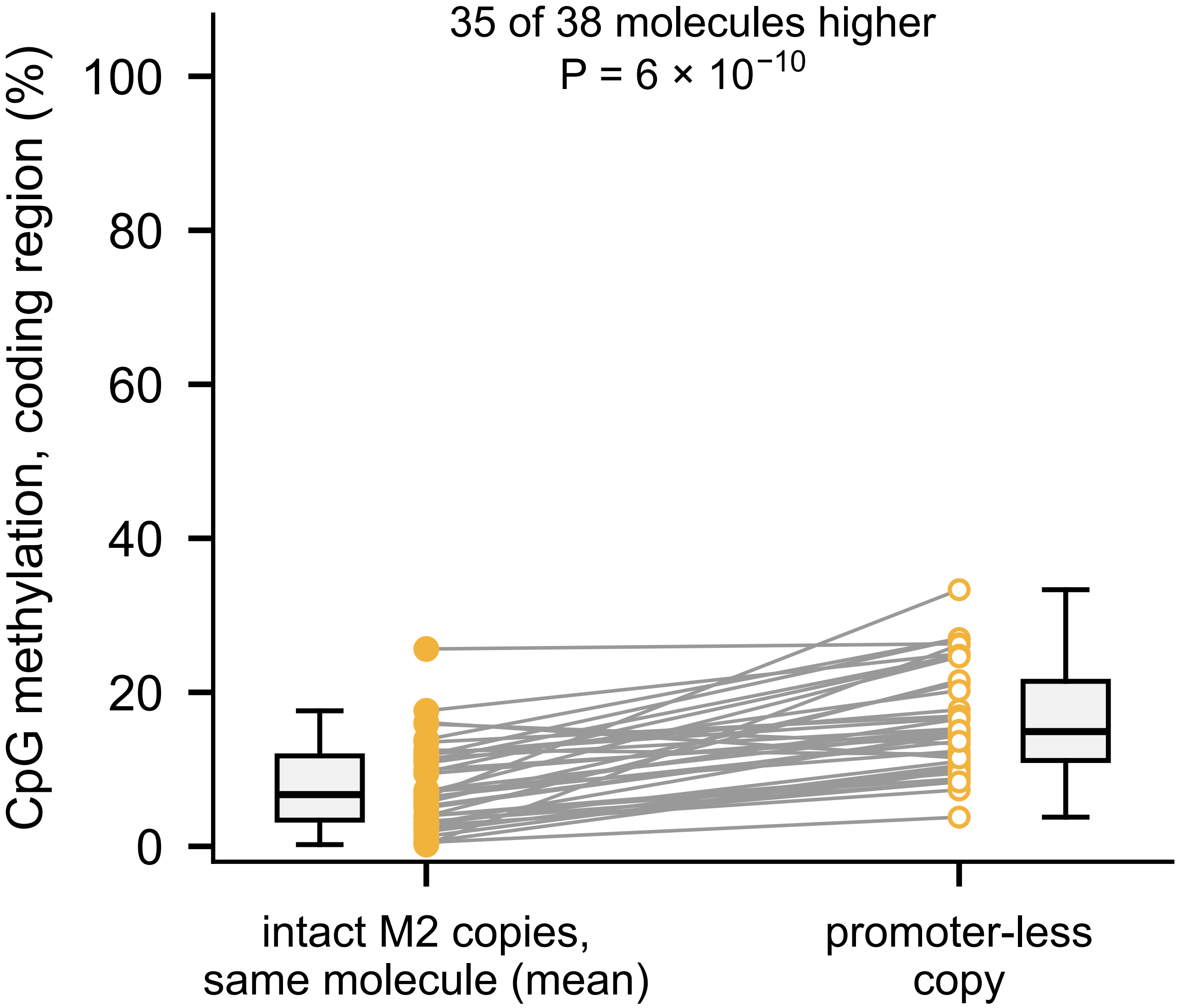


**Supplementary Fig. S15 | Copies without a promoter were only slightly methylated.** C57BL/6JJcl (bone marrow, native reads); promoter-less copies, the 16–17-kb (variable region to ITS1) and 18–19-kb (IGS to 5′ETS) deletion copies, all in the M2 array. CpG methylation over the part of the coding region that each promoter-less copy covers; the intact M2 copies of the same molecule are scored over the same interval. Each line, one molecule (n = 38): mean of its intact M2 copies against its promoter-less copy (mean if more than one); 35 of 38 promoter-less copies were more methylated. Boxes, median and interquartile range; whiskers, 1.5 × IQR. P, Wilcoxon signed-rank test.

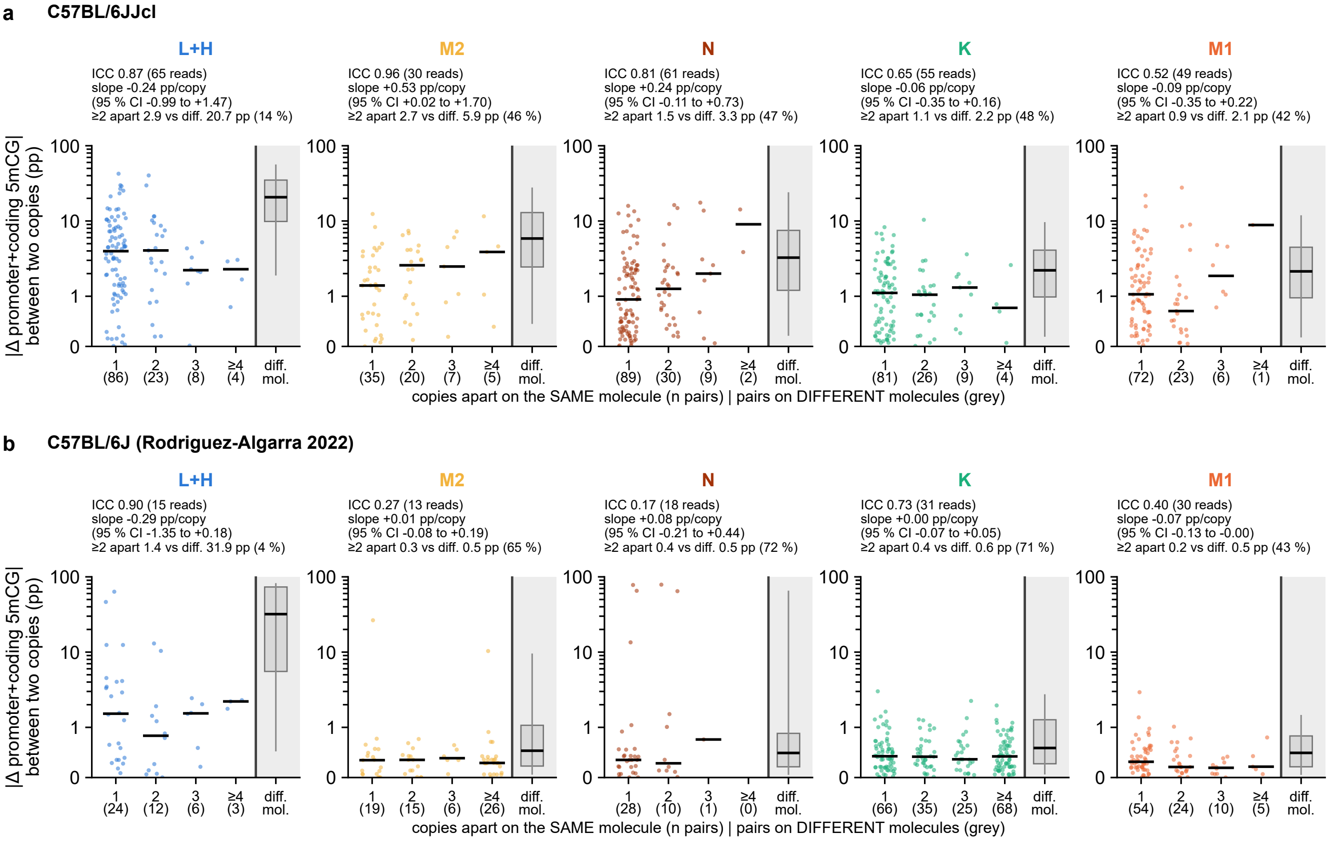


**Supplementary Fig. S16 | Methylation agreement between copies of an array on one molecule, by distance.** Absolute difference in methylation (promoter + coding region) between copies of the same array on one molecule, by distance (1, 2, 3 or ≥ 4 units apart), compared with pairs of copies of the same array on different molecules, for each array. **a**, C57BL/6JJcl. **b**, C57BL/6J (Rodriguez-Algarra 2022). L and H are pooled as one array. In C57BL/6JJcl M2 the slope’s 95 % CI excluded 0 (+0.53 percentage points per copy apart, +0.02 to +1.70). Of the variance in per-copy methylation (molecules with ≥ 2 copies), 65.8 % lay between arrays, 31.4 % between molecules of the same array and 2.8 % within molecules in C57BL/6JJcl (95 % CIs 56.7–74.9, 22.5–40.5 and 1.7–4.2), and 60.6 %, 33.3 % and 6.1 % in C57BL/6J (Rodriguez-Algarra 2022) (34.2–86.3, 8.6–55.0 and 0.6–17.0).

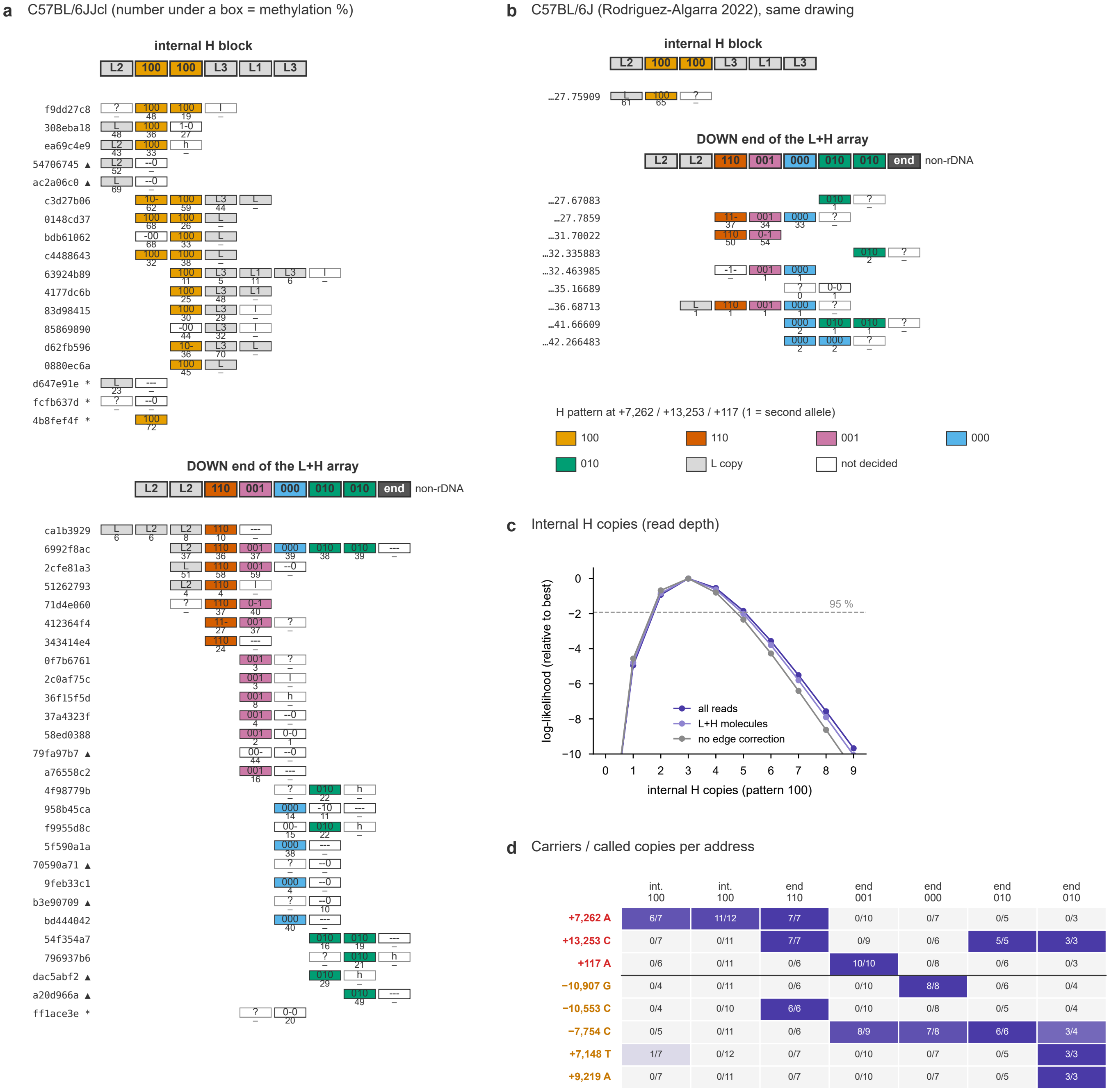



**d** Carriers / called copies per address

| | int. 100 | int. 100 | end 110 | end 001 | end 000 | end 010 | end 010 |
|---|---|---|---|---|---|---|---|
| +7,262 A | 6/7 | 11/12 | 7/7 | 0/10 | 0/7 | 0/5 | 0/3 |
| +13,253 C | 0/7 | 0/11 | 7/7 | 0/9 | 0/6 | 5/5 | 3/3 |
| +117 A | 0/6 | 0/11 | 0/6 | 10/10 | 0/8 | 0/6 | 0/3 |
| −10,907 G | 0/4 | 0/11 | 0/6 | 0/10 | 8/8 | 0/6 | 0/4 |
| −10,553 C | 0/4 | 0/10 | 6/6 | 0/10 | 0/8 | 0/5 | 0/4 |
| −7,754 C | 0/5 | 0/11 | 0/6 | 8/9 | 7/8 | 6/6 | 3/4 |
| +7,148 T | 1/7 | 0/12 | 0/7 | 0/10 | 0/7 | 0/5 | 3/3 |
| +9,219 A | 0/7 | 0/11 | 0/7 | 0/10 | 0/7 | 0/5 | 3/3 |

**Supplementary Fig. S17 | Order of the H copies in the C57BL/6JJcl L+H array.** **a**, Every C57BL/6JJcl molecule carrying an H copy, drawn at the position where it fits the proposed order. Top, the internal H block; bottom, the DOWN end of the L+H array; header row, the proposed order. Box color, H pattern at +7,262 / +13,253 / +117 (1 = second allele; white, undetermined because a position is not covered); gray, L copy (L2 / L3, number of block repeats); l / h, truncated copy typed only by the marker at −24,172 (carried by 88 % of L and 9 % of H copies); ?, not typed. Number under each box, methylation of the copy (% CpG, promoter + coding region; –, not measured). *, molecule with several possible placements within one block; ▲, molecule placed using the independent SNVs −10,907 / −10,553 / −7,754 / +7,148. **b**, C57BL/6J (Rodriguez-Algarra 2022) molecules with H copies, placed using the C57BL/6JJcl signatures and drawn as in a (adjacent DOWN-end H copies follow the C57BL/6JJcl order in 6 of 7 pairs). **c**, Number of internal H copies (pattern 100) estimated from read depth (Poisson log-likelihood relative to the best fit; dashed line, 95 % limit; best fit, 3; 95 % interval, 2–5). **d**, Carriers / called copies at each position of the order, for the three SNVs used to build the order (red) and for independent SNVs (orange); only molecules with a single placement are included.

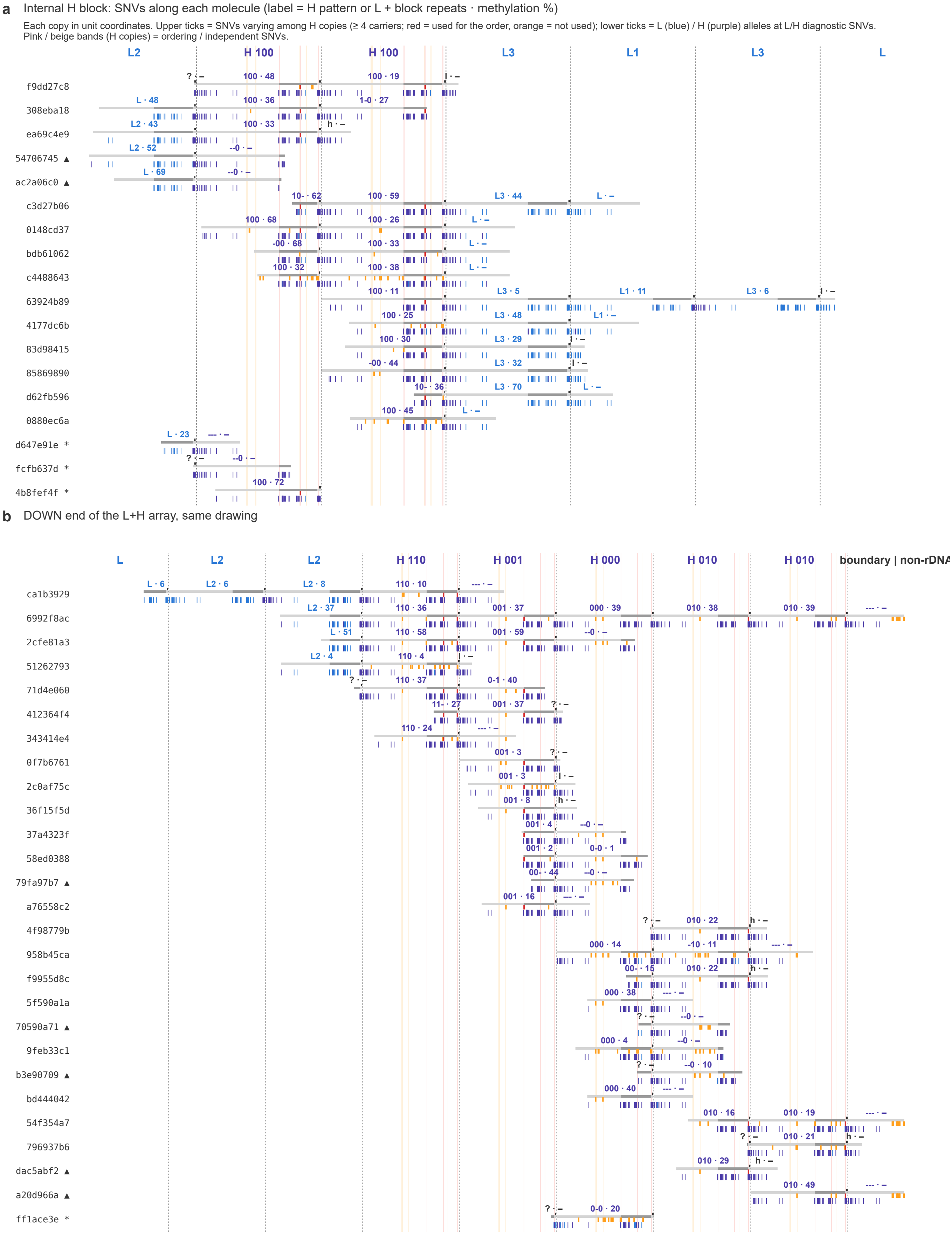


**Supplementary Fig. S18 | SNVs along the H-carrying molecules.** The molecules of Supplementary Fig. S17, drawn in unit coordinates. Upper ticks, SNVs that vary among H copies; lower ticks, L or H alleles at L/H-diagnostic SNVs. **a**, Internal H block. **b**, DOWN end of the L+H array. ▲, as in Supplementary Fig. S17.

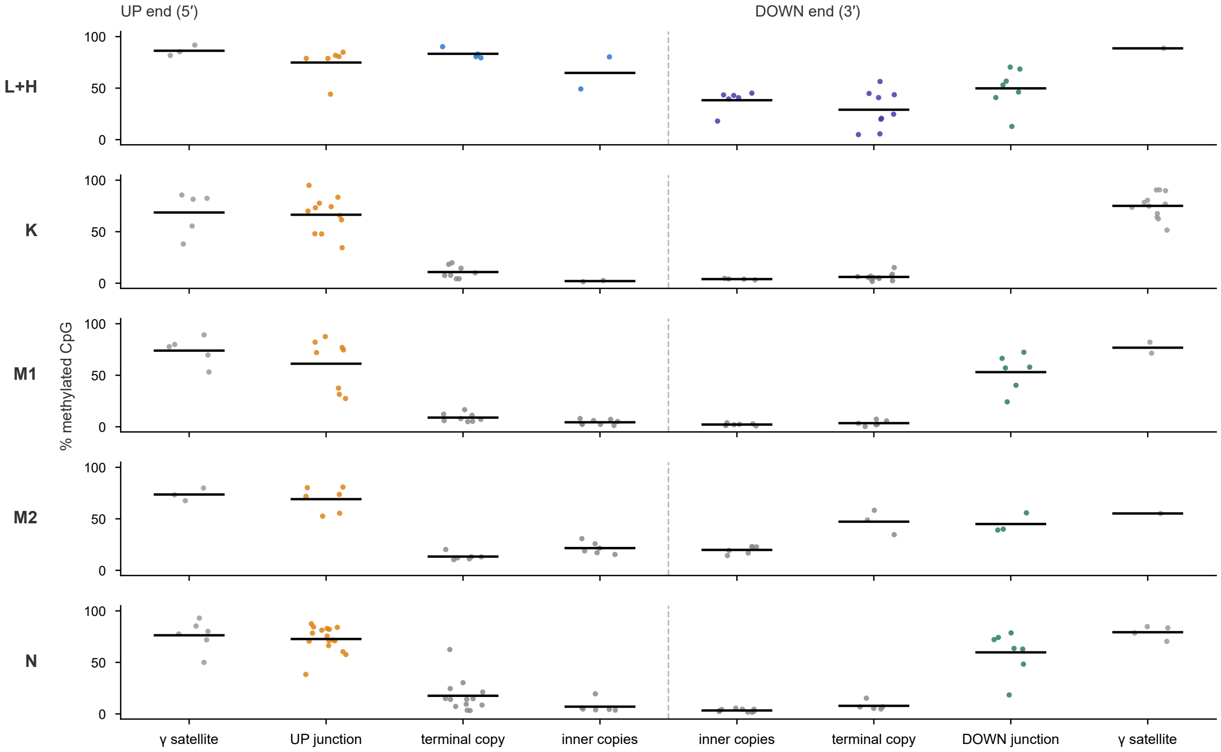


**Supplementary Fig. S19 | Methylation at both ends of every array.** C57BL/6JJcl. Percentage of methylated CpGs in reads extending into the γ satellite, the UP-junction sequence and the DOWN-junction element, and in the terminal and inner rDNA copies at the UP and DOWN ends of each array (dots, reads or copies; bars, medians).

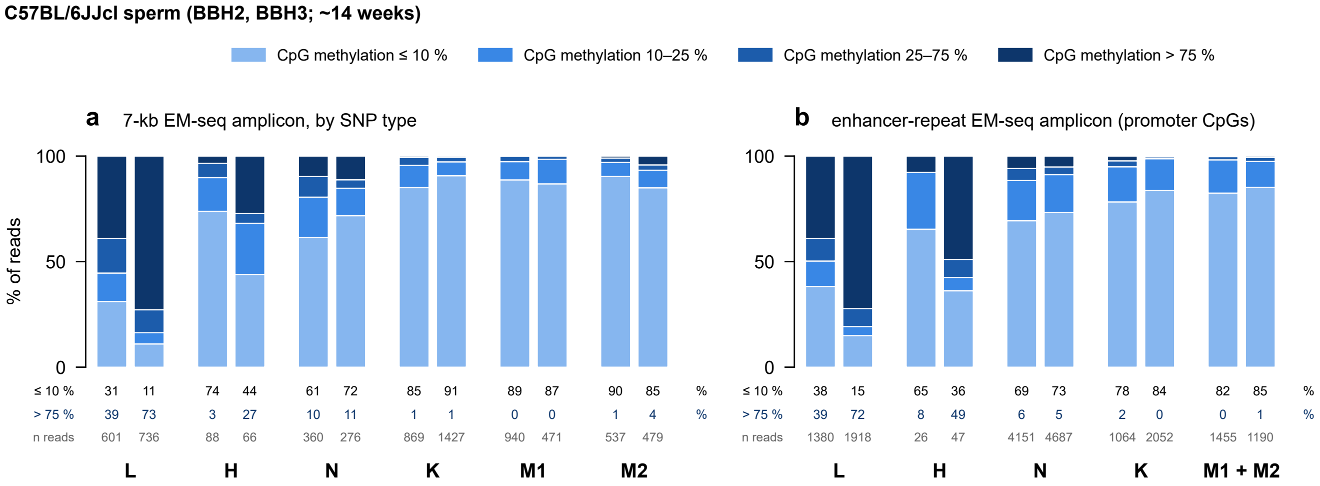


**Supplementary Fig. S20 | Methylation of each rDNA array in C57BL/6JJcl sperm.** Sperm of two ~14-week-old C57BL/6JJcl males (left bar, BBH2; right bar, BBH3). **a**, 7-kb EM-seq amplicon (TSS −260 to +6,531), by SNP type (L, H, N, K, M1, M2; typed and drawn as in Fig. 5c). **b**, Enhancer-repeat EM-seq amplicon of the same samples, classified by enhancer-repeat length as in Supplementary Fig. S26 (M = M1 + M2); methylation of the 10 promoter CpGs. Mice with < 5 reads of a type are not shown.

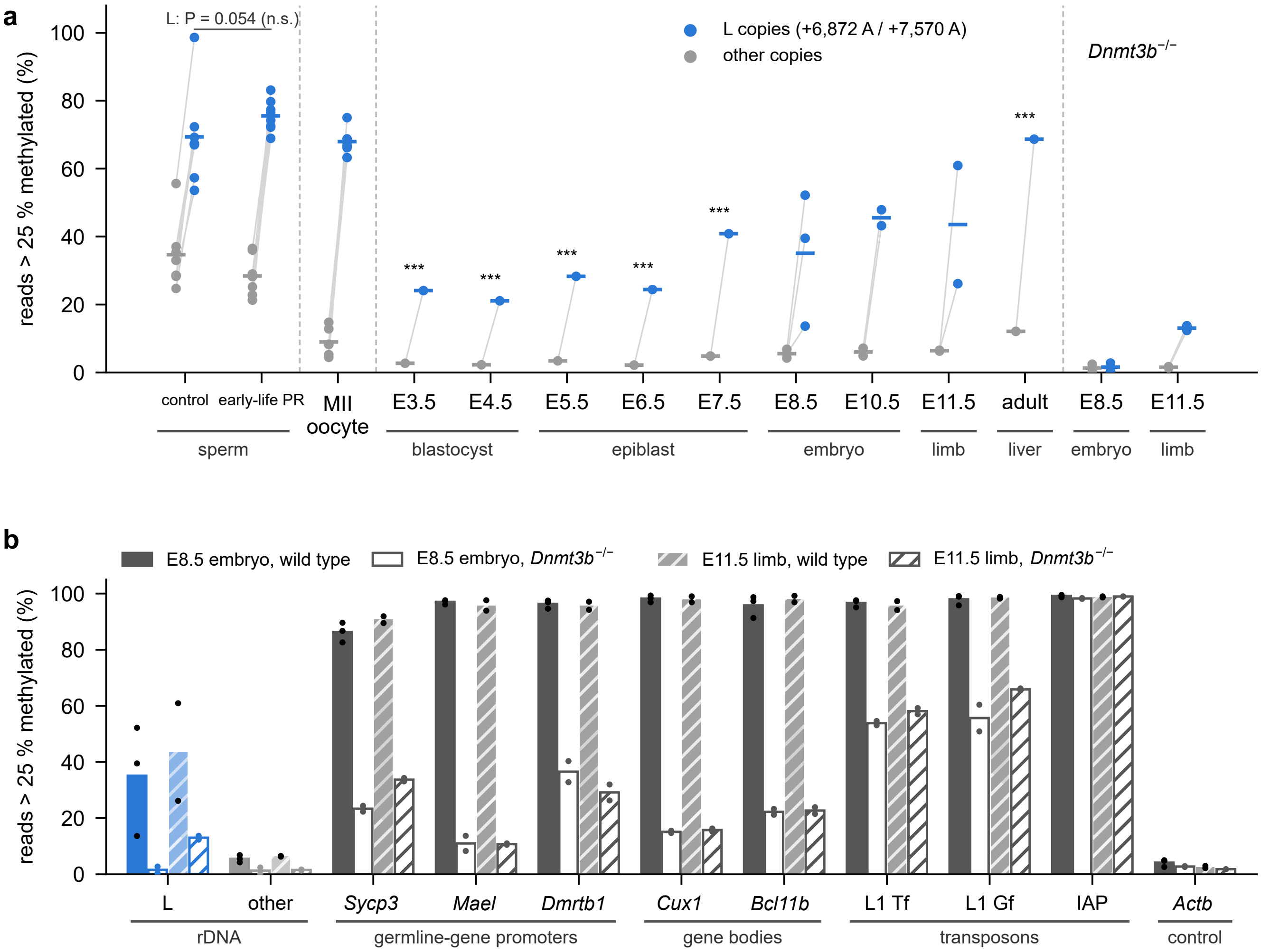


**Supplementary Fig. S21 | L copies are methylated in sperm, in the oocyte and throughout development.** Percentage of reads > 25 % methylated for L copies (reads carrying the L alleles +6,872 A / +7,570 A; blue) and other copies (gray) in C57BL/6 sperm (Holland et al.[10], RRBS; 15 G1 males, with controls (n = 7) and males exposed to maternal protein restriction before weaning (early-life PR, n = 8) shown separately; L > other in 15 of 15 mice, paired Wilcoxon test $P = 6 \times 10^{-5}$; L copies, early-life PR vs control, Mann–Whitney test P = 0.054, not significant), MII oocytes (Wang et al.[32], low-input WGBS; 6 runs; C57BL/6J females), and RRBS data from blastocyst, epiblast, embryo, limb and adult liver and from *Dnmt3b*−/− embryos (Auclair et al.[33]). Gray lines join the L and other copies of the same sample (mouse or replicate); bars, means. ***, Fisher’s exact test, L vs other copies, P < 0.001. Sperm and *Dnmt3a*−/− samples from Auclair et al.[33] are not shown (the sperm are from CD-1 mice, and the *Dnmt3a*−/− embryos carry no L allele).

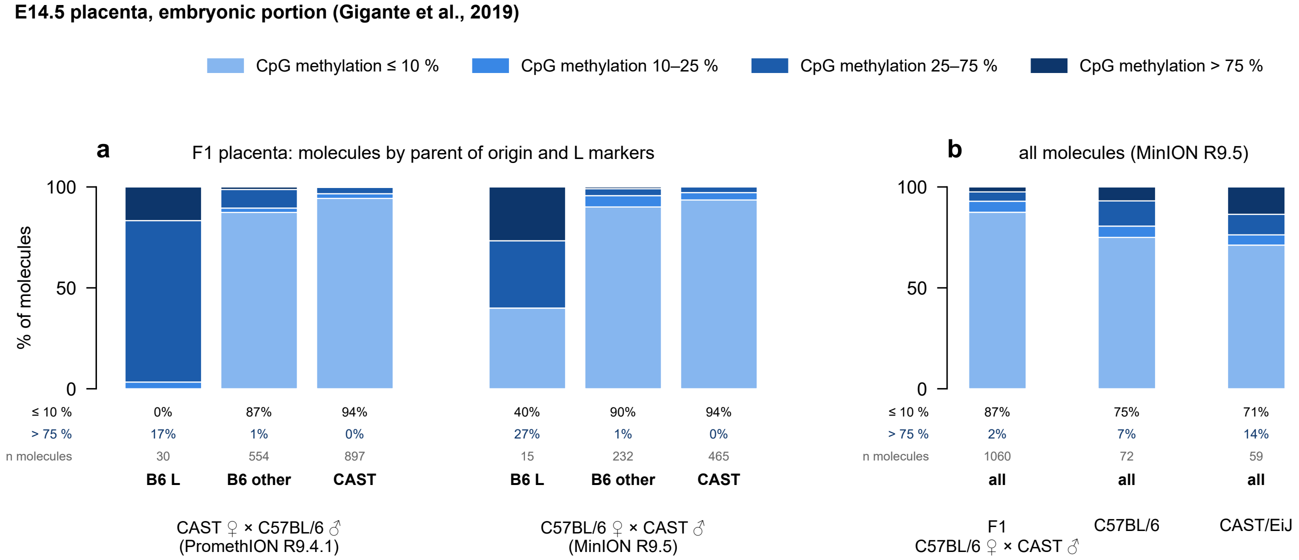


**Supplementary Fig. S22 | rDNA methylation in the placenta of reciprocal F1 hybrids.** Public nanopore data from the embryonic portion of E14.5 placentas (Gigante et al.[34]). **a**, F1 placentas from a CAST/EiJ dam × C57BL/6 sire (PromethION, R9.4.1, re-basecalled with 5mCG calling) and from a C57BL/6 dam × CAST/EiJ sire (MinION, R9.5, nanopolish). Each rDNA molecule was assigned to a parent by the alleles that differ between C57BL/6J and CAST/EiJ rDNA (Supplementary Methods S11), and C57BL/6 molecules were classified as L or other by the L-specific alleles at +6,872 and +7,570. **b**, Placentas of the parental strains (MinION, R9.5, nanopolish), all molecules of each strain. The C57BL/6 placenta yielded few rDNA reads (218 reads; 72 molecules with ≥ 20 CpG calls), and only 56 reads covered an L marker (2 of them L, both without methylation calls), so its molecules are not split by L markers. Bars, molecules grouped by methylation of the promoter and coding region (TSS −500 to the 3′ end of 28S; ≥ 20 CpG calls); drawn as in Fig. 5c. Methylation calls from the two platforms are not directly comparable, so groups should be compared within a sample. The C57BL/6 dams carried 12.5 % FVB/NJ genome (Gigante et al.[34]), so C57BL/6-derived molecules in the C57BL/6 ♀ × CAST/EiJ ♂ placenta and in the C57BL/6 placenta may include FVB-derived arrays; in the CAST/EiJ ♀ × C57BL/6 ♂ placenta, C57BL/6 was the sire.

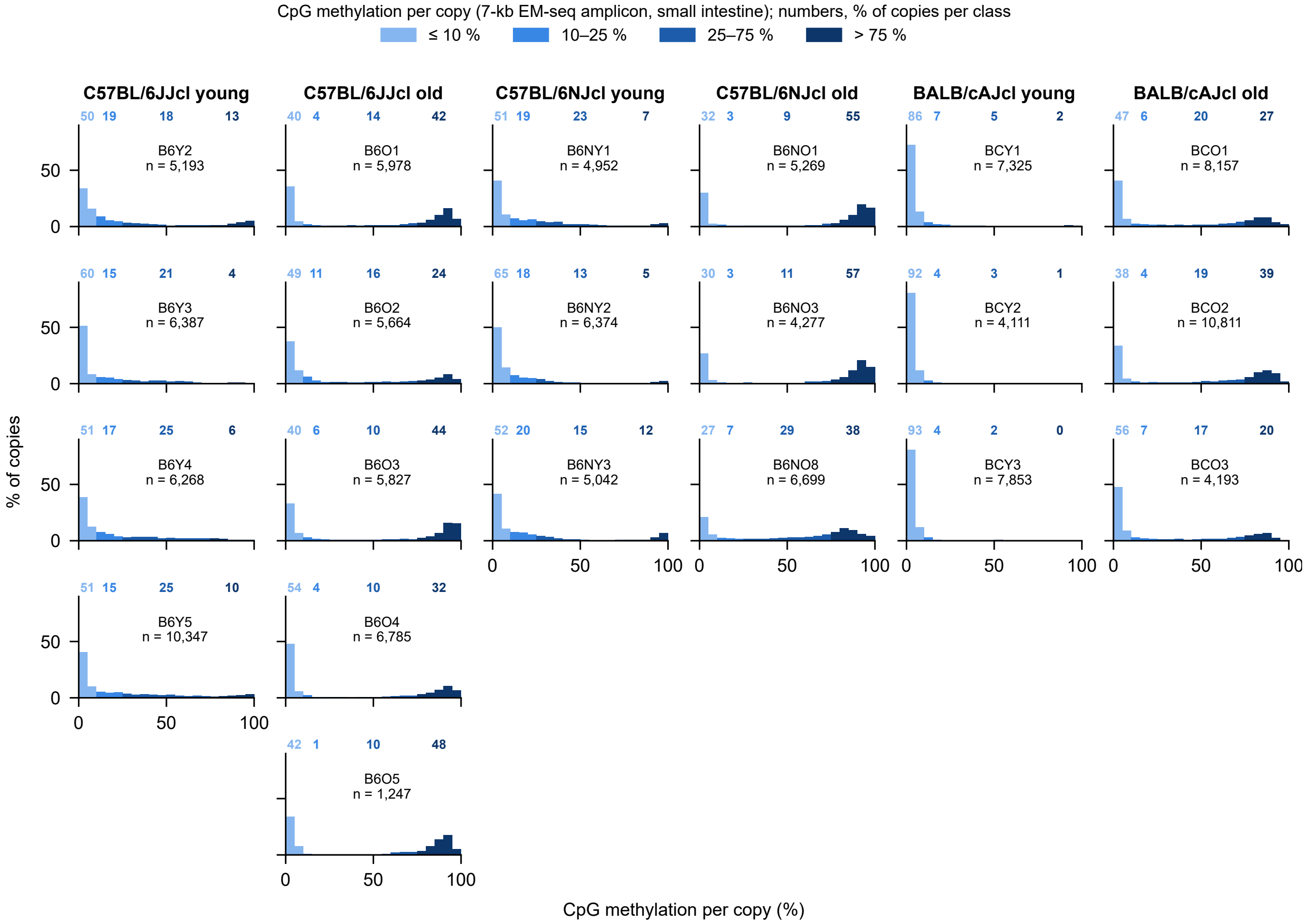


**Supplementary Fig. S23 | Methylation per copy in every mouse (small intestine, 7-kb amplicon).** Histograms as in Fig. 5a for each young and old C57BL/6JJcl, C57BL/6NJcl and BALB/cAJcl mouse (7-kb EM-seq amplicon, TSS −260 to +6,531; the reads of Figs 5c and 6c; one read = one copy; 5 % bins colored by the four methylation classes of Fig. 5c). Numbers above each panel, % of copies in each class; n, reads. For C57BL/6NJcl, reads from two EM conversions of the same DNA were pooled for each mouse.

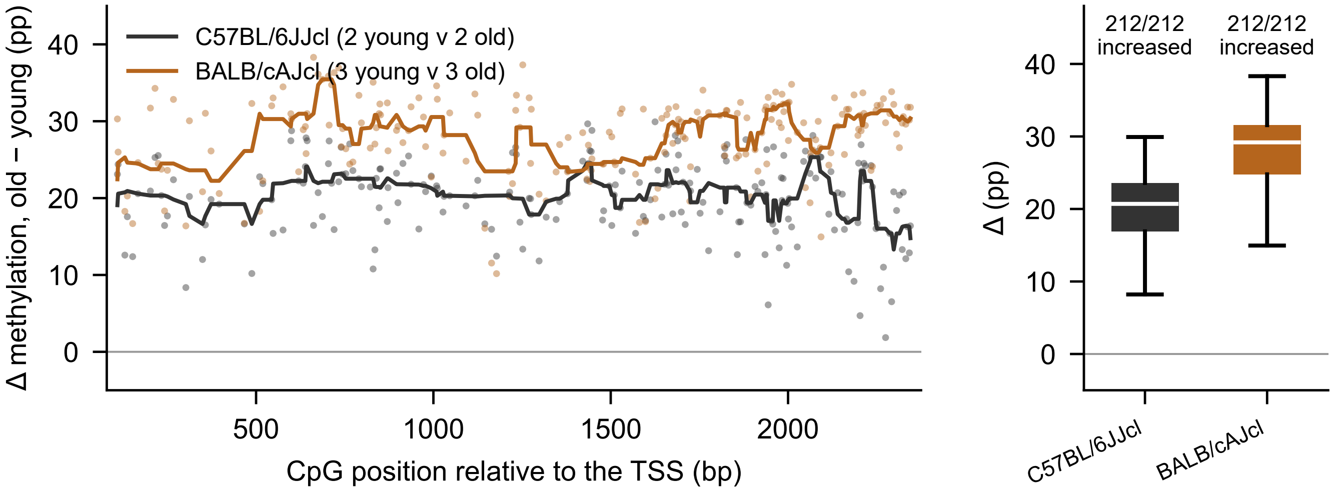



**Supplementary Fig. S24 | Every CpG gains methylation with age in the small intestine.** Top, change in methylation (old − young, percentage points) at each CpG of the 2-kb amplicon, plotted along the region (TSS-relative position), in C57BL/6JJcl (2 young vs 2 old; one old mouse was excluded because of a SNP in the panel) and BALB/cAJcl (3 vs 3) small intestine; line, running median over 11 CpGs. Bottom, distribution of the change for each strain and the number of CpGs at which methylation increased.

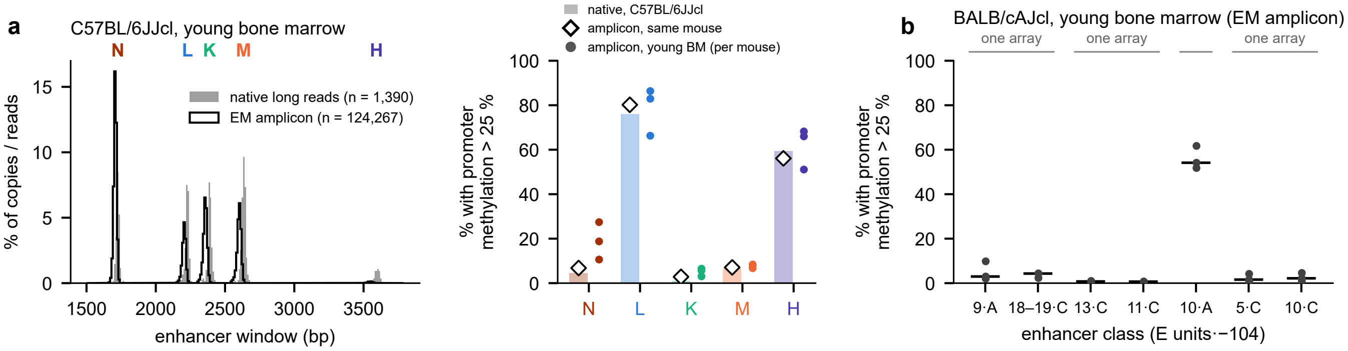


**Supplementary Fig. S25 | Validation of the enhancer-array EM-seq amplicon.** **a**, C57BL/6JJcl. Left, enhancer-window length in native long reads and in amplicon reads. Right, percentage of copies with promoter methylation > 25 % per enhancer class in native reads (bars), in the amplicon from the same mouse (open diamond) and in three young bone-marrow mice (dots). **b**, BALB/cAJcl young bone marrow; the same readout per enhancer class.

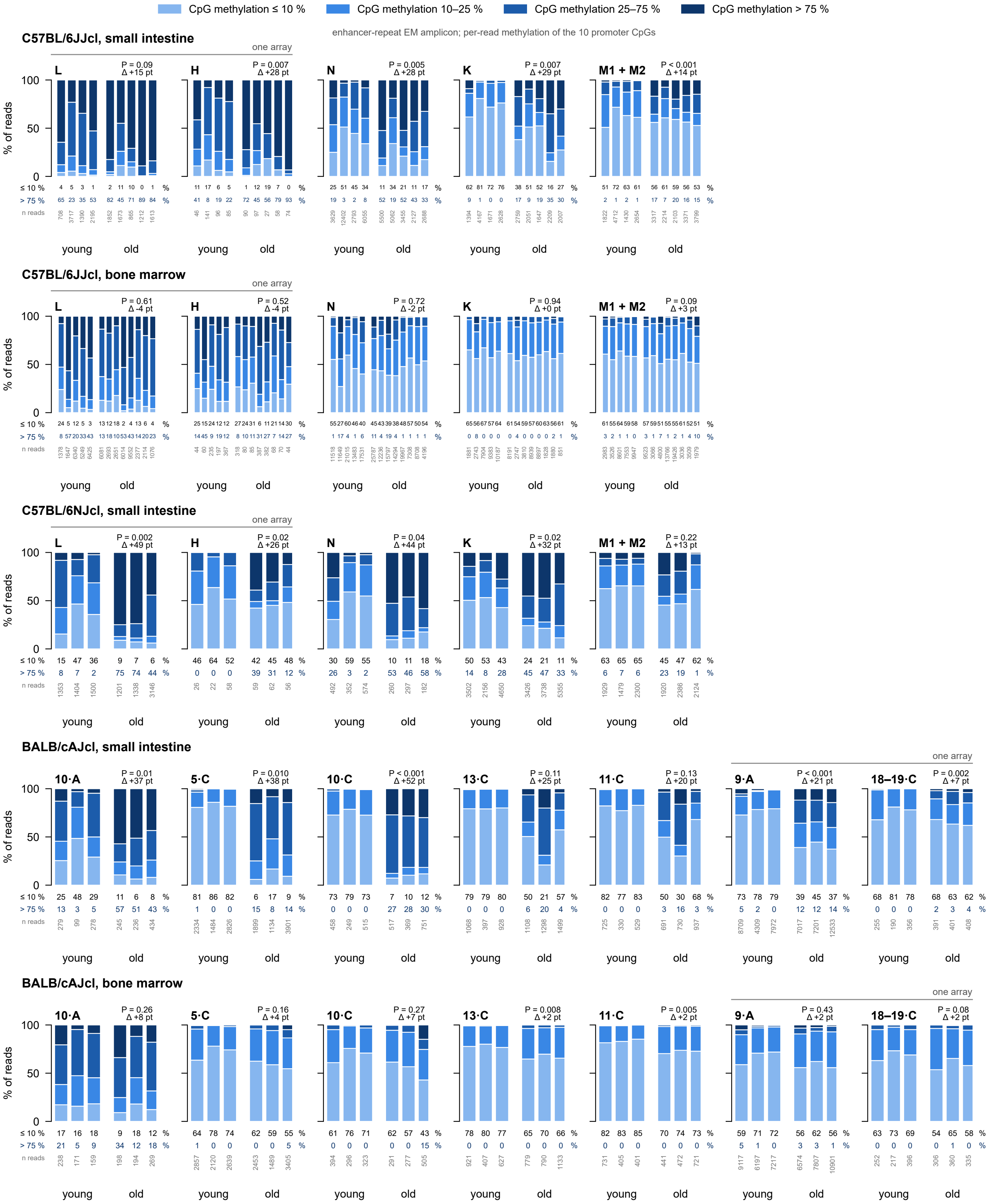


**Supplementary Fig. S26 | Promoter methylation of each enhancer-repeat class with age (enhancer-array EM-seq amplicon).** As in Fig. 5c, but reads are classified by enhancer-repeat length (and −104 base), and the value shown is the methylation of the 10 promoter CpGs (TSS −250 to +9) common to all classes. Rows: C57BL/6JJcl small intestine and bone marrow; C57BL/6NJcl small intestine (3 young and 3 old mice; one run); BALB/cAJcl small intestine and bone marrow. In C57BL/6, M = M1 + M2 (same length). C57BL/6JJcl small intestine, 4 young and 5 old mice from two runs (one young mouse was sequenced in both runs and its reads pooled); bone marrow, 5 young and 8 old mice from three runs. This assay separates the BALB/cAJcl classes that SNPs cannot (5·C vs 10·C; 13·C vs 11·C). Encoding and statistics as in Fig. 5c.

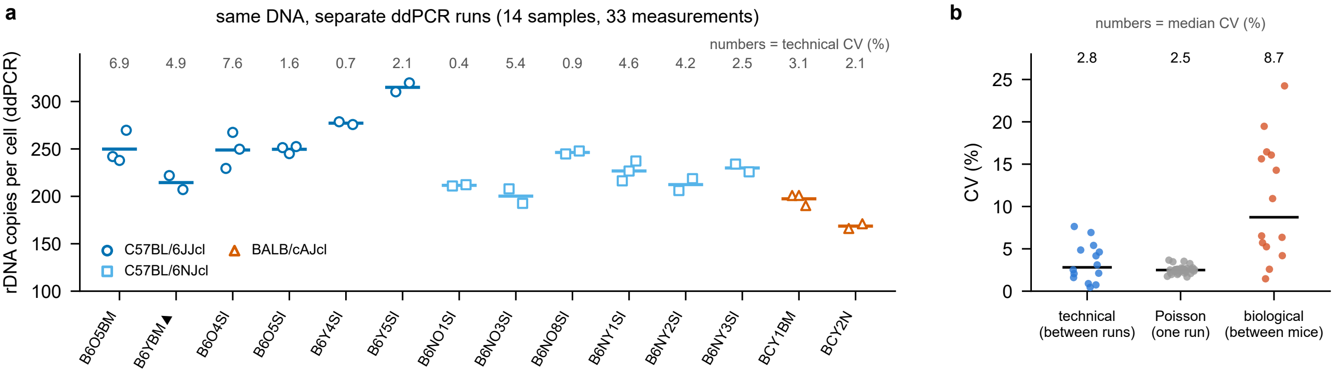


**Supplementary Fig. S27 | ddPCR technical replicates. a**, rDNA copies per cell in the same DNA measured in separate ddPCR runs (14 samples, 33 measurements; dots, runs; bar, mean; numbers, technical CV). **b**, Coefficient of variation between runs (technical), expected from Poisson sampling within one run, and between mice (biological). ▲, the C57BL/6JJcl young bone marrow used for the native long-read sequencing (B6YBM).

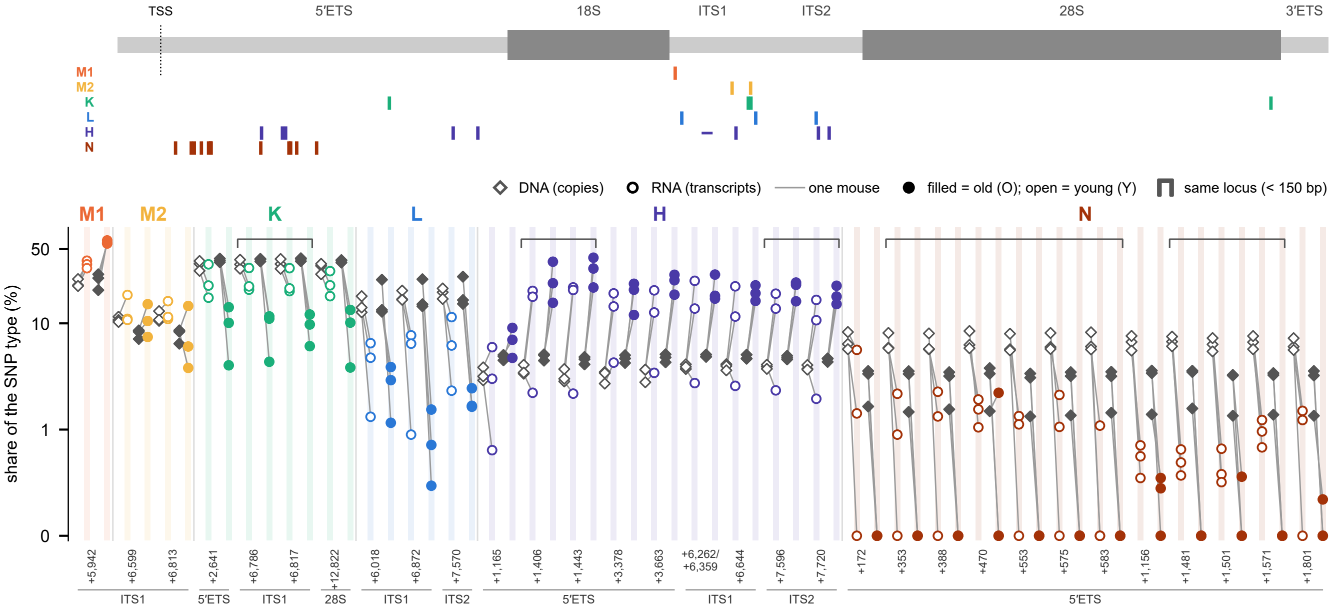


**Supplementary Fig. S28 | DNA and RNA shares per marker in C57BL/6NJcl.** Top, the 47S unit with the marker positions of each type. Below, for every marker (TSS-relative position and region), the share of the SNP type in the DNA (diamonds) and RNA (circles) of each mouse (gray line, one mouse; filled, old; open, young; log scale); brackets, markers < 150 bp apart (covered by the same RNA-seq reads and therefore not independent). These data underlie Fig. 6e.

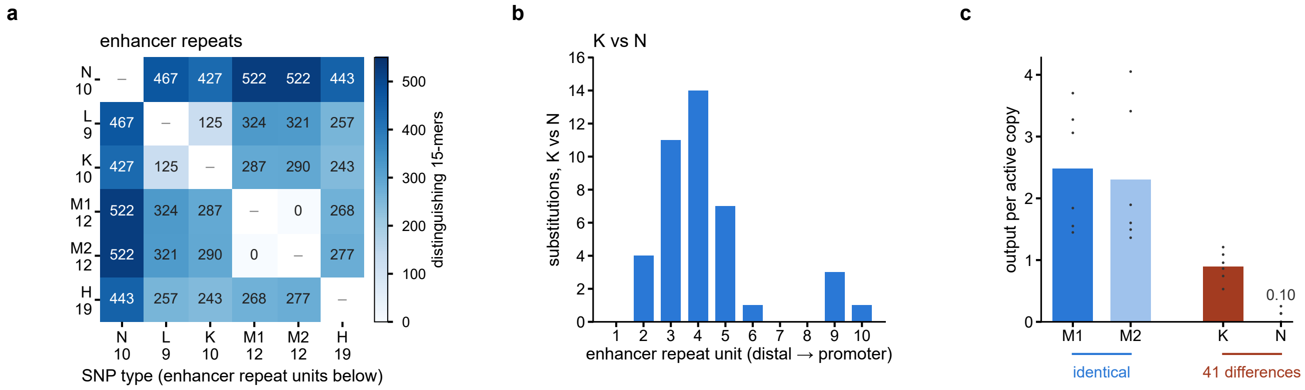


**Supplementary Fig. S29 | Arrays differ in the sequence of their enhancer repeats, not only in repeat number.** C57BL/6NJcl. **a**, Enhancer repeats (−3,180 to −234). Each read’s enhancer region was reduced to its 15-mers and each SNP type to the fraction of its reads holding each 15-mer; cells give the number of 15-mers whose frequency differs by $\geq 0.5$ between two types, without alignment and without cutting the region into units. The same count between two halves of one type is 0 (K), 6 (M1 and M2), 19 (H), 43 (L) and 55 (N), so every pair clears its own floor 2.9- to 48-fold. M1 and M2 give 0 and are identical by direct comparison as well. Numbers under the type names, enhancer repeat units. **b**, Substitutions between K and N, which carry the same number of repeats, by repeat unit (55 and 13 molecules; 19 further differing positions are indels). **c**, Output per active copy (as in Fig. 6g); dots, mice; bars, means.

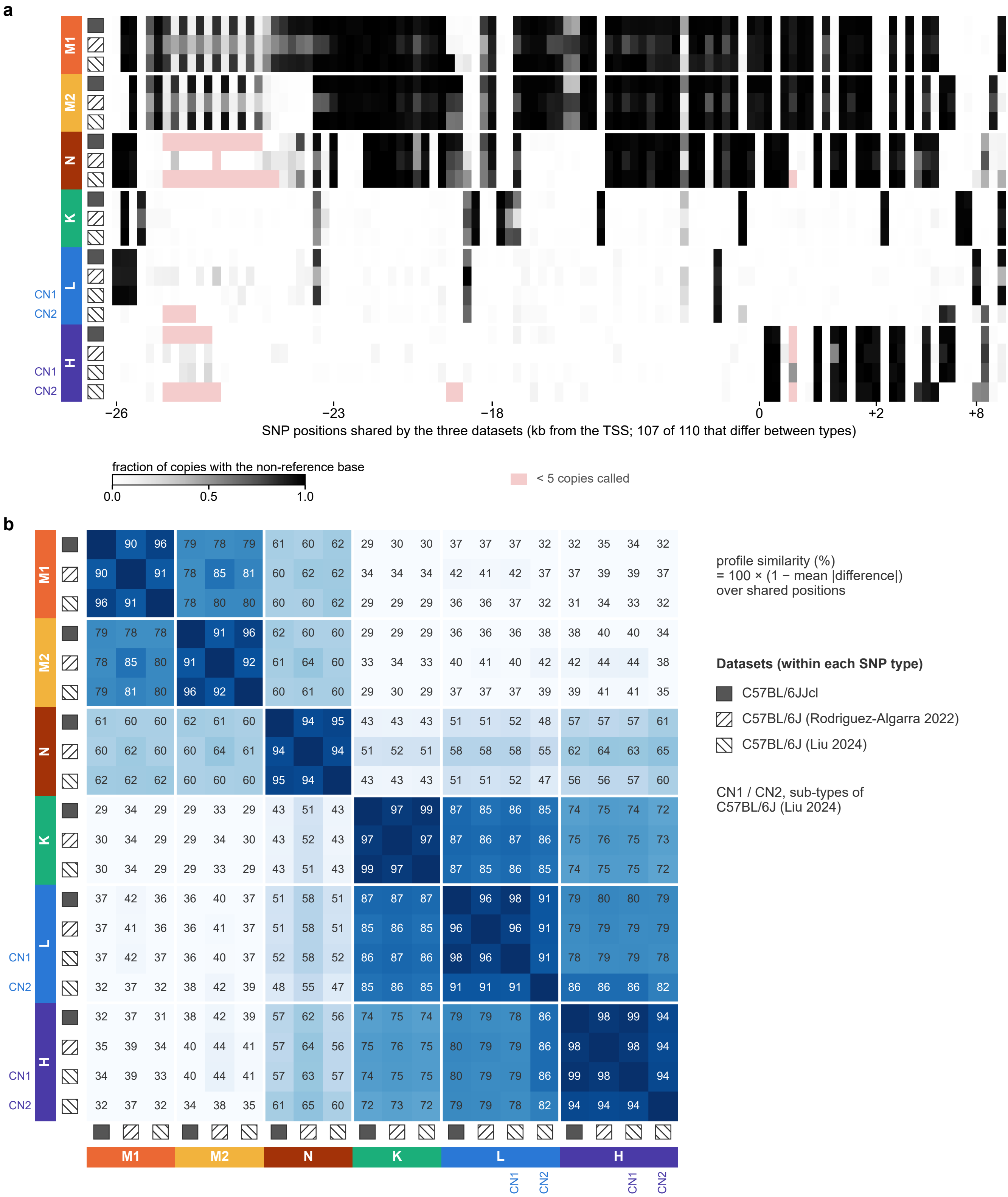


**Supplementary Fig. S30 | Correspondence of SNP types among the three C57BL/6 datasets.** Each dataset was typed de novo with its own SNP calls. Within each SNP type: filled swatch, C57BL/6JJcl; hatched /, C57BL/6J (Rodriguez-Algarra 2022); hatched \, C57BL/6J (Liu 2024), including its sub-types CN1 and CN2 (as in Fig. 1f). **a**, Fraction of copies of each type that carry the non-reference base at the SNP positions shared by the three datasets (pink, < 5 copies called). **b**, Profile similarity between every pair of types across datasets, calculated as $100 \times (1 - \text{mean absolute difference in type allele frequency})$ at the same shared SNP positions.

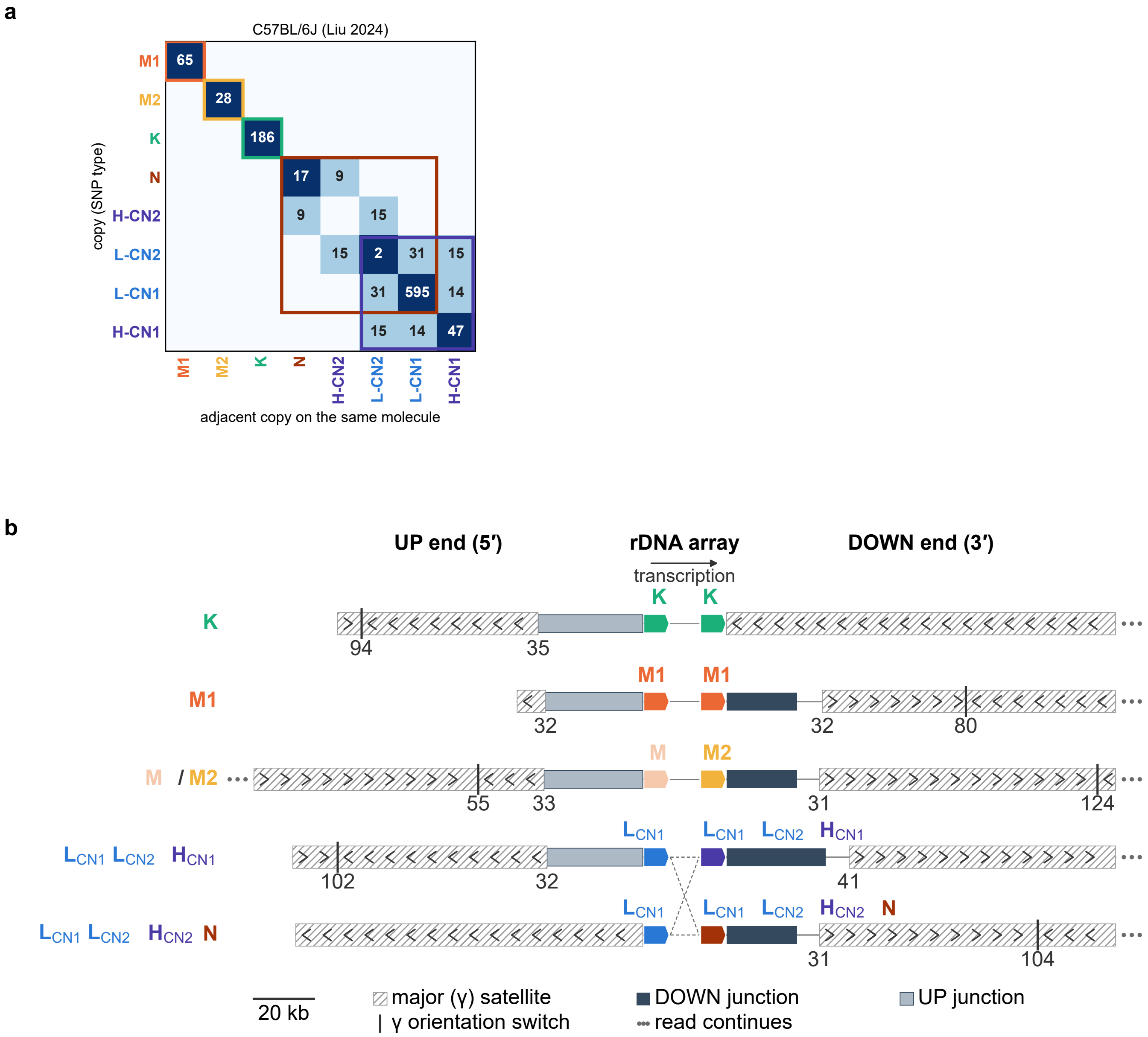



**Supplementary Fig. S31 | SNP-type co-occurrence and array ends in C57BL/6J (Liu 2024). a**, Adjacent copy pairs on single reads, counted and drawn as in Fig. 1d. C57BL/6J (Liu 2024) derives from a C57BL/6J line that separated early from the Jackson Laboratory colony: it carries the C57BL/6J alleles at *Crb1* and *Nlrp12*, but its *Nnt* gene is intact, whereas C57BL/6J from the Jackson Laboratory carries a deletion of *Nnt* exons (Toye et al.[51]; Freeman et al.[52]). The H–N pairs arise from three or four N copies that follow the H copies at the DOWN end of one of the two arrays carrying L and H copies (b; Supplementary Fig. S32). **b**, Ends of rDNA arrays on single reads of the T2T haploid ES-cell data, drawn as in Fig. 1e. Left, the SNP types of each array (CN1 / CN2, sub-types of C57BL/6J (Liu 2024)); above each end, the SNP types of the copies on the reads that reach it. Rows follow the co-occurrence of SNP types (a); thin lines join ends paired by co-occurrence (no read spans a whole array); dashed lines, the two possible pairings of the two L UP ends. Numbers, distance from the junction (kb).

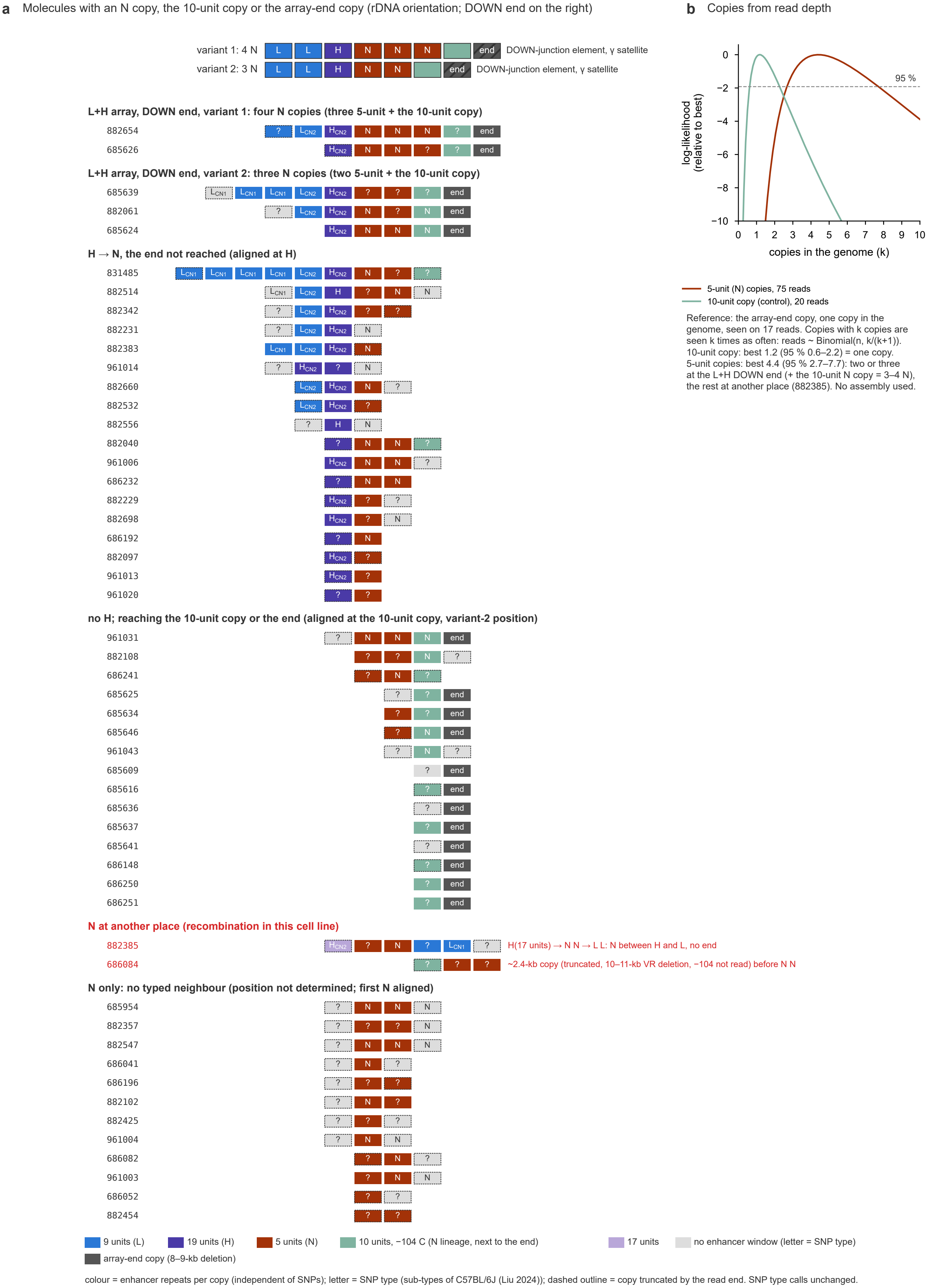



**Supplementary Fig. S32 | N copies at one array end in C57BL/6J (Liu 2024). a**, Every molecule carrying an N copy, the 10-unit copy or the array-end copy, shown in rDNA orientation (DOWN end on the right). Color, number of enhancer repeats per copy, independent of SNPs (5 units, N; 9, L; 19, H; 10 units with −104 C; 17 units); letter, SNP type (sub-types of C57BL/6J (Liu 2024); ?, not typed); dashed outline, copy truncated by the read end. After the H copies, three (three molecules) or four (two molecules) N copies precede the array-end copy at the DOWN end of the L+H array (Supplementary Fig. S31b); the last N copy carries a 10-unit enhancer repeat (−104 C) on 14 of the 17 molecules on which it was measured. **b**, Copy number estimated from read depth relative to the array-end copy (one copy per genome; 17 reads): reads ~ Binomial(n, k/(k + 1)); log-likelihood relative to the best k; dashed line, 95 % limit. 10-unit copy, 1.2 copies (95 % interval 0.6–2.2); 5-unit N copies, 4.4 (2.7–7.7). No assembly was used.

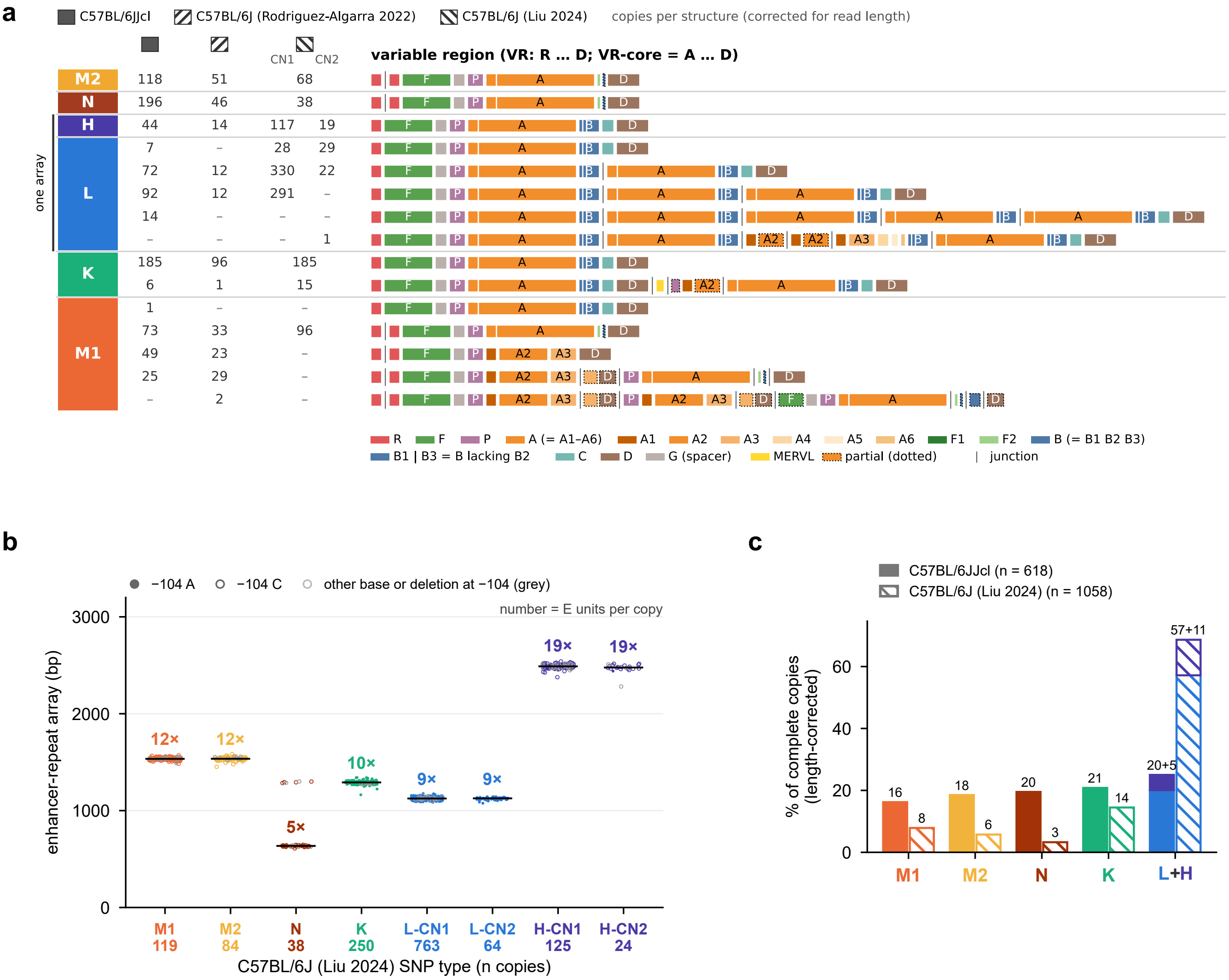


**Supplementary Fig. S33 | Variable-region structure, enhancer-repeat length and SNP-type shares in C57BL/6J (Liu 2024).** In **a** and **b**, L and H copies of C57BL/6J (Liu 2024) are split into the sub-types CN1 and CN2, and copies whose SNP type is not resolved (M, H without sub-type, not typed) are omitted. **a**, Structure of the IGS variable region per SNP type in the three C57BL/6 datasets, drawn as in Fig. 2a with C57BL/6J (Liu 2024) added (hatched \). Numbers, copies per structure corrected for read length (Supplementary Methods S14); –, not observed. Copies whose cataloged deletion overlaps the variable region are not shown (Fig. 2c). **b**, Enhancer-repeat array length per copy by SNP type, drawn as in Fig. 2b (filled, −104 A; open, −104 C; gray, other base or deletion at −104; line, median; number, E units per copy). The N copies of K length (1,285–1,301 bp, 10 units; four with −104 C, two with a deletion at −104) lie next to the array-end copy at the DOWN end of the L+H array (four immediately before the end copy, one on a read that stops just before it and one whose position cannot be determined; Supplementary Fig. S32). **c**, Share of complete copies of each SNP type, as in Fig. 1f, in C57BL/6JJcl (filled, n = 618) and C57BL/6J (Liu 2024) (hatched, n = 1,058; L = L-CN1 + L-CN2; H = H-CN1 + H-CN2 + H not resolved to a sub-type; M copies not resolved into M1 or M2 are omitted), corrected for read length (Supplementary Methods S14). L and H are stacked; numbers, % of copies.

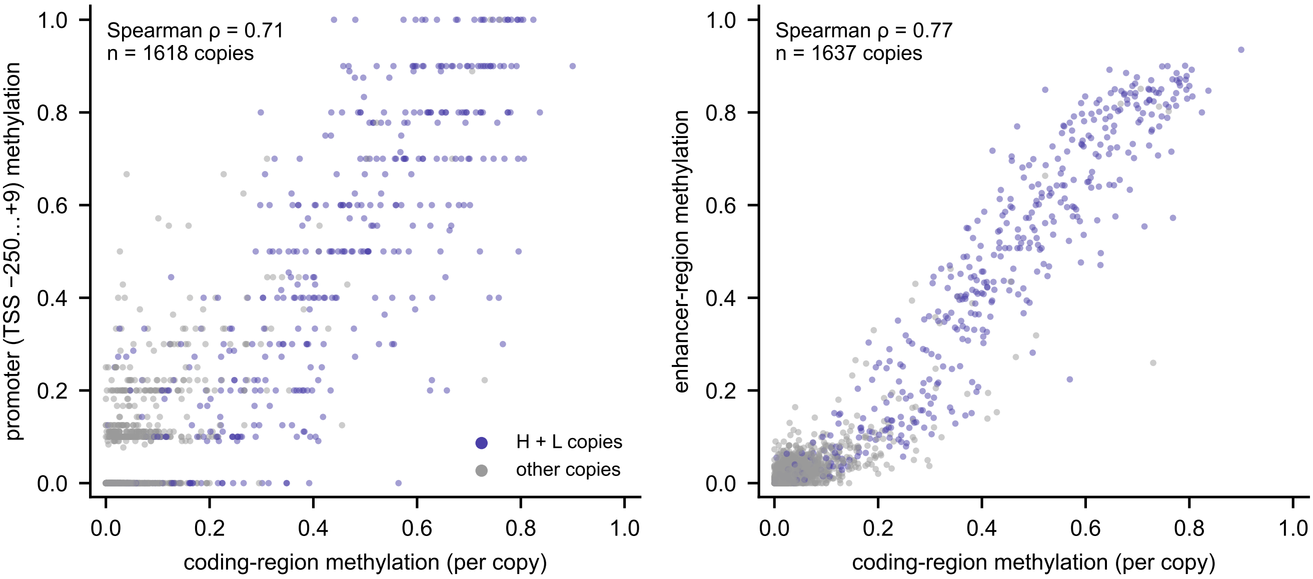


**Supplementary Fig. S34 | Promoter and enhancer methylation follow coding-region methylation.** For each native C57BL/6JJcl copy, promoter (TSS −250 to +9; left) and enhancer-region (right) methylation against coding-region methylation. Purple, H and L copies; gray, other copies; Spearman ρ and number of copies are given.

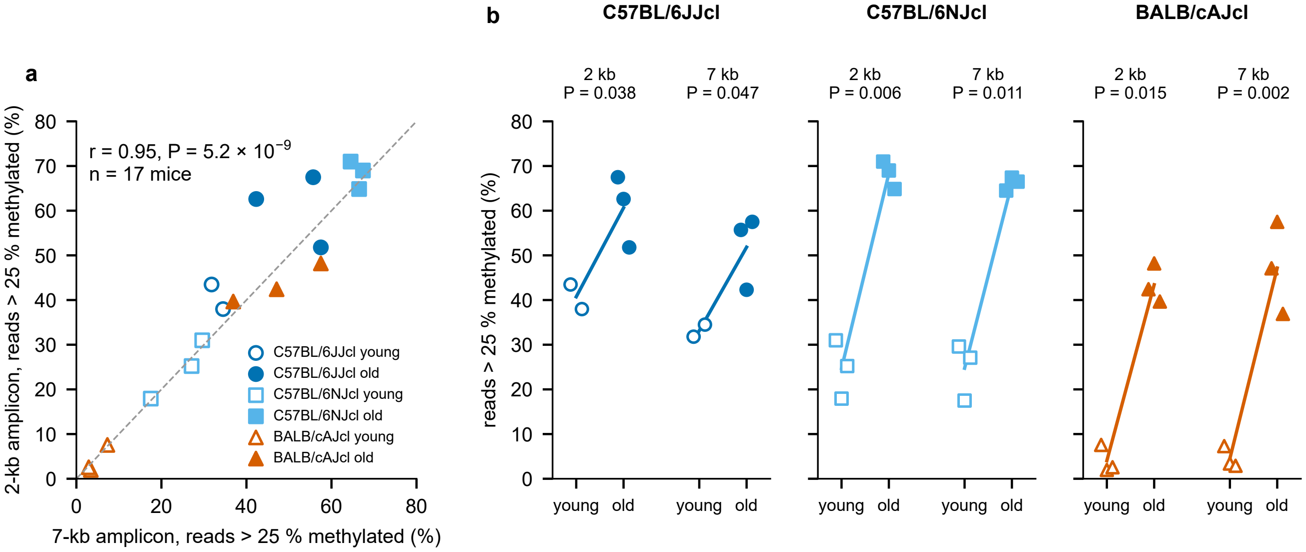


**Supplementary Fig. S35 | The 2-kb amplicon detects the same methylation differences as the 7-kb amplicon.** Small intestine of the mice sequenced with both EM-seq amplicons (CpGs analyzed: 2 kb, TSS +109 to +2,345 in the 5′ETS; 7 kb, TSS −260 to +6,531). **a**, Percentage of reads > 25 % methylated per mouse (the measure used in Fig. 5b), 2-kb against 7-kb amplicon: C57BL/6JJcl (2 young, 3 old), C57BL/6NJcl (3 young, 3 old) and BALB/cAJcl (3 young, 3 old); open, young; filled, old; dashed line, $y = x$; Pearson $r = 0.95$ ($P = 5 \times 10^{-9}$). **b**, The same values, young vs old, for each strain and amplicon; lines, means; P, Welch’s t-test on the logit-transformed per-mouse percentage.
