## Supplementary material for "Ribosomal DNA arrays define genetic and epigenetic states of their copies in mice": Xie_Supplementary_Methods_20261214.pdf

*Supplementary Methods give the full description of the methods summarized in the Methods of the main text. Reference numbers refer to the reference list of the main text.*

### S1. Animals and samples

*Mice.*

All mice were male and were purchased from CLEA Japan. C57BL/6JJcl (B6J) and BALB/cAJcl mice were used at ~8 weeks (young) or 23–24 months (old). Young mice came from the Fuji facility and old mice were aged at the Ishibe facility (old BALB/cAJcl were produced at Fuji). Two B6J mice (one young, one old) came from an earlier purchase (~2019) whose facility and dates were not recorded. Mice were anesthetized with isoflurane and killed by cervical dislocation within 0–3 days of delivery, without acclimatization. C57BL/6NJcl (B6N) mice, derived from CLEA Japan stock and bred and aged in our animal facility, were used at ~8 weeks (three young) or ~24 months (three old; 734–736 days); all were male. All animal experiments were approved by the Animal Experiment Ethics Committee of the Institute for Quantitative Biosciences, The University of Tokyo (approval number A2023IQB003).

*Tissues and DNA extraction.*

The small intestine was taken from 6 cm distal to the stomach to 10 cm proximal to the cecum, flushed several times with ice-cold PBS using a syringe and opened longitudinally, and the mucosa was scraped off with flat forceps. Bone marrow was flushed from femurs with both ends cut off, using PBS and a syringe with a 26-gauge needle; cells were pelleted (300 × g, 2 min) and washed once in PBS. Sperm was collected from two C57BL/6JJcl males at 97–101 days (~14 weeks): cauda epididymal sperm were released by swim-up (37 °C, 1 h), filtered (40 µm), washed and treated with 0.01% SDS and 0.005% Triton X-100 on ice to remove somatic cells, then lysed overnight at 55 °C in 0.5% SDS, 5 mM EDTA, ~56 mM DTT and 240 µg/ml proteinase K, following Yin et al.[57] with modifications (no guanidine thiocyanate), and extracted as below. Neuronal nuclei were isolated from the cerebral cortex (left hemisphere) by Percoll density-gradient centrifugation and sorted as NeuN-positive nuclei on a FACSAria III (BD Biosciences), with an unstained aliquot of the same nuclei as the negative control for the gate; all NeuN-positive nuclei of a sample were collected. Tissue was homogenized on ice in 54% Percoll buffer with protease inhibitor (cOmplete), lysed with 0.1% NP-40, and the nuclei were pelleted through a 31% / 35% Percoll cushion (20,000 × g, 4 °C, 10 min, swing rotor). Nuclei were stained on ice for 10 min with anti-NeuN (Millipore MAB377, 1:1,000) directly labeled with the Zenon Alexa Fluor 488 Mouse IgG1 Labeling Kit (Thermo Fisher; blocking reagent as recommended by the manufacturer), collected through 31% Percoll (1,000 × g, 5 min) and resuspended in 0.5% BSA/PBS. Tissue or cells were lysed in TLB (10 mM Tris-HCl pH 8.0, 25 mM EDTA, 0.5% SDS)[6] with RNase A at 37 °C (1 h to overnight), then digested with proteinase K at 55 °C (3–8 h), extracted with phenol, phenol–chloroform–isoamyl alcohol and chloroform using phase-lock grease, and precipitated with ammonium acetate and ethanol.

*Native long-read library.*

For native long-read sequencing (hereafter, the C57BL/6JJcl data), bone-marrow DNA from one young male B6J mouse was used (C57BL/6JJcl, CLEA Japan, Ishibe facility); bone-marrow cells ($1.0 \times 10^7$; red cells removed) were isolated from the femurs and cryopreserved in BAMBANKER (GC Lymphotec). After thawing, $6.0 \times 10^6$ cells were used for DNA extraction with the Monarch HMW DNA Extraction Kit for Tissue (New

England Biolabs, T3060), following the Oxford Nanopore Technologies (ONT) Ultra-Long DNA Sequencing Kit (SQK-ULK114) protocol. Tagmentation, adapter attachment and clean-up were performed according to the ULK114 protocol.

### S2. Sequencing and public data

*Sequencing.*

The C57BL/6JJcl library was sequenced on PromethION R10.4.1 flow cells. Reads were basecalled with dorado 1.3.2 (SUP v5.2.0 with the 5mCG_5hmCG v2 modified-base model). For Cas9-targeted native sequencing of C57BL/6NJcl, small-intestine DNA of one young mouse (B6NY1) was cut with Cas9 ribonucleoprotein (Alt-R crRNAs annealed to Alt-R tracrRNA, IDT; Alt-R S.p. Cas9 Nuclease V3, IDT, 1081059; two crRNAs cutting upstream of the enhancer region, protospacers CCTGAGCTCGGGAGACCCTC and ACGTCGCTGGCGAATCAGCG; −3,570 and −3,784) after dephosphorylation with Quick CIP (NEB), followed by proteinase K treatment; cut ends were dA-tailed with Taq polymerase and dATP, ligated to sequencing adapters (Ligation Sequencing Kit SQK-LSK114, Oxford Nanopore), sequenced on a MinION R10.4.1 flow cell and basecalled with dorado 1.3.0 (SUP v5.2.0, no modified-base model).

*Public data.*

To test whether the arrays found in the C57BL/6JJcl data are reproduced in independent C57BL/6 colonies, we used the two other C57BL/6 long-read datasets that span several rDNA units per read: C57BL/6J (Rodriguez-Algarra 2022), embryonic fibroblasts (MEF) from a C57BL/6J embryo (PRJNA733656; re-basecalled from the original R9.4.1 signal with 5mCG calling)[3], and C57BL/6J (Liu 2024), haploid ES cells derived from C57BL/6 (mhaESC, Liu et al.[19]; SRR28591917; no base qualities, used for structure and SNP typing only; a C57BL/6J line that separated from the Jackson Laboratory colony before the *Nnt* deletion arose (Supplementary Figure S31)). Enhancer-array lengths of other strains were measured in PacBio HiFi reads (for C57BL/6J, the three ONT datasets above are shown alongside, measured in the same way), whose per-read accuracy resolves single E units (PRJNA1250604, Ren et al.[58]: C57BL/6J (Ren 2026), DBA/2J, 129S1/SvImJ, A/J, C3H/HeJ; MSM/Ms, DRR321187, PacBio Sequel II HiFi). BALB/c co-occurrence and BALB/c array markers were taken from testis ONT reads (PRJNA1418905). For L-copy methylation during development, we used bisulfite data of C57BL/6 sperm (RRBS, Holland et al.[10]; GSE72610; 15 G1 males, 7 controls and 8 exposed to maternal protein restriction before weaning), MII oocytes (low-input WGBS, Wang et al.[32]) and blastocysts, epiblasts, embryos, limbs and adult liver, including *Dnmt3b*−/− embryos (RRBS, Auclair et al.[33]). For the parent of origin, we used nanopore data of E14.5 placenta from reciprocal crosses between C57BL/6 and CAST/EiJ and from the two parental strains (PRJEB27157)[34]. Run identifiers are listed in Supplementary Table S1.

Variable-region structures and array ends of further strains and species (Figure 3) were taken from public long-read data: BALB/cJ, CAST/EiJ and SPRET/EiJ (PacBio HiFi; PRJNA1250604, Ren et al.[58]), WSB/EiJ, MOLF/EiJ and JF1/Ms (PacBio HiFi), PWK/PhJ (PacBio CLR), *M. spicilegus* and *M. mattheyi* (PacBio CLR) and *M. pahari* (PacBio HiFi and ONT). In CLR reads, E units were estimated as array length / unit length.

### S3. Reference and read selection

All reads were analyzed against one 42,047-bp mouse rDNA unit (Consensus 2 of Kim et al.[59]) rotated so that position 1 lies in the intergenic spacer (IGS); in this frame the transcription start site (TSS) is at 27,767, the −104 position (BK000964.3 45,203) at 27,663 and the 47S transcribed region spans 27,767–40,705. All positions in this paper are given relative to the TSS (TSS = 0; upstream negative, downstream positive; reference position − 27,767), so that the unit spans −27,766 to +14,280 and the 47S transcribed region 0 to +12,938. We selected reads containing rDNA as those that met three conditions: they were at least 20 kb long, they aligned to the rDNA unit at least twice (that is, they contained parts of at least two rDNA copies), and at least one of four rDNA segments used as probes aligned to them. The same selection was applied to all three C57BL/6 datasets.

### S4. Copy segmentation and audit

Each read was cut into copies at the unit boundary by pairing the alignments of two anchor segments of the unit (+8,318 to +10,187 in 28S and +12,468 to +14,280 at the 28S 3′ end–3′ETS); boundaries were inferred from the read’s own unit period where an anchor was missing. The program flagged copies with a missing anchor, copies without any anchor, gaps of more than twice the period and copies longer than 1.5 periods. Every read, flagged or not, was then inspected as a dotplot (300-bp read fragments aligned to the unit, as in Hori et al.[6]), and the program’s boundaries were accepted or corrected by hand. In the audit each copy was labeled complete, truncated at a read end, partial or boundary copy (rDNA followed by non-rDNA sequence), and its A-element number (complete and partial A counted alike) and any deletion were recorded. Reads of poor quality, recognized in the audit by scattered fragment alignments in the dotplot (median alignment identity to the unit 0.73, versus 0.84 for other rDNA reads ≥20 kb), were excluded from SNP calling and typing but kept for structure calls. The audited C57BL/6JJcl set comprised 1,251 reads and 2,947 copies.

### S5. Structure subtypes and deletions

Structure subtypes describe the VR-core (−13,552 to −3,180) by the order of its elements, named after Kim et al.[59] (A, B, B-ins, C, D). Besides the A-element number, element probes were aligned to each complete copy; the distance from the last A element to D separated short-gap (~280 bp) from long-gap (~1,590 bp) copies, and a negative distance identified copies in which D overlaps the end of A. Subtype reference sequences were built from intact copies with medaka, and each copy’s VR (element span ± 500 bp) was confirmed to lie closest to its own subtype reference. Deletions were scored only on complete copies, because a copy truncated by the read end cannot be told from an internal deletion by length; they were found in the audit and by a scan for large reference gaps, confirmed by dotplot and grouped by their reference start and end.

### S6. Enhancer arrays

The enhancer-repeat array was measured on each copy as the sequence between two 250-bp anchors that flank the E-repeat array of the reference directly (−3,444 to −3,194 and −213 to +37; the reference array is 2,981 bp, 22 units including a partial last unit), so that insertions or deletions in the neighboring spacer do not affect it. Copies with more than 25% of bases below Q10 in the enhancer window were excluded (C57BL/6JJcl and C57BL/6J (Rodriguez-Algarra 2022); the C57BL/6J (Liu 2024) reads carry no base qualities, and HiFi reads were not gated). E units were counted by iterative alignment of the 160-bp E consensus[59] in HiFi and re-basecalled ONT reads. The −104 base was read by local alignment of its reference context. The enhancer array lies inside the region excluded from SNP typing, so enhancer length and SNP type are non-overlapping read-outs. Enhancer types were defined per strain by E-unit number only and numbered short to long; where the −104 base was needed it is written as type·base (e.g. III·A). A fixed

3,000-bp 5′ETS–18S span measured on the same copies served as a length control: offsets of class lengths between datasets (≤3%) scaled with each dataset’s deficit on this span and never reached one E unit (135 bp). Enhancer sequences were compared between SNP types on the C57BL/6NJcl reads that span the repeat region. Each read's region was reduced to its 15-mers and each type to the fraction of its reads holding each 15-mer; types were compared by the number of 15-mers differing by ≥ 0.5 in frequency, with two halves of one type as the null. Where two types carry the same number of repeats, their regions were also compared base by base against a draft taken from the reads.

### S7. Array ends

A boundary copy is an rDNA copy whose read continues into ≥5 kb of non-rDNA sequence. Its direction (UP, flank upstream of the IGS start; DOWN, downstream) came from its position on the read, and its junction was located on the unit in 1-kb windows. Junctions where the flank fell to single-digit Phred quality while the rDNA side of the same read did not were not counted as ends. Ends were grouped by direction, junction position and flank class (DOWN-junction element, UP-junction sequence, major (γ) satellite or not identified), and each group was checked by dotplot. An end type required ≥2 reads; a single read was accepted only with ≥5 kb of continuous rDNA and a junction-sequence flank, or ≥10 kb of rDNA and ≥5 kb of satellite, because a chimeric read cannot otherwise be excluded. Flanks that mapped uniquely to the middle of a chromosome arm in the assemblies of Francis et al.[21] were treated as chimeras. Ends whose junctions lay within 550 bp and shared a flank class were grouped into families. Flanks were annotated for the DOWN-junction element and for γ-satellite orientation, called on the rDNA sense strand in 2-kb windows from the junction outward with strand-specific major-satellite motifs (≤2 mismatches)[23]: a window with ≥4 motifs and a ≥3-fold excess of one strand was called T-rich or A-rich, and a switch was counted only between runs of ≥3 windows. Ultra-long nanopore reads of C57BL/6J × CAST/EiJ F1 cells (ENA PRJEB47108, four runs)[21] were used to look for reads that leave an array end through the adjacent satellite: rDNA-containing reads ≥50 kb were aligned to the C57BL/6J and CAST/EiJ assemblies of the same study, and for each array end the longest collinear extension beyond the array was recorded. Satellite orientation was called along the same reads in the same way, without reference to the assemblies.

### S8. SNP typing

Each dataset was typed separately with its own SNPs, and no positions, blocks or type definitions were transferred between datasets.

*Allele matrix.*

Each copy was aligned to the unit and scored as reference, alternative or missing at every single-base substitution with an alternative-allele frequency of 10–90% among all copies. Positions were chosen by allele frequency rather than by a genotype caller, because a diploid model cannot represent allele frequencies in a pool of ~250 copies.

*Blocks and types.*

Types were defined on a panel of clean copies (complete, type assigned, intact, with no non-rDNA insertion and not sparse; a sparse read is one the manual dotplot audit flagged as carrying too little fragment coverage to call SNPs or haplotypes), using positions outside −13,552 to −234 (VR-core + enhancer repeats). Positions were clustered by the correlation of their alleles across copies (average linkage, cut at $|r| = 0.70$), and clusters resting on ≥5 independent loci were kept as blocks. Each copy was scored per block as 1 (≥60% alternative alleles), 0 (≤40%) or intermediate. Block patterns seen on ≥10 fully scored panel copies became the types, and every copy was assigned to the single type consistent with its scored blocks (otherwise left unassigned). Two rules prevented spurious calls: a pattern with a consistently intermediate block became a type only if it fitted no existing type, and a copy scored 0 at every scored block was typed only if all blocks were scored. H carries no private block, because it is a recombinant: an M/N-like region from the promoter to ITS1 on a K/L-like backbone. H was therefore defined by a separate test in each dataset, applied to every copy called K, L or H. The M/N-like region was located from that dataset’s own data, as the main run of informative positions (M/N and K/L allele frequencies differing by ≥0.6) at which the copies called H carry the M/N allele; it was −104 to +5,920 in all three datasets. A copy was H if this region was M/N-like (≥60% M/N alleles) and the rest of the unit K/L-like, both observed at enough positions; it was left unassigned when the region was intermediate (35–60%) and was K or L when the region was clearly K/L-like (<35%). In the C57BL/6JJcl and C57BL/6J (Liu 2024) data no K or L call was changed by this test; in the C57BL/6J (Rodriguez-Algarra 2022) data two L calls became H and two were left unassigned (each had lost one of the few positions separating L from H in that dataset’s blocks). Running the same procedure inside each type split M into M1 and M2 in all three C57BL/6 datasets; unresolved copies were kept as M. In BALB/c, boundary copies and copies with IGS-only deletions were not typed. In 129S1/SvImJ, two arrays had too few complete copies to form types by this procedure, so types were defined by clustering the complete copies ($k = 4$), and each copy was assigned to the nearest cluster profile.

Profiles for the BALB/cAJcl amplicon reads (Supplementary Methods S12) were built from the BALB/c testis ONT reads: each native copy was assigned to an enhancer class (E-unit number · −104 base, as for Figure 2b), and the segment covered by the amplicon was genotyped (1,000 copies). Markers readable on the Crick library whose allele frequency was ≤0.15 or ≥0.85 in every group (27 markers) separated four groups: 10·A + 9·A, 5·C + 10·C, 13·C + 11·C and 18–19·C. 5·C and 10·C, and 13·C and 11·C, cannot be separated by SNPs in this region.

*Manual assistance.*

The automatic typing was identical in all datasets. A copy it left unassigned could be assigned by manual review only when every independent feature that could be read agreed with one type: enhancer E-unit number, −104 base, VR structure (dotplot), the H test and pairwise SNP comparison with every other type. Manual review only added calls and never changed or removed an automatic call; it was used for one copy (C57BL/6J (Rodriguez-Algarra 2022) data, an L copy next to an H copy) and for none in the C57BL/6JJcl or C57BL/6J (Liu 2024) data.

*Labels and co-occurrence.*

Types were named in C57BL/6JJcl; a type in another dataset received the C57BL/6JJcl name whose mean allele profile it matched best (similarity ≥0.85), and the match never fed back into any call. Co-occurrence was scored as adjacent copy pairs on one read with both copies typed.

### S9. Per-copy methylation (native reads)

For each copy, methylation was the fraction of CpG calls from 500 bp upstream of the TSS to the end of 28S (promoter + coding region; −500 to +12,938) with a 5mC probability ≥0.8, the threshold used by Hori et al.[6]; 5hmC calls were not used. A copy with >25% methylated CpGs is called methylated (the same threshold as for active copies, used throughout). Figure 5a, c and Supplementary Figures S23 and S26 also show four bins (≤10, 10–25, 25–75 and >75%) for display. Molecule-level analyses used intact, non-sparse copies with ≥759 CpG calls in this window (5th percentile of complete typed copies). Cas9 copies were classified by enhancer-window length and the −104 base (no SNP typing) and scored in the same way. Methylation was compared only within a sample, because tissue, platform and basecalling model differ between datasets. Mean methylation over the coding region agreed closely with that over the promoter and enhancer region (Supplementary Figure S34), so the coding-region mean was used as the per-copy value. Promoter-less copies (16–17-kb and 18–19-kb deletion copies, all in the M2 array) were compared with the intact M2 copies of the same molecule over the part of the coding region that the deletion copy retains; each molecule gave one pair (mean of its promoter-less copies if more than one), tested with the Wilcoxon signed-rank test (Supplementary Figure S15).

### S10. L copies in public bisulfite data

Reads were trimmed with Trim Galore (RRBS mode for RRBS data) and aligned with Bismark (directional) to the rDNA unit (Auclair et al. data, all reads, with consensus sequences of transposable elements and selected gene regions as competing references). L copies were identified in short reads by the two L-specific alleles +6,872 A and +7,570 A, which are not affected by bisulfite conversion; reads covering either position were classed as L (L allele) or other (other allele).

### S11. Parental origin in hybrid data

Nanopore data of E14.5 placenta (embryonic portion; PRJEB27157)[34] were reanalyzed: CastB6F1 (CAST/EiJ dam; ERR2676429, PromethION, R9.4.1) was re-basecalled from the original signal with dorado (SUP v3.3, 5mCG_5hmCG); B6CastF1 (C57BL/6 dam; ERR2676426–ERR2676428, MinION, R9.5) and the parental C57BL/6 (ERR2676430) and CAST/EiJ (ERR2676431) placentas, for which no dorado model exists, were basecalled with Guppy 6.4.6 (dna_r9.5_450bps), and their methylation was called with nanopolish 0.14 (|log-likelihood ratio| ≥ 2), as in the original study. rDNA reads were selected as for the other public datasets and aligned to the rDNA unit. The parent of each molecule was assigned from the allele frequencies of C57BL/6J and CAST/EiJ HiFi rDNA reads at 992 positions that differ by ≥ 0.3 in frequency (depth ≥ 30 in both; the variable region excluded): the log-likelihood ratio summed over the molecule, with the read error rate estimated at positions where both strains agree, was required to be ≥ 10 (natural log) in either direction. On the parental placentas, this assignment was correct for 95% (C57BL/6) and 88% (CAST/EiJ) of the molecules it called. Molecule methylation was the fraction of methylated CpG calls over TSS −500 to the 3′ end of 28S (P(5mC) ≥ 0.8 for dorado; nanopolish calls as above), computed on molecules with ≥20 calls.

### S12. EM-seq amplicons

Genomic DNA (25–200 ng) was mixed with CpG-methylated pUC19 and unmethylated lambda control DNA, digested with SspI-HF (NEB) according to the manufacturer’s protocol, and converted with the NEBNext Enzymatic Methyl-seq kit according to the manufacturer’s instructions (age contrasts were made within one tissue and run, and absolute levels were not compared between tissues). Converted DNA was amplified in a single PCR with KOD -Multi & Epi- (Toyobo) under the manufacturer’s standard conditions (32 cycles for the 7-kb and 2-kb amplicons and the controls, 28 cycles for the enhancer-array amplicon), using strand-specific primers that carry an ONT barcode (sequences of the PCR Barcoding Expansion 1–96, EXP-PBC096) at their 5′ end (Supplementary Table S2): a 2-kb Watson amplicon (+61 to +2,392; TSS–5′ETS), a 7-kb Crick amplicon (−289 to +6,562; promoter–18S) and a Crick enhancer-array amplicon (−3,825 to +35; spacer–enhancer–promoter–TSS). For the 7-kb amplicon, methylation was scored over −260 to +6,531 and SNP types were read from markers between −218 and +6,359 (Supplementary Table S3). pUC19 and lambda were amplified separately from the same converted DNA. Products were pooled, prepared with the Ligation Sequencing Kit (SQK-LSK114) and sequenced on MinION R10.4.1 flow cells. Reads were basecalled without modified-base calling, demultiplexed and aligned with Bismark to the rDNA unit, pUC19 and lambda. Reads from the expected strand and length window with ≥90% conversion of non-CpG cytosines were kept. Conversion (lambda) and protection (pUC19) were checked for every sample. The 2-kb and 7-kb amplicons detected the same methylation differences (Supplementary Figure S35). In the enhancer-array amplicon, each read was assigned to an enhancer class by its enhancer-window length (measured as for native reads) and its −104 base, which is read from the unconverted base on the Crick library; methylation was scored separately over the promoter (−250 to +9; 10 CpGs, identical in every class) and the enhancer region upstream. Because the enhancer region differs in length and CpG number between classes, classes were compared on promoter methylation; the enhancer region was used only within a class. The assignment was validated on synthetic converted reads and against native reads of the same mouse (Supplementary Figure S25). Because amplification favors shorter products, only methylation within a class was compared, not class proportions.

*SNP types of EM-seq amplicon reads.*

Amplicon reads were assigned to SNP types by agreement with the allele profiles of the SNP types at the markers inside the amplicon that are readable on its library strand (Supplementary Table S3); a read was assigned when at least 8 markers were called and its agreement was ≥0.85 and ≥0.10 above that of the next type, and was otherwise left unassigned. Markers at which the base read depends on methylation (a C on the read strand, which EM-seq converts unless it is methylated) were excluded. Reads of the amplicon spanning the enhancer array were assigned to SNP types through their enhancer class (E-unit number and −104 base), using the correspondence between enhancer classes and SNP types in native reads (Figure 2b; Supplementary Methods S8).

### S13. Transcription by SNP type in C57BL/6NJcl

*SNP types in B6N.*

B6N copies were typed from B6N data, using the enhancer as the anchor. In the native Cas9 reads of B6N (above), the cut lies just upstream of the enhancer region, so a read starting at the cut contains the whole enhancer array, the −104 base and the downstream 5′ETS–18S of the same copy. The enhancer window was measured from an anchor immediately upstream of the enhancer (−3,517 to −3,217) to the TSS anchor; on C57BL/6J (Ren 2026) reads this window differed from the standard window (upstream anchor −4,467 to −4,067) by a constant 850 bp (99.9% of reads within ±20 bp), which was added. Enhancer length and the −104 base defined five classes in B6N: ~2,220 bp·A, ~2,380 bp·A, ~2,380 bp·C, ~2,620 bp·C and ~3,590 bp·C, corresponding to L, K, N, M and H. Unlike C57BL/6JJcl, whose N copies carry a ~1,730-bp enhancer, 13 of 15 B6N N copies carried the ~2,380-bp enhancer, so in B6N the −104 base is needed to separate N from K. With these classes as labels, independent of the C57BL/6JJcl profiles, every typing and RNA marker was tested on the same molecules (291 copies): a marker was specific if its allele was carried by ≥80% of copies of its class and ≤5% of every other class. M1 and M2 share an enhancer class; within it the two M1 markers co-occurred and excluded the four M2 markers (at most one copy carried both), so the M1/M2 split was also supported within B6N. The SNP types assigned by the C57BL/6JJcl profiles agreed with the enhancer classes for ~97% of copies.

*Copy and transcript shares.*

For each marker, the share of the type allele among reads carrying either allele at that position (base quality ≥20) was computed in the RNA-seq data and, by the same rule, in the non-converted amplicon of the same mouse; transcription relative to copy number is the RNA share divided by the DNA share, and for a type the reads of all its markers were pooled (type-allele reads ÷ depth summed over markers). Because the share is computed within one position, it does not depend on how many markers a type has. The markers (set v2, found in the B6N native reads as alleles carried by ≥80% of the copies of one type and ≤5% of the others, and present in the amplicon DNA of all six mice at the share expected for their type) were M1, +5,942; M2, +6,599 and +6,813; K, +2,641, +6,786, +6,817 and +12,822; L, +6,018, +6,872 and +7,570; N, +172, +353, +388, +470, +553, +575, +583, +1,156, +1,481, +1,501, +1,571 and +1,801; H, +1,165, +1,406, +1,443, +3,378, +3,663, +6,644, +7,596 and +7,720, together with fragments covering both +6,359 (alternative allele in M2 and H) and +6,262 (M2 only), counted as H when +6,359-alternative and +6,262-reference. Against the enhancer-class labels, five of these (H +7,596 and +7,720, K +12,822, M2 +6,599 and the +6,359/+6,262 fragment) were also carried by a few copies of other classes (≤11%); excluding them did not change the result. The K marker +12,822, the only marker in mature 28S rRNA, was also checked on native B6N Cas9 copies that span both −104 and +12,822 (53 copies): its K allele occurred only on −104 A copies of the K enhancer class (15 of 15), and all −104 C copies carried the other allele (26 of 26). An alignment-free check, counting 27-mers centered on each type allele in the raw reads, reproduced the alignment-based shares (e.g. K 0.70 versus 0.71 in young mice). Transcription per active copy is the transcript share divided by the active-copy share (copy share × fraction of the type’s 7-kb EM-seq reads with ≤25% methylated CpGs, same mouse). It was modeled from the read counts with a hierarchical Bayesian model: for each SNP type and mouse, active 7-kb reads, type-allele reads in the non-converted amplicon and type-allele reads in RNA-seq were beta-binomial observations of the active fraction $f$, copy share $d$ and transcript share $s$, with $\log s = \log d + \log f + \alpha(\text{mouse}) + \beta \cdot (\text{enhancer repeats}) + u(\text{type}) + \varepsilon$, $u \sim N(0, \sigma u)$ and $\varepsilon \sim N(0, \sigma\varepsilon)$ with half-normal priors and $\beta \sim N(0, 1)$[62]. In words, without an enhancer effect a type’s transcript share would equal its copy share times its unmethylated fraction; $\beta$ adds a constant fold change per enhancer repeat on top of this expectation. For the pooled amplicon and RNA-seq reads, the depth of the deepest marker was used as the number of trials, because reads at neighboring markers overlap; Figure 6d–f use the same pooled marker reads. Mice without active copies or transcripts of a type enter as counts. The model was fitted with PyMC 5.25 (NUTS, 4 chains × 2,000 draws, target acceptance 0.99; R-hat 1.00)[63] and reproduced the observed RNA counts of all 36 type × mouse combinations within their 95% posterior-predictive ranges. A Spearman correlation of the type values with repeat number (exact permutation test) is given as a model-free check. Repeat numbers were taken from the median enhancer-window length of B6N Cas9 copies of each SNP type (n = 144; H 3,587, M1 and M2 2,618, K 2,380, N 2,377 and L 2,220 bp), converted with the window lengths of the C57BL/6JJcl classes of known repeat number.

To partition the variation between SNP types, the model was refitted with $\log f$ multiplied by a free coefficient $\gamma \sim N(1, 1)$ ($\gamma = 1$ recovers the model above). For each posterior draw, the fitted contributions of methylation ($\gamma \log f$), of enhancer length ($\beta \cdot E$) and of both, and the remainder ($u + \varepsilon$), were centered within each mouse over the 36 type × mouse values, and the Bayesian $R^2$ was computed as $\text{var}(\text{fitted}) / (\text{var}(\text{fitted}) + \text{var}(\text{remainder}))$[64].

### S14. Read-length correction

A copy, or a variable-region segment, can be classified only when a read covers it completely, and a read of length $R$ covers a feature of length $L$ completely at $R - L + 1$ start positions. Short features, such as copies carrying a deletion, are therefore over-represented among completely covered features, and long ones, such as L copies with expanded variable regions, are under-represented. When proportions were compared between classes of different length (deletion rates, Figure 2c; proportions of SNP types, Figure 1f and Supplementary Figure S33c; variable-region structures, Figure 2a), each completely covered copy or segment was weighted by $1 / \Sigma \max(0, R - L)$, summed over all rDNA reads of the dataset, assuming that read start positions are uniform along the array. Counts in Figure 2a are the weighted counts rescaled to the number of segments per dataset.
